# A Generative Model for Synthesizing Single-Cell Proteomic Datasets for Dynamic Modeling of Cell Signaling Pathways

**DOI:** 10.64898/2026.12.02.770530

**Authors:** Carolina Albuquerque Massena Ribeiro, Cristiano Gabriel de Souza Campos, Marcelo da Silva Reis

## Abstract

**Motivation:** Biological processes are dynamic and time-resolved cellular profiling is essential for understanding changes in cell states, signaling pathways and regulatory mechanisms during differentiation, stimulus response, and disease progression. While time-series gene expression data provide rich insights into these dynamics, the scarcity of comprehensive protein-level perturbation data limits systems-level modeling. In particular, single-cell proteomic measurements are often destructive and constrained in depth and coverage, hindering temporal reconstruction and the availability of longitudinal ground-truth datasets for robust algorithm evaluation.

**Results:** We introduce a reusable pipeline for generating synthetic single-cell proteomic (scProteomic) datasets from ODE-based biochemical models. The pipeline provides modular components for simulating signaling dynamics through numerical integration, enabling controlled variability across cell lines and treatments through randomized initial conditions and parameters. Using four ODE-based signaling models (EGFR, IL-6, Insulin, and MAPK), we generated benchmark datasets whose global statistical properties, including mean, standard deviation, coefficient of variation, skewness, and kurtosis, closely matched those of the DREAM experimental dataset, with low Kolmogorov–Smirnov statistics (generally ≤ 0.2) and moderate Wasserstein distances (0.2–0.6). Evaluation was performed using Ridge regression and Random Forest models under static, temporal, and generalization settings, including unseen cell lines and treatment conditions. The synthetic datasets produced prediction tasks of comparable or greater difficulty than the DREAM dataset, with RMSE values ranging from 0.79 to 0.99 across models. Comparison against known ground-truth trajectories demonstrates the utility of the framework for simulating realistic scProteomic time series and systematically benchmarking modeling strategies.

**Availability and Implementation:** The pipeline is freely available at https://github.com/cristiano-campos/scProteomics-GenerativeModel_app/releases/tag/v1.0.0.

**Key Messages:**

- We introduce a modular, reusable pipeline for generating synthetic single-cell proteomic datasets from ODE-based biochemical models, enabling controlled simulation of signaling dynamics with known ground-truth trajectories across multiple cell lines and treatment conditions.
- Synthetic datasets generated from four signaling models (EGFR, IL-6, Insulin, and MAPK) closely reproduce the global statistical properties of the DREAM experimental dataset, with Kolmogorov–Smirnov statistics ≤ 0.2 and Wasserstein distances between 0.2 and 0.6, while allowing tuneable levels of biological and technical variability.
- Benchmarking with Ridge and Random Forest regression models demonstrates that the synthetic datasets yield prediction tasks of comparable difficulty to real experimental data, supporting their use as flexible and reproducible testbeds for evaluating single-cell proteomics modeling strategies.

## I. Introduction

**B**IOLOGICAL processes are inherently dynamic. Fundamental phenomena such as cellular growth, differentiation, reproduction, responses to external stimuli, cell-to-cell communication, and disease progression unfold over time and are governed by tightly-regulated, temporal mechanisms. Consequently, understanding the temporal fluctuations of protein abundances provides critical insight into dynamic changes in cellular states and phenotypes, enabling the inference of cell identity, functional transitions, context-dependent expression patterns, pathway activation states, and key regulatory mechanisms [1]–[3].

At the molecular level, these temporal behaviors are orchestrated by cell signaling networks, which govern how cells sense, process, and respond to internal and external cues through cascades of chemical reactions among interacting molecular species, most notably proteins. These signaling pathways propagate information through reaction chains in which the state of one species modulates downstream components, ultimately shaping cellular decisions such as proliferation, differentiation, or stress responses. Importantly, cell signaling is intrinsically highly non-linear, owing to feedback loops, saturation effects, cooperative interactions, and context-dependent regulation, giving rise to complex dynamical behaviors that cannot be captured by static descriptions alone [4]. For this reason, dynamic modeling has become an important tool for studying signaling pathway kinetics, with approaches ranging from mechanistic ordinary differential equation (ODE) systems, which explicitly encode biochemical reactions, to data-driven machine learning models, which learn effective input–output relationships from high-dimensional observations [5]. In both cases, these models can be calibrated and validated using time-resolved experimental data. Thus, time-resolved proteomic measurements constitute an essential component for accurately characterizing biological systems and their underlying regulatory logic [6], [7].

Although research in this area has been largely dominated by sequencing-based approaches targeting DNA and RNA, single-cell proteomics (scProteomic) offers a complementary and mechanistically grounded perspective by directly capturing the molecular entities responsible for cellular function [1]. In particular, perturbation proteomics has emerged as a promising strategy to reflect drug responses, tailor therapeutic interventions, elucidate mechanisms of action and uncover the functions of understudied proteins. Such studies provide critical insights into disease biology and drug discovery, although rigorous biological and clinical validation remains essential [2].

The mechanistic core of our framework also connects to a broader effort in dynamical modeling of biological systems. Whole-cell modeling has shown that quantitative, kinetics-based simulations can reproduce and even predict emergent cellular behaviors, as demonstrated by large-scale, spatially resolved simulations of a living minimal cell [8], [9]. In parallel, data-driven generative models are increasingly used to synthesize high-content molecular readouts, including proteome-wide imaging of human cells [10]. Our contribution sits between these paradigms: rather than learning a generative distribution purely from data, we repurpose validated mechanistic ODE models of signaling pathways to *generate* single-cell proteomic measurements with an exactly known ground truth, combining the interpretability of mechanistic simulation with the flexibility of a configurable data generator.

Time-series gene expression datasets represent one of the most informative resources for investigating biological dynamics, particularly when combined with systematic perturbations that probe the underlying state space of cellular signaling systems. While temporal measurements capture how molecular states evolve, the diversity and richness of applied perturbations critically determine which regions of the system’s dynamic landscape can be explored. Recent advances in single-cell profiling technologies have further expanded this potential by enabling high-resolution characterization of temporal responses across diverse biological systems and processes [2]. In this regard, the DREAM single-cell signaling dataset originates from the Single Cell Signaling in Breast Cancer (SCSBrC) DREAM Challenge and constitutes one of the largest perturbational single-cell phosphoproteomic resources currently available. It comprises mass cytometry measurements of 36 markers—31 phosphoproteins and 5 cellular markers—across 67 human breast cancer cell lines subjected to epidermal growth factor (EGF) stimulation in combination with five kinase inhibitors (EGFR, MEK, PI3K, PKC, and mTOR). Cells were profiled at multiple time points (e.g., 0, 7, 9, 13, 17, 40, 60) over the first hour following stimulation, resulting in more than 4,000 experimental conditions and over 80 million individual single-cell measurements [11].

Despite its scale and impact, the DREAM dataset remains constrained by a limited set of perturbations, which restricts the effective exploration of the system’s dynamic state space. A broader and more diverse perturbation regime would enable sampling of alternative signaling trajectories, uncover latent regulatory regimes, and improve the identifiability and generalization of predictive models. Consequently, while the DREAM dataset provides a valuable benchmark for evaluating single-cell signaling models—such as missing marker imputation, prediction under unseen conditions, and reconstruction of temporal dynamics, it also highlights the need for complementary strategies, including synthetic data generation, to systematically expand the accessible state space of complex biological systems.

Additionally, many commonly used single-cell measurements are destructive, precluding direct temporal tracking of individual cells, introducing fundamental difficulties in linking cellular states across successive time points. As a consequence, the identification of continuous developmental or signaling trajectories and the reconstruction of coherent temporal relationships within dynamic biological systems become non-trivial. We refer to this fundamental limitation as the lack of direct temporal tracking problem [1], [6], [7], [12].

The distinctive contributions of this work are threefold. First, whereas existing mechanistic single-cell simulators generate transcriptomic data from regulatory-network models [13]–[15], to our knowledge this is the first pipeline that repurposes curated, literature-derived kinetic ODE models of cell-signaling pathways as controllable generators of single-cell *proteomic* time series, yielding datasets in which every marker trajectory has a known causal origin and is validated against a real single-cell phosphoproteomic benchmark (the DREAM dataset). Second, the framework exposes the biological and technical variability of the data as explicit, tunable parameters, namely per-cell-line initial conditions and kinetic parameters, temporal jitter, and a proportional Gaussian noise model, enabling users to dial the benchmarking difficulty and to match the target statistics of real datasets. Third, we provide a reusable quantitative validation protocol, based on global distributional statistics, Kolmogorov–Smirnov and Wasserstein comparisons against the DREAM dataset, and downstream predictive benchmarking under static, temporal, and out-of-distribution (unseen cell line and treatment) regimes, that can be applied to assess future single-cell proteomic simulators.

## II. Materials and Methods

Fig. 1 summarizes the complete generative model pipeline. Each module is designed to decouple mechanistic modeling choices from downstream data-generation and evaluation tasks, ensuring flexibility and reproducibility, and is described in detail in the subsequent sections.

**Fig. 1.**
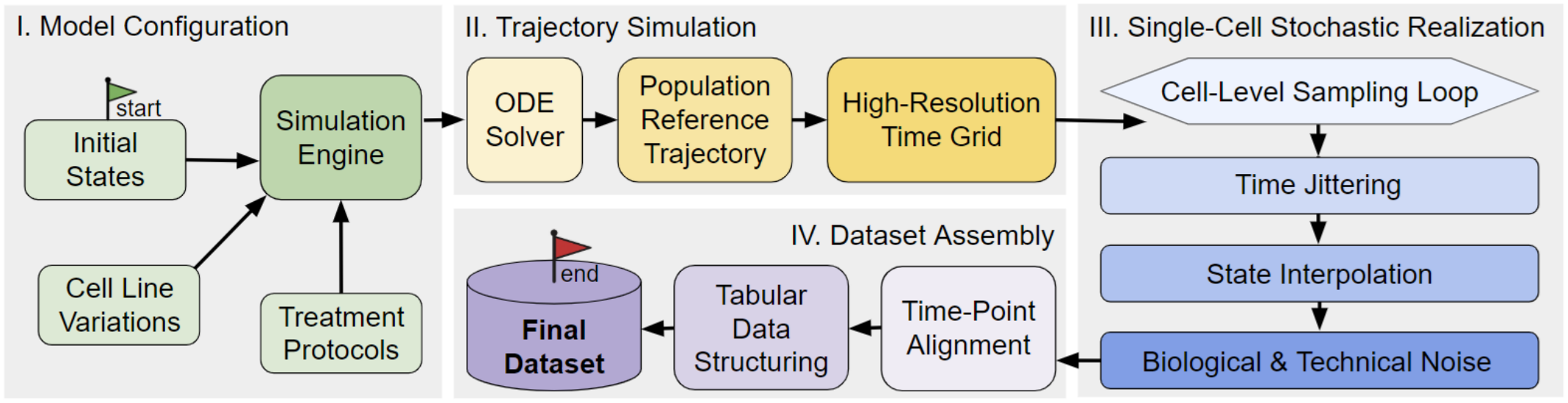
Overview of the synthetic single-cell proteomic dataset generation pipeline. The workflow comprises four modules: (**I**) model configuration, in which ODE system parameters, cell line variability, and treatment protocols are specified; (**II**) trajectory simulation, where the ODE system is numerically integrated to produce a deterministic population-level reference trajectory; (**III**) single-cell stochastic realization, introducing temporal jitter, state interpolation, and biological and technical noise to generate heterogeneous per-cell observations; and (**IV**) dataset assembly, in which simulated measurements are aligned to a common temporal grid and structured into a final tabular dataset suitable for downstream modeling and benchmarking.

### A. Module I: Model Configuration

The full simulation and data-generation pipeline is fully customizable and modular, being implemented through a Python-based application that generates a YAML configuration file. This modular design allows users to extend the framework by incorporating additional ODE models as needed. This application includes four pre-implemented ODE models (see Table I).

**TABLE I.**
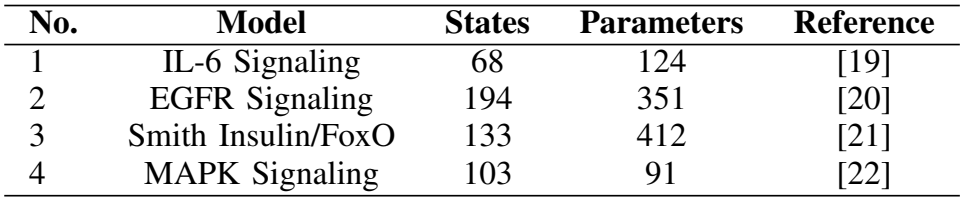
Implemented ODE Models With Number of States, Parameters, and References.

| **No.** | **Model** | **States** | **Parameters** | **Reference** |
|---|---|---|---|---|
| 1 | IL-6 Signaling | 68 | 124 | [19] |
| 2 | EGFR Signaling | 194 | 351 | [20] |
| 3 | Smith Insulin/FoxO | 133 | 412 | [21] |
| 4 | MAPK Signaling | 103 | 91 | [22] |

These four models were drawn from ODEbase [16], and were selected to span a broad range of signaling architectures and system sizes, from 68 to 194 states and 91 to 412 parameters (Table I). Two of them were chosen precisely because they occupy the upper extremes of the repository: the EGFR signaling model has the largest number of molecular species (194 states) of any model in ODEbase, while the Smith insulin/FoxO model has the largest number of kinetic parameters (412). The remaining two were selected for the biological centrality of the pathways they describe. IL-6 signaling through the JAK–STAT axis is a keystone regulator of inflammation, immune homeostasis, and the acute-phase response, and its dysregulation is implicated in chronic inflammatory and autoimmune disease as well as in cancer [17]. The MAPK cascade is a canonical, evolutionarily conserved signal-transduction module that couples extracellular growth and stress cues to proliferation, differentiation, and survival, and is among the most frequently deregulated pathways in human disease [18]. The models are curated from previously published and experimentally constrained studies (Table I), and their full rate equations are implemented in Python (Supplementary Table S1).

Within this application, it is possible to define the time domain by specifying the initial and final simulation times, as well as selecting the numerical solver for the ODE system (LSODA, BDF, RK45, RK23, Radau, or DOP853), together with the relative and absolute tolerances. For the results presented in this study, the LSODA solver was employed using its default tolerance settings (Relative tolerance: 1.0 *×* 10^−6^; Absolute tolerance: 1.0 *×* 10^*−*9^).

The collection of time points can be configured either as exact values or as intervals for each desired measurement. The option of specifying time ranges was introduced to incorporate variability across time points, reflecting the nature of real single-cell proteomic data, which captures heterogeneous cellular states at a given time. To further account for intra-cellular variability, a global noise component was incorporated, allowing the configuration of parameters such as the target mean coefficient of variation (CV), target mean standard deviation (STD), minimum and maximum values and overall mean.

For additional customization, a dedicated cell-line configuration page (Module I in Fig. 1) is provided, where users may manually define specific initial conditions or override model parameters. Alternatively, users may generate random cell lines by specifying the number of cells, the subset of markers to be perturbed, and the corresponding range of variation. Parameter scaling can also be applied to better align the system dynamics with the desired temporal behavior.

In the treatment configuration page, users may define the timing of perturbations and either set or increment the concentration of selected target markers. Additionally, a randomization mechanism is available, allowing the automatic selection of markers to be perturbed. This page further provides the option to define a homogeneous baseline addition across all markers, which can be used to generate consistent control conditions.

For the experiments conducted in this study, parameters were selected to closely match those used in the DREAM dataset. This includes the choice of time points [0, 7, 9, 13, 17, 40, 60], which correspond, respectively, to the ranges [15– 25, 22–32, 24–34, 28–38, 32–42, 55–65, 75–85], with the perturbation induced by the treatment starting at time 0. For cell line and treatment variability, all markers were randomly perturbed for each cell line within a range of 0 to 2.6, where 2.6 corresponds to the mean marker abundance observed in the DREAM dataset. The control baseline for treatment was defined as a condition with no perturbed markers.

### B. Module II: Trajectory Simulation

After selecting the desired parameters, the user can initiate the data-generation process by clicking the “Generate Dataset” button within the application. Following this action, the first step consists of numerically solving the system of ODEs that defines the modeled biological process. To accommodate discrete perturbations (e.g., treatments or parameter changes), the solver adopts a multi-segment integration strategy, preserving state continuity across intervention boundaries. The resulting output is a dense, deterministic trajectory that reflects the idealized, population-level dynamics of the biological system over time and serves as the ground-truth reference for downstream sampling.

### C. Module III: Single-Cell Stochastic Realization

This module converts the deterministic reference trajectory into heterogeneous single-cell observations. For each simulated cell, temporal jitter is introduced to emulate non-uniform experimental sampling. Cellular states are obtained by interpolating along the deterministic trajectory at the perturbed time points. Subsequently, proportional Gaussian noise is applied independently to each molecular marker: for each marker the noise standard deviation is set to a configurable fraction of that marker’s mean abundance, so that more abundant species carry proportionally larger absolute fluctuations, mirroring the intensity-dependent variability of real proteomic assays.

### D. Module IV: Dataset Assembly

In the final module, the simulated single-cell measurements are transformed into a structured dataset suitable for computational analysis. Individual stochastic realizations are aligned to a common temporal grid to ensure consistency across cells and replicates. The observations are then aggregated into a synthetic feature matrix, in which each cell is represented as a high-dimensional vector of molecular measurements. This process culminates in the generation of the final tabular dataset used for model training and evaluation; this CSV file mirrors the structure of real scProteomic datasets, such as those provided by the DREAM Challenge [11].

1. *Implementation and Reproducibility*

The pipeline is implemented in Python and organized around two components: a `ModelIntegrator`, which performs the multi-segment numerical integration using SciPy’s `solve_ivp` with the solver and tolerances configured as described above, and a `DataSimulator`, which orchestrates trajectory sampling, noise injection, and dataset assembly. All configuration, including the time grid, solver, cell lines (initial conditions `u0` and per-line `params_override`), treatments (interventions applied exactly at segment boundaries through `set` or `add` operations), and noise settings, is specified through a single human-readable YAML file, so that an entire dataset is fully described by its configuration. Stochastic components are drawn from a seeded random-number generator (`numpy.random.default_rng`), making every generated dataset exactly reproducible from its seed and configuration file.

### F. Evaluation of Synthesized Datasets

#### 1) Processing

The artificial datasets were preprocessed to ensure consistency and suitability for modeling. Metadata columns were standardized across three categorical variables: treatment, cell line, and time point. To match the dimensionality of the DREAM dataset, a subset of 34 markers was randomly selected from each synthetic model.

For each of the four signaling models (EGFR, IL-6, Insulin, and MAPK), three independent dataset instances — shuffle_a, shuffle_b, and shuffle_c — were generated using different randomized initial conditions, each containing a distinct randomized subset of 34 markers drawn from the full set of species available in the respective model. For each shuffle, a distinct target marker was individually selected (see Supplementary Table S3), yielding a total of 15 synthetic datasets evaluated alongside the DREAM reference dataset.

For the DREAM dataset, three distinct target markers were evaluated (ERK, S6K, and STAT3). These three markers were selected at random from the fixed set of available markers in the DREAM dataset, rather than being hand-picked for any biological property, so that the evaluation does not privilege targets chosen with prior knowledge of the signaling structure. For the synthetic datasets, where the available species differ across models, the target for each shuffle was likewise drawn at random from the species present in that model (Supplementary Table S3), so that prediction difficulty could be probed across heterogeneous targets rather than a single fixed marker.

The processed data were organized into two main file types according to the modeling task. The first contains all formatted samples across all time points and was used for training Model 1 (see Section II-F4), where the measured abundance of the target marker for each individual cell was used as the response variable (*Y* ). The second contains only baseline samples at *t* = 0 and serves as input for Model 2 (see Section II-F4). In this setting, the mean abundance of each marker was computed for each combination of cell line, treatment, and time point, and used as the response variable (*Y* ). Bootstrap sampling was applied within each condition at each time point (*k* = 10, *n* = 10,000) to improve estimate stability.

Finally, the data were partitioned into training and test sets. To assess model generalization, two additional evaluation subsets were constructed: one containing samples from one unseen treatment condition, and another containing samples from three unseen cell lines not present during training.

#### 2) Overall Assessments

Throughout the evaluation, all global statistics are computed over the pooled distribution of marker-abundance values: every numeric entry of the cell *×*marker matrix at *t* = 0 is treated as one sample of a single global abundance distribution per dataset, so that the reported mean, STD, CV, skewness, and kurtosis characterize the overall distribution of protein-abundance values across all cells, markers, and conditions rather than any single protein. In the predictive tasks (Sections III-B and II-F4), the quantity being predicted is the abundance of the designated target marker in each cell, using the remaining markers and the encoded metadata as inputs. The similarity between the artificial and DREAM datasets was evaluated through a combination of descriptive statistical analysis, distributional comparison, correlation structure assessment, and dimensionality reduction techniques. Initially, global statistical properties of each dataset were calculated, including mean, STD, CV, minimum and maximum values, skewness, and kurtosis, in order to characterize the overall distribution and variability of marker abundances [23].

To quantitatively compare data distributions between datasets, the Kolmogorov–Smirnov (KS) test and the Wasserstein distance were computed using all numeric values as one global distribution per dataset [24], [25]. The KS test was used to evaluate whether the datasets originated from the same underlying distribution, while the Wasserstein distance measured the magnitude of distributional differences.

#### 3) Ridge

To assess the predictive performance of regularized linear models on synthetic single-cell proteomic datasets, ridge regression models were trained to predict the abundance of a target marker using the remaining marker abundances and associated metadata as input features. Ridge regression was implemented with cross-validated selection of the regularization parameter over a logarithmic range of alpha values from 10^*−*4^ to 10^4^. Predictive accuracy was quantified using Root Mean Squared Error (RMSE) and Symmetric Mean Absolute Percentage Error (SMAPE).

#### 4) Random Forest

The predictive analysis was performed using two Random Forest-based approaches, both trained with 500 estimators and applied to each artificial dataset as well as to the DREAM dataset. Both models aimed to estimate the abundance of a target signaling protein from the remaining measured markers, with cell line and treatment information included as numerically encoded features. Model performance was evaluated using RMSE and SMAPE.

Model 1 was designed as a static prediction model, estimating the abundance of the target marker from the expression levels of all other measured markers within the same cell, independently of time. Beyond target prediction, this model was also used to evaluate the feature importance of individual markers, as well as the encoded cell line and treatment variables, using the Mean Decrease in Impurity (MDI) method. In this approach, each feature receives a score that reflects its average contribution to reducing prediction variance across all trees in the forest, with importance values normalized to sum to one.

Model 2 extends this framework to temporal prediction by modeling the dynamics of non-target markers across consecutive experimental time points. It consists of a sequence of six independently trained predictive models corresponding to the transitions [0 *→* 7], [7 *→* 9], [9 *→* 13], [13*→* 17], [17 *→* 40], and [40 *→* 60]. For the first transition, the model receives as input the abundance of all measured markers, excluding the target marker, at *t* = 0, and predicts the mean abundance of these same non-target markers at the next time point. The predicted output is then recursively used as input for the subsequent temporal model, enabling the iterative reconstruction of marker dynamics across the full temporal trajectory. At each predicted time point, the inferred abundances of the non-target markers are provided as input to the previously trained Model 1, which is then used to estimate the abundance of the target marker.

## III. Results and Discussion

### A. Overall Assessments

The comparison between the artificial and DREAM datasets at time *t* = 0 demonstrates that the proposed synthetic data generation framework was able to reproduce the global statistical properties of the original single-cell proteomic dataset with a high degree of similarity. Across all generated datasets, the mean abundance values remained close to the DREAM reference (2.6), with most synthetic datasets presenting mean values ranging from 2.5 to 2.9. Similarly, the STD, CV, minimum and maximum values were also consistently preserved, indicating that the framework was capable of maintaining both the central tendency and the relative dispersion observed in the experimental data (see Table II).

**TABLE II.** Global statistical comparison between artificial datasets and DREAM, as the min–max range across shuffles *a, b, c*. Synthetic Min/Max were *−*0.6/14.0 (DREAM *−*1.1/14.3); full per-shuffle values in Supplementary Table S2.

| **Dataset** | **Mean** | **STD** | **CV** | **Skew** | **Kurt** | **KS** | **Was** |
|---|---|---|---|---|---|---|---|
| *IL*6<sub>*ERK*</sub> | 2.5–2.7 | 1.3–1.6 | 0.5–0.6 | 1.7–2.0 | 5.6–9.3 | 0.1 | 0.2–0.3 |
| *IL*6 | 2.5–2.9 | 1.2–1.7 | 0.5–0.6 | 1.6–2.0 | 3.9–11.5 | 0.1 | 0.2–0.3 |
| *MAPK* | 2.6–2.7 | 1.2–1.4 | 0.5 | 2.4–2.8 | 9.5–15.9 | 0.1 | 0.3–0.4 |
| *EGFR* | 2.4–2.9 | 0.9–1.8 | 0.4–0.6 | 2.5–3.9 | 7.5–40.1 | 0.2 | 0.4–0.6 |
| *Insulin* | 2.6–2.7 | 1.1–1.3 | 0.4–0.5 | 3.2–3.6 | 18.5–32.8 | 0.1 | 0.4 |
| DREAM | 2.6 | 1.6 | 0.6 | 1.6 | 6.2 | – | – |

Regarding higher-order distributional statistics, the synthetic datasets also showed strong similarities to the experimental dataset. All datasets exhibited positive skewness and elevated kurtosis values, reflecting asymmetric, heavy-tailed distributions that are characteristic of single-cell proteomic measurements (see Fig. 2 for examples of the best and worst cases). In particular, the IL-6-derived datasets showed skewness and kurtosis values closely aligned with DREAM, whereas the MAPK, EGFR, and Insulin datasets reproduced more pronounced heavy-tail behavior, with kurtosis values ranging from 9.5 to 40.1 (see Table II). This broader range of kurtosis values can be explained by the effect of the noise model, which is applied across all markers. In datasets with a larger number of species, such as EGFR, the selection of only 34 markers can have a stronger impact on the observed distributional shape, increasing the variability of higher-order statistics.

**Fig. 2.**
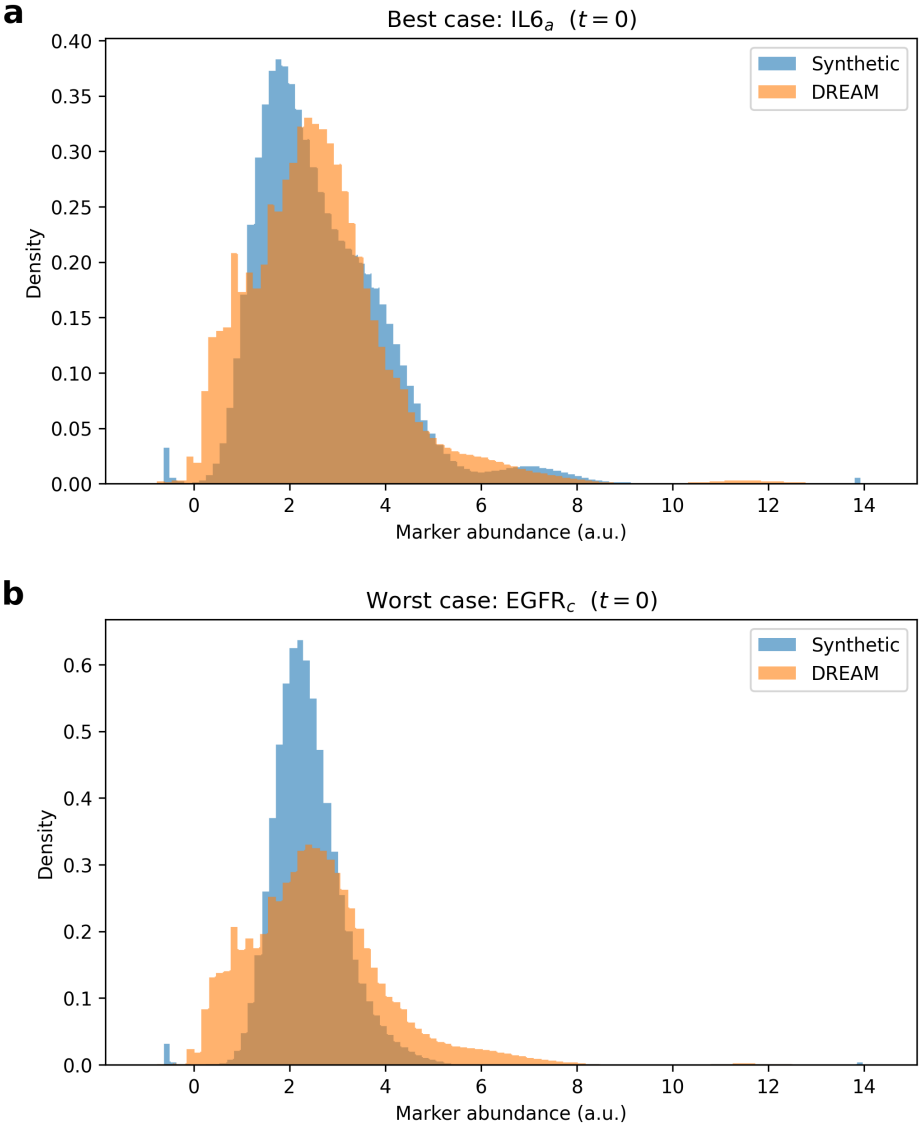
Comparison of global value distributions between synthetic (blue) and DREAM (orange) datasets at time *t* = 0. Both graphs depict the DREAM dataset against: (a) the best-case dataset, *IL*6_*a*_; (b) the worst-case dataset, *EGFR*_*c*_. The horizontal axis is marker abundance (arbitrary units) and the vertical axis is the normalized frequency (probability density); “best” and “worst” denote the smallest and largest Kolmogorov–Smirnov distance to DREAM, respectively (Table II).

The global similarity metrics further reinforce this interpretation. The KS statistic was ≤ 0.2 for every synthetic dataset (median 0.1; the maximum of 0.2 was reached only for the three EGFR datasets; Table II), indicating limited divergence between the cumulative distributions of the synthetic and DREAM data. The Wasserstein distance ranged from 0.2 to 0.6 (Table II); relative to the DREAM mean abundance of 2.6, this corresponds to a shift of roughly 8–23% of the mean, indicating that the generated datasets preserved the overall structure of the original distribution while still allowing controlled, quantifiable variability between different simulated biological systems.

### B. Ridge

The Ridge regression results, summarized as SMAPE in Table III with the full per-shuffle target markers and RMSE reported in Supplementary Table S3, demonstrate that several of the synthetic datasets produced prediction tasks that were as challenging as, and in some cases more challenging than, those observed in the DREAM experimental dataset across multiple target markers and signaling models. Among the DREAM targets, the most challenging was STAT3, which produced an RMSE of 0.88 and the highest SMAPE of the DREAM shuffles (38%; Table III), representing a prediction difficulty comparable to those observed in the synthetic datasets, particularly in the MAPK-derived models, where RMSE values reached up to 0.83 (Supplementary Table S3). Moreover, the remaining synthetic models also achieved comparable error magnitudes, with RMSE values ranging from approximately 0.79 to 0.99 (Supplementary Table S3).

**TABLE III.** Ridge regression SMAPE (%) per dataset, as the min–max range across shuffles *a, b, c*. Per-shuffle target markers and RMSE in Supplementary Table S3.

| **Dataset** | **SMAPE (%)** |
|---|---|
| *EGFR* | 16–21 |
| *IL*6 | 21–27 |
| *Insulin* | 23–24 |
| *MAPK* | 15–21 |
| *DREAM* | 22–38 |

The increased difficulty of the synthetic datasets in comparison with the biological DREAM data can be attributed to the random error introduced during dataset generation in order to reproduce the global statistical properties of the DREAM distributions, particularly the STD and CV. While the variability observed in DREAM reflects natural biological and experimental heterogeneity, the synthetic framework reproduces these statistical characteristics through controlled stochastic perturbations applied to the simulated data. Consequently, depending on the selected noise parameters, the generated datasets may contain stronger unstructured variability than the original biological measurements, thereby increasing prediction difficulty.

To address this issue, it is possible to adjust the STD and CV values, as discussed in Section II-A. This effect can be directly observed in the MAPK-derived dataset generated with shuffle *a*. Using a CV of 0.1 and an STD of 0.5, the Ridge model achieved an RMSE of 0.42 and a SMAPE of 0.07. However, when the STD was increased to 1.0 while maintaining the same CV, the RMSE increased to 0.65 and the SMAPE to 0.11, demonstrating that increasing the magnitude of the introduced stochastic noise directly increases the difficulty of the prediction task. Therefore, by controlling the STD and CV parameters, the proposed framework allows the generation of synthetic datasets with distinct levels of complexity and variability, enabling users to tailor the datasets according to the desired benchmarking difficulty and statistical behavior.

Another important point to address is that the DREAM dataset exhibited greater variability in predictive performance across targets (RMSE values ranging from 0.57 to 0.88; Supplementary Table S3). This behavior is consistent with the broader biological diversity represented in the DREAM dataset. The DREAM markers originated from heterogeneous signaling processes with distinct regulatory dynamics and pathway interactions, whereas the synthetic datasets were generated from mechanistic simulations constrained to specific and highly interconnected signaling pathways. Consequently, the artificial datasets produced more homogeneous predictive behavior across targets, since the generated markers were intrinsically linked by the underlying ODE-based signaling models and shared simulation assumptions.

Although this characteristic differentiates realistic biological data from the artificial datasets, the existence of prior knowledge regarding the underlying interactions represents an important advantage of the synthetic framework. Because the signaling relationships and perturbation mechanisms are known during dataset generation, the artificial datasets provide a controlled ground truth that can support model explainability, interpretation, and benchmarking analyses in ways that are difficult to achieve using purely experimental datasets.

### C. Random Forest Models

The results obtained with the Random Forest Model 1 were similar to those observed for the Ridge regression model described in Section III-B, and the same discussion and interpretations are applicable here. These results are presented in Table IV.

**TABLE IV.** Random Forest Model 1 (time-agnostic) SMAPE (%) across the Test, Extra Cell, and Extra Treatment sets, as the min–max range across shuffles *a, b, c*. Full per-shuffle RMSE/SMAPE in Supplementary Table S4.

| **Dataset** | **Test** | **Extra Cell** | **Extra Treatment** |
|---|---|---|---|
| *EGFR* | 12.2–17.2 | 16.2–20.7 | 17.7–21.1 |
| *IL*6 | 14.4–22.1 | 19.4–27.5 | 17.7–26.6 |
| *Insulin* | 19.4–19.5 | 23.1–24.4 | 23.3–24.4 |
| *MAPK* | 11.5–17.0 | 14.0–21.1 | 13.8–21.1 |
| *DREAM* | 19.2–32.2 | 23.8–46.7 | 29.2–52.2 |

In addition to the standard test evaluation, the *extra cell* and *extra treatment* scenarios were also evaluated. Across all datasets and shuffle configurations, the RMSE and SMAPE values were consistently higher in these additional evaluations, demonstrating that the distribution shifts introduced by unseen cell lines and treatments were successfully preserved in the artificial datasets. Quantitatively, this increase is systematic: for every synthetic dataset the Extra Cell and Extra Treatment SMAPE exceeds the corresponding Test SMAPE (Table IV; full per-shuffle RMSE and SMAPE in Supplementary Table S4), whereas the DREAM dataset shows the largest and most variable shifts, with SMAPE rising from a Test value of 19.2–32.2% to as much as 52.2% on Extra Treatment. The same pattern holds for RMSE (Supplementary Table S4): for example, EGFR shuffle a rises from 0.73 to 0.80, Insulin shuffle c from 0.89 to 1.00, and DREAM shuffle c degrades from a Test RMSE of 0.72 to 1.10 on Extra Cell and 1.20 on Extra Treatment. The synthetic generator therefore reproduces, in a controlled manner, the covariate shift caused by unseen cell lines and treatments that is characteristic of the real data, while keeping its magnitude tunable.

Additionally, the importance of the treatment and cell line metadata variables was evaluated, and the values obtained were comparable between the DREAM and synthetic datasets. The synthetic datasets presented feature importance values ranging from approximately 0.01 to 0.05, while the DREAM dataset ranged from 0.01 to 0.19 (see Table V). This parameter can be calibrated by modifying both the magnitude and frequency of perturbations, including the number of affected markers, the intensity of the changes applied in the simulation configurations, and even the reaction constants associated with specific cell lines. These modifications can be personalized on a cell-by-cell basis, resulting in higher or lower importance values for the metadata features (see Section II-A). We observed that, for the synthetic datasets, one strategy to reduce the RMSE values was to increase the influence of treatment and cell line effects within the generated data.

**Table V.**
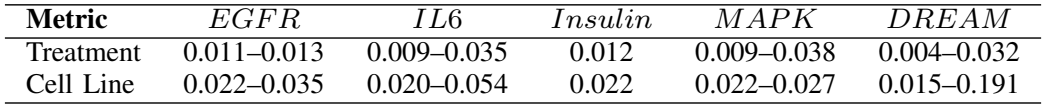
Feature importance of encoded treatment and cell line metadata, as the min–max range across shuffles *a, b, c*. Per-shuffle values in Supplementary Table S5.

| **Metric** | *EGFR* | *IL*6 | *Insulin* | *MAPK* | *DREAM* |
|---|---|---|---|---|---|
| Treatment | 0.011–0.013 | 0.009–0.035 | 0.012 | 0.009–0.038 | 0.004–0.032 |
| Cell Line | 0.022–0.035 | 0.020–0.054 | 0.022 | 0.022–0.027 | 0.015–0.191 |

Model 2 demonstrates a strong ability to capture the temporal dynamics of the artificial datasets, achieving consistently low errors throughout the entire prediction horizon (see Table VI). SMAPE remains between roughly 2.1% and 6.0% (Table VI) and RMSE in the range 0.05–0.17 (Supplementary Table S6), with both metrics staying nearly flat as the time point increases and stable across all three shuffle conditions, indicating that the model generalizes reliably regardless of how training and test sets are composed.

**TABLE VI.** Random Forest Model 2 SMAPE (%) across six forecast time points (7, 9, 13, 17, 40, 60), as the min–max range across shuffles *a, b, c*. Full per-shuffle RMSE/SMAPE in Supplementary Table S6.

| **Dataset** | **7** | **9** | **13** | **17** | **40** | **60** |
|---|---|---|---|---|---|---|
| *EGFR* | 2.9–3.5 | 2.9–3.4 | 2.9–3.4 | 2.7–3.4 | 2.5–3.2 | 2.3–3.1 |
| *IL*6 | 2.8–3.9 | 2.8–4.3 | 3.0–5.0 | 2.9–5.8 | 2.9–6.0 | 2.6–5.5 |
| *Insulin* | 3.8–4.6 | 3.9–4.5 | 3.8–4.7 | 3.9–4.9 | 3.8–4.6 | 2.1–4.3 |
| *MAPK* | 2.5–3.9 | 2.9–3.9 | 3.1–3.9 | 3.4–4.4 | 3.9–5.7 | 3.8–5.9 |
| *DREAM* | 3.9–10.4 | 5.4–13.2 | 11.7–20.0 | 15.7–19.5 | 8.5–17.0 | 11.7–21.5 |

Likewise, DREAM initially follows a similar pattern: at time point 7, errors are comparable to those of the artificial datasets (SMAPE 3.9–10.4%, Table VI; RMSE 0.12– 0.27, Supplementary Table S6), suggesting that the model captures short-term dynamics reasonably well even in a more complex feature space. However, unlike the artificial datasets where errors remain flat, performance degrades sharply as the prediction horizon extends: by time point 13, SMAPE climbs to 11.7–20.0% (RMSE 0.38–0.69; Supplementary Table S6), with shuffle c producing the worst results (SMAPE of 21.5% at time point 60). This divergence from the stable behavior observed in the ODE datasets, combined with the strong sensitivity to shuffle condition, suggests that DREAM’s broader and less directly coupled marker space introduces compounding uncertainty that the model cannot sustain across longer horizons.

A key structural difference explains this contrast. The ODE-based datasets are composed exclusively of markers that contribute directly and causally to the target, giving the model a feature space mechanistically coupled to the predicted quantity. DREAM, by contrast, contains a more diverse set of markers with indirect, heterogeneous relationships to the target, reflecting the broader complexity of real signaling networks where species may interact through feedback loops or operate on different timescales. The artificial datasets therefore serve as a good sanity-check regime, where the model performs well precisely because the dynamics are fully tractable, the feature-target dependencies are unambiguous, and the ground truth is exactly known.

## IV. Conclusion

In this work, we developed a generative framework that synthesizes single-cell proteomics datasets through a modular and reusable pipeline. By combining controlled randomization of initial conditions, kinetic parameters, sampling schemes, and measurement noise within an ODE-based model of a signaling pathway, the framework produces heterogeneous, cell line and treatment-specific datasets with known ground-truth dynamics. These synthetic datasets can therefore be used to train and benchmark predictive models.

Despite these advantages, the framework has three main limitations that should be considered when interpreting the generated data. First, its mechanistic model captures only a subset of the biological processes underlying real proteomic responses, omitting much of the broader regulatory complexity of cellular signaling. Second, detailed reaction networks that distinguish multiple molecular forms, such as unphosphorylated, phosphorylated, and complexed species, may exceed the resolution of experimental measurements, since real proteomic readouts often collapse several modeled species into a single marker. Third, treatments are implemented as user-defined perturbations, and their effectiveness depends on prior knowledge of which targets should be perturbed and how. Poorly chosen perturbations may therefore fail to produce distinguishable or physiologically plausible responses.

These limitations also define clear directions for future development. Future work will extend the framework toward more biologically complete models by incorporating additional pathways, explicit drug–target interactions, and more realistic perturbation schemes. Overall, the proposed framework provides a valuable testbed for methodological development and benchmarking in single-cell proteomics.

## Supporting information

Supplementary Material: statistical validation, predictive benchmarks, and ODE models

LaTeX sources, bibliography, figures, and supplementary model dependencies

## Data Availability

Supplementary material provides the full, uncondensed main-text tables (Supplementary Tables S1–S6). Source code: https://github.com/cristiano-campos/scProteomics-GenerativeModel_app/releases/tag/v1.0.0.

Datasets (Google Drive): raw https://drive.google.com/drive/folders/1PwIticcDRkP_giSZEQaqHniLytRduQBJ?usp=sharing, processed https://drive.google.com/drive/folders/1y2sd78wUb6B3XcgBNOxoAnMkWVOdbm99?usp=sharing; these will be deposited on Zenodo with a permanent DOI upon publication.

## Author Contributions Statement

C.A.M.R. and M.S.R. designed the study; C.A.M.R. ran the experiments; C.A.M.R. and C.G.S.C. developed the code and repository; all authors analyzed the results and reviewed the manuscript.

## Acknowledgments

This work was supported by the São Paulo Research Foundation (FAPESP: 2024/19180-3), Instituto de Computação, UNICAMP.

## Generative AI Statement

Generative AI models GPT-5.x (OpenAI) and Claude Opus 4.x (Anthropic) were used for coding assistance and to support manuscript revision. No AI tools were used to generate the scientific content or to write the substantive text of the manuscript sections.

