## Supplementary Material: statistical validation, predictive benchmarks, and ODE models for "A Generative Model for Synthesizing Single-Cell Proteomic Datasets for Dynamic Modeling of Cell Signaling Pathways"

This document collects all supplementary material accompanying the main manuscript. It is organized in two parts. **Part I** provides the complete, uncondensed result tables: in the main text, the per-shuffle results have been summarized as min–max ranges across the three data shuffles (*a*, *b*, *c*) and, for the predictive models, restricted to the SMAPE metric; the full per-shuffle values, target markers, and RMSE are reported here. Table S1 lists the model rate-equation summary; Table S2 corresponds to Table II of the main text; Table S3 to Table III; Table S4 to Table IV; Table S5 to Table V; and Table S6 to Table VI. **Part II** provides the complete ordinary differential equation (ODE) systems and default parameter values for the four signaling models, together with their state-variable listings.

### Part I Supplementary Tables

Table S1: Model rate equations. The four ODE models were drawn from ODEbase (Lüders, Sturm, and Radulescu, 2022; doi:10.1093/bioadv/vbac027) and their complete symbolic rate equations are implemented as commented Python modules in the software repository (`https://github.com/cristiano-campos/scProteomics-GenerativeModel_app`). The models, with their number of states and parameters, are summarized below; their fully expanded ODE systems and default parameter values are given in Part II of this document.

| No. | Model | States | Parameters | Reference |
|:---:|---|:---:|:---:|---|
| 1 | IL-6 Signaling | 68 | 124 | Singh *et al.* (2006) |
| 2 | EGFR Signaling | 194 | 351 | Ung *et al.* (2008) |
| 3 | Smith Insulin/FoxO | 133 | 412 | Smith & Shanley (2013) |
| 4 | MAPK Signaling | 103 | 91 | Hornberg *et al.* (2005) |

Table S2: Full global statistical comparison between the artificial datasets and DREAM at time $t = 0$, reported per data shuffle (*a*, *b*, *c*). Condensed as ranges in Table II of the main text.

| Dataset | Shuffle | Mean | STD | CV | Min | Max | Skew | Kurt | KS | Was |
|---|---|---|---|---|---|---|---|---|---|---|
| | a | 2.7 | 1.5 | 0.5 | -0.6 | 14.0 | 1.7 | 6.7 | 0.1 | 0.2 |
| $IL6_{ERK}$ | b | 2.7 | 1.6 | 0.6 | -0.6 | 14.0 | 1.9 | 5.6 | 0.1 | 0.2 |
| | c | 2.5 | 1.3 | 0.5 | -0.6 | 14.0 | 2.0 | 9.3 | 0.1 | 0.3 |
| | a | 2.9 | 1.7 | 0.6 | -0.6 | 14.0 | 1.6 | 3.9 | 0.1 | 0.3 |
| $IL6$ | b | 2.6 | 1.5 | 0.6 | -0.6 | 14.0 | 2.0 | 6.6 | 0.1 | 0.2 |
| | c | 2.5 | 1.2 | 0.5 | -0.6 | 14.0 | 1.9 | 11.5 | 0.1 | 0.3 |
| | a | 2.6 | 1.4 | 0.5 | -0.6 | 14.0 | 2.8 | 12.8 | 0.1 | 0.4 |
| $MAPK$ | b | 2.6 | 1.2 | 0.5 | -0.6 | 14.0 | 2.6 | 15.9 | 0.1 | 0.4 |
| | c | 2.7 | 1.4 | 0.5 | -0.6 | 14.0 | 2.4 | 9.5 | 0.1 | 0.3 |
| | a | 2.9 | 1.8 | 0.6 | -0.6 | 14.0 | 2.5 | 7.5 | 0.2 | 0.4 |
| $EGFR$ | b | 2.6 | 1.5 | 0.6 | -0.6 | 14.0 | 3.7 | 16.7 | 0.2 | 0.5 |
| | c | 2.4 | 0.9 | 0.4 | -0.6 | 14.0 | 3.9 | 40.1 | 0.2 | 0.6 |
| | a | 2.6 | 1.1 | 0.4 | -0.6 | 14.0 | 3.6 | 32.8 | 0.1 | 0.4 |
| $Insulin$ | b | 2.6 | 1.1 | 0.4 | -0.6 | 14.0 | 3.5 | 31.9 | 0.1 | 0.4 |
| | c | 2.7 | 1.3 | 0.5 | -0.6 | 14.0 | 3.2 | 18.5 | 0.1 | 0.4 |
| DREAM | | 2.6 | 1.6 | 0.6 | -1.1 | 14.3 | 1.6 | 6.2 | – | – |

Table S3: Full Ridge regression prediction performance (RMSE and SMAPE), showing the target markers across the three data shuffles (*a*, *b*, *c*) for each signaling-pathway dataset. Condensed to SMAPE ranges in Table III of the main text.

| **Dataset** | **Shuffle** | **Target** | **RMSE** | **SMAPE (%)** |
|---|---|---|---|---|
| | a | species_163 | 0.79 | 21 |
| $EGFR$ | b | species_13 | 0.80 | 21 |
| | c | species_36 | 0.81 | 16 |
| | a | SHP2 | 0.80 | 22 |
| $IL6$ | b | (IL6-gp80-gp130-JAK)2 | 0.80 | 27 |
| | c | ERK | 0.82 | 21 |
| | a | extracellular ROS | 0.99 | 24 |
| $Insulin$ | b | IRS1_TyrP_PI3K | 0.99 | 24 |
| | c | cytoplasm SOD2 | 0.98 | 23 |
| | a | ERKi_PP | 0.83 | 15 |
| $MAPK$ | b | _EGF_EGFR_2_GAP_Grb2_Prot | 0.82 | 21 |
| | c | _EGF_EGFRi_2_GAP_Grb2_Sos | 0.82 | 21 |
| | a | ERK | 0.67 | 22 |
| $DREAM$ | b | S6K | 0.57 | 25 |
| | c | STAT3 | 0.88 | 38 |

Table S4: Full prediction performance (RMSE and SMAPE, %) of Random Forest Model 1 (time-agnostic) across the three evaluation sets (Test, Extra Cell, and Extra Treatment) for the three data shuffles (*a*, *b*, *c*). Condensed to SMAPE ranges in Table IV of the main text.

| **Dataset** | **Shuffle** | **Test** | | **Extra Cell** | | **Extra Treatment** | |
|---|---|---|---|---|---|---|---|
| | | **RMSE** | **SMAPE** | **RMSE** | **SMAPE** | **RMSE** | **SMAPE** |
| *EGFR* | a | 0.73 | 17.20 | 0.80 | 20.66 | 0.80 | 21.07 |
| | b | 0.74 | 17.13 | 0.80 | 20.58 | 0.80 | 21.15 |
| | c | 0.72 | 12.24 | 0.81 | 16.20 | 0.82 | 17.72 |
| *IL6* | a | 0.74 | 18.31 | 0.80 | 22.01 | 0.79 | 21.41 |
| | b | 0.74 | 22.12 | 0.81 | 27.48 | 0.80 | 26.61 |
| | c | 0.72 | 14.43 | 0.85 | 19.42 | 0.80 | 17.67 |
| *Insulin* | a | 0.88 | 19.43 | 0.99 | 24.20 | 0.99 | 24.38 |
| | b | 0.89 | 19.47 | 0.97 | 24.36 | 0.98 | 24.07 |
| | c | 0.89 | 19.39 | 1.00 | 23.13 | 0.99 | 23.32 |
| *MAPK* | a | 0.73 | 11.47 | 0.80 | 13.96 | 0.83 | 13.79 |
| | b | 0.76 | 16.99 | 0.83 | 21.09 | 0.82 | 20.37 |
| | c | 0.75 | 16.94 | 0.82 | 20.68 | 0.82 | 21.10 |
| *DREAM* | a | 0.56 | 19.18 | 0.70 | 23.82 | 0.99 | 30.55 |
| | b | 0.54 | 28.10 | 0.60 | 26.98 | 0.62 | 29.16 |
| | c | 0.72 | 32.18 | 1.10 | 46.68 | 1.20 | 52.24 |

Table S5: Full feature importance values associated with the encoded treatment and cell line metadata variables across the DREAM and synthetic datasets, per data shuffle (*a*, *b*, *c*). Condensed to ranges in Table V of the main text.

| **Shuffle** | **Metric** | *EGFR* | *IL6* | *Insulin* | *MAPK* | *DREAM* |
|---|---|---|---|---|---|---|
| a | Treatment | 0.011 | 0.035 | 0.012 | 0.038 | 0.032 |
| a | Cell Line | 0.022 | 0.054 | 0.022 | 0.027 | 0.040 |
| b | Treatment | 0.011 | 0.010 | 0.012 | 0.010 | 0.004 |
| b | Cell Line | 0.022 | 0.020 | 0.022 | 0.022 | 0.015 |
| c | Treatment | 0.013 | 0.009 | 0.012 | 0.009 | 0.016 |
| c | Cell Line | 0.035 | 0.020 | 0.022 | 0.022 | 0.191 |

Table S6: Full prediction performance (RMSE and SMAPE, %) of Random Forest Model 2 across the six forecast time points (7, 9, 13, 17, 40, 60) for the three data shuffles (*a*, *b*, *c*) per signaling-pathway dataset. Condensed to SMAPE ranges in Table VI of the main text.

| **Dataset** | **Shuffle** | **7** | | **9** | | **13** | | **17** | | **40** | | **60** | |
|---|---|---|---|---|---|---|---|---|---|---|---|---|---|
| | | **RMSE** | **SMAPE** | **RMSE** | **SMAPE** | **RMSE** | **SMAPE** | **RMSE** | **SMAPE** | **RMSE** | **SMAPE** | **RMSE** | **SMAPE** |
| *EGFR* | a | 0.07 | 2.92 | 0.07 | 2.88 | 0.07 | 2.86 | 0.07 | 2.67 | 0.06 | 2.54 | 0.06 | 2.33 |
| | b | 0.08 | 3.03 | 0.08 | 3.22 | 0.08 | 3.09 | 0.07 | 2.98 | 0.08 | 3.19 | 0.07 | 2.85 |
| | c | 0.14 | 3.50 | 0.13 | 3.42 | 0.13 | 3.35 | 0.13 | 3.38 | 0.13 | 3.16 | 0.12 | 3.15 |
| *IL6* | a | 0.09 | 2.84 | 0.09 | 2.80 | 0.09 | 2.97 | 0.09 | 2.93 | 0.10 | 3.30 | 0.10 | 3.29 |
| | b | 0.08 | 3.85 | 0.07 | 3.59 | 0.07 | 3.63 | 0.07 | 3.66 | 0.06 | 2.92 | 0.05 | 2.62 |
| | c | 0.07 | 3.60 | 0.08 | 4.31 | 0.09 | 5.02 | 0.11 | 5.79 | 0.11 | 6.02 | 0.10 | 5.49 |
| *Insulin* | a | 0.11 | 3.80 | 0.11 | 3.86 | 0.11 | 3.81 | 0.11 | 3.86 | 0.11 | 3.80 | 0.11 | 4.02 |
| | b | 0.13 | 4.63 | 0.12 | 4.47 | 0.13 | 4.70 | 0.13 | 4.51 | 0.13 | 4.64 | 0.12 | 4.33 |
| | c | 0.12 | 4.26 | 0.12 | 4.17 | 0.13 | 4.38 | 0.14 | 4.91 | 0.11 | 3.85 | 0.07 | 2.13 |
| *MAPK* | a | 0.16 | 3.89 | 0.17 | 3.93 | 0.17 | 3.94 | 0.17 | 3.90 | 0.17 | 3.89 | 0.16 | 3.77 |
| | b | 0.08 | 3.02 | 0.08 | 2.91 | 0.09 | 3.08 | 0.09 | 3.35 | 0.11 | 4.20 | 0.12 | 5.08 |
| | c | 0.07 | 2.55 | 0.08 | 2.90 | 0.10 | 3.79 | 0.11 | 4.38 | 0.13 | 5.67 | 0.14 | 5.86 |
| *DREAM* | a | 0.16 | 3.89 | 0.38 | 5.86 | 0.69 | 17.80 | 0.60 | 15.68 | 0.65 | 15.42 | 0.68 | 17.03 |
| | b | 0.12 | 4.26 | 0.17 | 5.42 | 0.38 | 11.70 | 0.44 | 16.23 | 0.27 | 8.52 | 0.34 | 11.72 |
| | c | 0.27 | 10.45 | 0.45 | 13.22 | 0.66 | 20.02 | 0.73 | 19.53 | 0.50 | 17.03 | 0.62 | 21.52 |

### Part II Complete ODE Systems and Parameter Values for the Four Signaling Models

This part fully specifies the four ordinary differential equation (ODE) signaling models used in the main text (Table I). For each model we report its source reference, its state variables, the complete set of default kinetic parameters, and the full system of ODEs. To guarantee exact correspondence with the simulations, all state names, parameter values, and right-hand-side equations were extracted programmatically from the reference implementation that accompanies the paper (the `src/model*.py` modules of the repository), rather than transcribed by hand. In every model the state vector is written $x = (x_1, \ldots, x_n)$, kinetic parameters are written $k_j$, and the equations use mass-action and Hill-type kinetics exactly as implemented. Compartment-volume parameters appear explicitly in the equations as implemented (e.g., a trailing division by an extracellular-volume parameter).

*Note on table numbering:* within the model specifications below, the per-model state-variable and parameter tables retain their original labels (Table S1, Table S2, …) as generated for the standalone model document; the page numbering also follows that standalone document. These are internal to Part II and are distinct from the result tables S1–S6 of Part I.

### S1 IL-6 Signaling

Source model: Singh, Jayaraman & Hahn (2006) [1]. 68 state variables, 124 kinetic parameters. The full right-hand side is divided by the extracellular compartment volume $k_{106}$ (and $k_{107}$ for nuclear species), as in the reference implementation.

The state vector is $x = (x_1, \ldots, x_{68})$; species names are listed in Table S1 and the default kinetic parameters in Table S2. The system of ordinary differential equations is given below.

Table S1: State variables of the IL-6 Signaling model.

| $i$ | Species | $i$ | Species |
|---:|:---|---:|:---|
| $x_{1}$ | `gp80` | $x_{35}$ | `SOS` |
| $x_{2}$ | `IL6-gp80` | $x_{36}$ | `Ras-GDP` |
| $x_{3}$ | `gp130` | $x_{37}$ | `Ras-GTP` |
| $x_{4}$ | `JAK` | $x_{38}$ | `Grb2-SOS` |
| $x_{5}$ | `gp130-JAK` | $x_{39}$ | `(IL6-gp80-gp130-JAK)ast2-SHP2ast` |
| $x_{6}$ | `IL6-gp80-gp130-JAK` | $x_{40}$ | `(IL6-gp80-gp130-JAK)ast2-SHP2astGrb2` |
| $x_{7}$ | `(IL6-gp80-gp130-JAK)2` | $x_{41}$ | `(IL6-gp80-gp130-JAK)ast2-SHP2-Grb2` |
| $x_{8}$ | `(IL6-gp80-gp130-JAK)ast2` | $x_{42}$ | `(IL6-gp80-gp130-JAK)ast2-SHP2astGrb2-SOS-Ras-GDP` |
| $x_{9}$ | `STAT3C` | $x_{43}$ | `(IL6-gp80-gp130-JAK)ast2-SHP2astGrb2-SOS-Ras-GTP` |
| $x_{10}$ | `STAT3Cast` | $x_{44}$ | `SHP2ast-Grb2-SOS` |
| $x_{11}$ | `(IL6-gp80-gp130-JAK)ast2-STAT3C` | $x_{45}$ | `SHP2ast-Grb2` |
| $x_{12}$ | `(IL6-gp80-gp130-JAK)ast2-STAT3Cast` | $x_{46}$ | `SHP2ast` |
| $x_{13}$ | `STAT3Cast-STAT3Cast` | $x_{47}$ | `Raf` |
| $x_{14}$ | `STAT3C-STAT3Cast` | $x_{48}$ | `Raf-Ras-GTP` |
| $x_{15}$ | `SHP2` | $x_{49}$ | `Ras-GTPast` |
| $x_{16}$ | `(IL6-gp80-gp130-JAK)ast2-JAK` | $x_{50}$ | `Phosp1` |
| $x_{17}$ | `PP1` | $x_{51}$ | `Rafast` |
| $x_{18}$ | `PP1-STAT3Cast` | $x_{52}$ | `Rafast-Phosp1` |
| $x_{19}$ | `PP1-STAT3Cast-STAT3Cast` | $x_{53}$ | `MEK` |
| $x_{20}$ | `STAT3Nast-STAT3Nast` | $x_{54}$ | `MEK-Rafast` |
| $x_{21}$ | `STAT3Nast` | $x_{55}$ | `MEK-P` |
| $x_{22}$ | `STAT3N` | $x_{56}$ | `MEK-P-Rafast` |
| $x_{23}$ | `PP2` | $x_{57}$ | `MEK-PP` |
| $x_{24}$ | `STAT3N-STAT3Nast` | $x_{58}$ | `MEK-PP-Phosp2` |
| $x_{25}$ | `Mrna-SOCS3N` | $x_{59}$ | `Phosp2` |
| $x_{26}$ | `Mrna-SOCS3C` | $x_{60}$ | `MEK-P-Phosp2` |
| $x_{27}$ | `PP2-STAT3Nast-STAT3Nast` | $x_{61}$ | `ERK` |
| $x_{28}$ | `PP2-STAT3Nast` | $x_{62}$ | `ERK-MEK-PP` |
| $x_{29}$ | `SOCS3` | $x_{63}$ | `ERK-P` |
| $x_{30}$ | `(IL6-gp80-gp130-JAK)ast2-SOCS3` | $x_{64}$ | `ERK-P-MEK-PP` |
| $x_{31}$ | `(IL6-gp80-gp130-JAK)ast2-STAT3C-SOCS3` | $x_{65}$ | `ERK-PP` |
| $x_{32}$ | `(IL6-gp80-gp130-JAK)ast2-STAT3C-SOCS3-SHP2` | $x_{66}$ | `Phosp3` |
| $x_{33}$ | `(IL6-gp80-gp130-JAK)ast2-STAT3C-SHP2` | $x_{67}$ | `ERK-PP-Phosp3` |
| $x_{34}$ | `Grb2` | $x_{68}$ | `ERK-P-Phosp3` |

Table S2: Default kinetic parameters of the IL-6 Signaling model (values as implemented).

| Param | Value | Param | Value | Param | Value |
|:---|---:|:---|---:|:---|---:|
| $k_{1}$ | 0.38 | $k_{43}$ | 0.2 | $k_{85}$ | 0.011 |
| $k_{2}$ | 0.1 | $k_{44}$ | 0.2 | $k_{86}$ | 0.001833 |
| $k_{3}$ | 0.05 | $k_{45}$ | 2e-07 | $k_{87}$ | 0.058 |
| $k_{4}$ | 0.1 | $k_{46}$ | 0.005 | $k_{88}$ | 0.058 |
| $k_{5}$ | 0.05 | $k_{47}$ | 0.01 | $k_{89}$ | 0.00025 |
| $k_{6}$ | 0.02 | $k_{48}$ | 400 | $k_{90}$ | 0.5 |
| $k_{7}$ | 0.02 | $k_{49}$ | 0.001 | $k_{91}$ | 2.9 |
| $k_{8}$ | 0.04 | $k_{50}$ | 0.0005 | $k_{92}$ | 0.0143 |
| $k_{9}$ | 0.2 | $k_{51}$ | 0.01 | $k_{93}$ | 0.8 |
| $k_{10}$ | 0.005 | $k_{52}$ | 0.0005 | $k_{94}$ | 0.00011 |
| $k_{11}$ | 0.003 | $k_{53}$ | 0.01 | $k_{95}$ | 0.033 |
| $k_{12}$ | 0.008 | $k_{54}$ | 0.55 | $k_{96}$ | 16 |
| $k_{13}$ | 0.8 | $k_{55}$ | 0.0015 | $k_{97}$ | 0.033 |
| $k_{14}$ | 0.4 | $k_{56}$ | 0.0045 | $k_{98}$ | 0.00011 |
| $k_{15}$ | 0.005 | $k_{57}$ | 0.01 | $k_{99}$ | 6.7 |
| $k_{16}$ | 0.5 | $k_{58}$ | 0.55 | $k_{100}$ | 0.3 |
| $k_{17}$ | 0.001 | $k_{59}$ | 0.01 | $k_{101}$ | 0.27 |
| $k_{18}$ | 0.2 | $k_{60}$ | 0.0214 | $k_{102}$ | 0.005 |
| $k_{19}$ | 0.02 | $k_{61}$ | 0.03 | $k_{103}$ | 0.5 |
| $k_{20}$ | 0.1 | $k_{62}$ | 0.064 | $k_{104}$ | 0.014 |
| $k_{21}$ | 0.3 | $k_{63}$ | 0.015 | $k_{105}$ | 0.6 |
| $k_{22}$ | 0.0009 | $k_{64}$ | 1.3 | $k_{106}$ | 1 |
| $k_{23}$ | 0.3 | $k_{65}$ | 0.023 | $k_{107}$ | 1 |
| $k_{24}$ | 0.0009 | $k_{66}$ | 0.00022 | $k_{108}$ | 8 |

| Param | Value | Param | Value | Param | Value |
| --- | ---: | --- | ---: | --- | ---: |
| $k_{25}$ | 0.1 | $k_{67}$ | 0.5 | $k_{109}$ | 0.8 |
| $k_{26}$ | 0.000245 | $k_{68}$ | 0.0001 | $k_{110}$ | 12 |
| $k_{27}$ | 0.003 | $k_{69}$ | 0.001 | $k_{111}$ | 100 |
| $k_{28}$ | 2e-07 | $k_{70}$ | 0.0053 | $k_{112}$ | 1000 |
| $k_{29}$ | 0.2 | $k_{71}$ | 0.03 | $k_{113}$ | 0 |
| $k_{30}$ | 0.05 | $k_{72}$ | 0.0429 | $k_{114}$ | 85 |
| $k_{31}$ | 0.02 | $k_{73}$ | 0.3 | $k_{115}$ | 34 |
| $k_{32}$ | 0.1 | $k_{74}$ | 0.021 | $k_{116}$ | 50 |
| $k_{33}$ | 0.001 | $k_{75}$ | 0.0079 | $k_{117}$ | 60 |
| $k_{34}$ | 0.2 | $k_{76}$ | 0.4 | $k_{118}$ | 19000 |
| $k_{35}$ | 0.005 | $k_{77}$ | 1 | $k_{119}$ | 67 |
| $k_{36}$ | 1.7 | $k_{78}$ | 1 | $k_{120}$ | 67 |
| $k_{37}$ | 340 | $k_{79}$ | 0.0007 | $k_{121}$ | 41667 |
| $k_{38}$ | 6 | $k_{80}$ | 0.0717 | $k_{122}$ | 67 |
| $k_{39}$ | 0.06 | $k_{81}$ | 0.2 | $k_{123}$ | 35000 |
| $k_{40}$ | 0.5 | $k_{82}$ | 0.011 | $k_{124}$ | 16667 |
| $k_{41}$ | 0.005 | $k_{83}$ | 0.001833 | | |
| $k_{42}$ | 0.001 | $k_{84}$ | 3.5 | | |

$$\dot{x}_1 = 0$$

$$\dot{x}_2 = (k_{106}\, k_2\, k_{108}\, k_1 - k_{106}\, k_3\, x_2 + k_{106}\, (k_7\, x_3 - k_6\, x_2\, x_4))/k_{106}$$

$$\dot{x}_3 = (-k_{106}\, (k_7\, x_3 - k_6\, x_2\, x_4) - 2\, k_{106}\, k_8\, x_3^2 + 2\, k_{106}\, k_9\, x_5)/k_{106}$$

$$\dot{x}_4 = (k_{106}\, (k_7\, x_3 - k_6\, x_2\, x_4) + k_{106}\, (k_4\, k_{109}\, x_{60} - k_5\, x_4))/k_{106}$$

$$\dot{x}_5 = (k_{106}\, k_8\, x_3^2 - k_{106}\, k_9\, x_5 - k_{106}\, k_{10}\, x_5 + k_{106}\, k_{11}\, x_7 + k_{106}\, k_{11}\, x_{25})/k_{106}$$

$$\begin{aligned}
\dot{x}_6 = (&k_{106}\, k_{10}\, x_5 - k_{106}\, (k_{12}\, x_6\, x_9 - k_{13}\, x_{10}) + k_{106}\, k_{14}\, x_{10} - k_{106}\, (k_{15}\, x_6\, x_{11} - k_{16}\, x_{12}) - k_{106}\, (k_{17}\, x_6\, x_8 - k_{18}\, x_7) \\
&- k_{106}\, (k_{19}\, x_{13}\, x_6 - k_{20}\, x_{14}) + k_{106}\, (k_{21}\, x_{15} - k_{22}\, x_6\, x_{16}) + k_{106}\, (k_{23}\, x_{17} - k_{24}\, x_{18}\, x_6) + k_{106}\, (k_{25}\, x_{19} - k_{26}\, x_{20}\, x_6))/k_{106}
\end{aligned}$$

$$\dot{x}_7 = (-k_{106}\, k_{11}\, x_7 + k_{106}\, (k_{17}\, x_6\, x_8 - k_{18}\, x_7) - k_{106}\, (k_{38}\, x_7 - k_{39}\, x_{15}))/k_{106}$$

$$\dot{x}_8 = (k_{106}\, k_{11}\, x_7 - k_{106}\, (k_{17}\, x_6\, x_8 - k_{18}\, x_7) + k_{106}\, k_{11}\, x_{25} - k_{106}\, (k_{17}\, x_8\, x_{55} - k_{18}\, x_{25}) + k_{106}\, k_{36}\, x_{16}/(k_{37} + x_{16}))/k_{106}$$

$$\begin{aligned}
\dot{x}_9 = (&-k_{106}\, (k_{12}\, x_6\, x_9 - k_{13}\, x_{10}) + k_{106}\, k_{27}\, x_{21} - k_{106}\, (k_{28}\, x_9\, x_{11} - k_{29}\, x_{23}) + k_{107}\, k_{30}\, x_{24} - k_{106}\, (k_{12}\, x_9\, x_{14} - k_{13}\, x_{55}) \\
&+ k_{106}\, k_{11}\, x_{25})/k_{106}
\end{aligned}$$

$$\dot{x}_{10} = (k_{106}\, (k_{12}\, x_6\, x_9 - k_{13}\, x_{10}) - k_{106}\, k_{14}\, x_{10})/k_{106}$$

$$\begin{aligned}
\dot{x}_{11} = (&k_{106}\, k_{14}\, x_{10} - k_{106}\, (k_{15}\, x_6\, x_{11} - k_{16}\, x_{12}) - k_{106}\, (k_{28}\, x_9\, x_{11} - k_{29}\, x_{23}) - k_{106}\, (2\, k_{31}\, x_{11}^2 - 2\, k_{32}\, x_{26}) \\
&- k_{106}\, (k_{33}\, x_{11}\, x_{22} - k_{34}\, x_{21}))/k_{106}
\end{aligned}$$

$$\dot{x}_{12} = k_{106}\, (k_{15}\, x_6\, x_{11} - k_{16}\, x_{12})/k_{106}$$

$$\dot{x}_{13} = (-k_{106}\, (k_{19}\, x_{13}\, x_6 - k_{20}\, x_{14}) + k_{106}\, k_{11}\, x_{25} + k_{107}\, k_{51}\, x_{61} - k_{106}\, k_{52}\, x_{13} + k_{106}\, k_{52}\, x_{25})/k_{106}$$

$$\dot{x}_{14} = (k_{106}\, (k_{19}\, x_{13}\, x_6 - k_{20}\, x_{14}) - k_{106}\, (k_{12}\, x_9\, x_{14} - k_{13}\, x_{55}))/k_{106}$$

$$\dot{x}_{15} = (-k_{106}\, (k_{21}\, x_{15} - k_{22}\, x_6\, x_{16}) + k_{106}\, (k_{38}\, x_7 - k_{39}\, x_{15}) - k_{106}\, (k_{57}\, x_{15}\, x_{33} - k_{58}\, x_{17}) - k_{106}\, (k_{71}\, k_{66}\, x_{15} - k_{72}\, x_{19}))/k_{106}$$

$$\dot{x}_{16} = (k_{106}\, (k_{21}\, x_{15} - k_{22}\, x_6\, x_{16}) - k_{106}\, k_{36}\, x_{16}/(k_{37} + x_{16}) - k_{106}\, (k_{53}\, x_{33}\, x_{16} - k_{54}\, x_{18}) + k_{106}\, (k_{73}\, x_{20} - k_{74}\, k_{66}\, x_{16}))/k_{106}$$

$$\dot{x}_{17} = (-k_{106}\, (k_{23}\, x_{17} - k_{24}\, x_{18}\, x_6) + k_{106}\, (k_{57}\, x_{15}\, x_{33} - k_{58}\, x_{17}) - k_{106}\, (k_{59}\, k_{53}\, x_{17} - k_{60}\, x_{19}))/k_{106}$$

$$\dot{x}_{18} = (k_{106}\, (k_{23}\, x_{17} - k_{24}\, x_{18}\, x_6) + k_{106}\, (k_{53}\, x_{33}\, x_{16} - k_{54}\, x_{18}) - k_{106}\, (k_{61}\, k_{53}\, x_{18} - k_{62}\, x_{20}))/k_{106}$$

$$\begin{aligned}
\dot{x}_{19} = (&-k_{106}\, (k_{25}\, x_{19} - k_{26}\, x_{20}\, x_6) + k_{106}\, (k_{59}\, k_{53}\, x_{17} - k_{60}\, x_{19}) - k_{106}\, (k_{63}\, x_{34}\, x_{19} - k_{64}\, x_{35}) + k_{106}\, (k_{65}\, x_{57} - k_{66}\, x_{34}\, x_{19}) \\
&+ k_{106}\, (k_{67}\, x_{35} - k_{68}\, x_{36}\, x_{19}) + k_{106}\, (k_{71}\, k_{66}\, x_{15} - k_{72}\, x_{19}) - k_{106}\, (k_{75}\, x_{62}\, x_{19} - k_{76}\, x_{57}))/k_{106}
\end{aligned}$$

$$\dot{x}_{20} = (k_{106}\,(k_{25}\,x_{19} - k_{26}\,x_{20}\,x_{6}) + k_{106}\,(k_{61}\,k_{53}\,x_{18} - k_{62}\,x_{20}) - k_{106}\,(k_{73}\,x_{20} - k_{74}\,k_{66}\,x_{16}))/k_{106}$$

$$\dot{x}_{21} = (-k_{106}\,k_{27}\,x_{21} + k_{106}\,(k_{33}\,x_{11}\,x_{22} - k_{34}\,x_{21}))/k_{106}$$

$$\dot{x}_{22} = (k_{106}\,k_{27}\,x_{21} - k_{106}\,(k_{33}\,x_{11}\,x_{22} - k_{34}\,x_{21}) - k_{106}\,(k_{33}\,x_{26}\,x_{22} - k_{34}\,x_{65}) + k_{106}\,k_{27}\,x_{65})/k_{106}$$

$$\dot{x}_{23} = (k_{106}\,(k_{28}\,x_{9}\,x_{11} - k_{29}\,x_{23}) + k_{106}\,k_{27}\,x_{65})/k_{106}$$

$$\dot{x}_{24} = (-k_{107}\,k_{30}\,x_{24} + k_{107}\,(k_{29}\,x_{31} - k_{28}\,x_{28}\,x_{24}) + k_{107}\,k_{46}\,x_{54})/k_{107}$$

$$\dot{x}_{25} = (-k_{106}\,k_{11}\,x_{25} + k_{106}\,(k_{17}\,x_{8}\,x_{55} - k_{18}\,x_{25}) - k_{106}\,k_{52}\,x_{25})/k_{106}$$

$$\dot{x}_{26} = (0.5\,k_{106}\,(2\,k_{31}\,x_{11}^{2} - 2\,k_{32}\,x_{26}) - k_{106}\,(k_{33}\,x_{26}\,x_{22} - k_{34}\,x_{65}) - k_{106}\,k_{35}\,x_{26})/k_{106}$$

$$\dot{x}_{27} = (k_{106}\,k_{35}\,x_{26} - k_{107}\,(k_{32}\,x_{27} - k_{31}\,x_{28}^{2}) - k_{107}\,(k_{42}\,x_{29}\,x_{27} - k_{43}\,x_{30}))/k_{107}$$

$$\dot{x}_{28} = (2\,k_{107}\,(k_{32}\,x_{27} - k_{31}\,x_{28}^{2}) - k_{107}\,(k_{42}\,x_{29}\,x_{28} - k_{43}\,x_{54}) + k_{107}\,(k_{29}\,x_{31} - k_{28}\,x_{28}\,x_{24}))/k_{107}$$

$$\dot{x}_{29} = (-k_{107}\,(k_{42}\,x_{29}\,x_{27} - k_{43}\,x_{30}) - k_{107}\,(k_{42}\,x_{29}\,x_{28} - k_{43}\,x_{54}) + k_{107}\,k_{46}\,x_{54} + k_{107}\,k_{46}\,x_{30})/k_{107}$$

$$\dot{x}_{30} = (k_{107}\,(k_{42}\,x_{29}\,x_{27} - k_{43}\,x_{30}) - k_{107}\,k_{46}\,x_{30})/k_{107}$$

$$\dot{x}_{31} = (-k_{107}\,(k_{29}\,x_{31} - k_{28}\,x_{28}\,x_{24}) + k_{107}\,k_{46}\,x_{30})/k_{107}$$

$$\dot{x}_{32} = (k_{107}\,k_{47}\,x_{27}/(k_{48} + x_{27}) - k_{107}\,k_{49}\,x_{32})/k_{107}$$

$$\dot{x}_{33} = (-k_{106}\,(k_{53}\,x_{33}\,x_{16} - k_{54}\,x_{18}) + k_{106}\,(k_{55}\,k_{66} - k_{56}\,x_{33}\,k_{53}) - k_{106}\,(k_{57}\,x_{15}\,x_{33} - k_{58}\,x_{17}))/k_{106}$$

$$\dot{x}_{34} = (-k_{106}\,(k_{63}\,x_{34}\,x_{19} - k_{64}\,x_{35}) + k_{106}\,(k_{65}\,x_{57} - k_{66}\,x_{34}\,x_{19}))/k_{106}$$

$$\dot{x}_{35} = (k_{106}\,(k_{63}\,x_{34}\,x_{19} - k_{64}\,x_{35}) - k_{106}\,(k_{67}\,x_{35} - k_{68}\,x_{36}\,x_{19}))/k_{106}$$

$$\dot{x}_{36} = (k_{106}\,(k_{67}\,x_{35} - k_{68}\,x_{36}\,x_{19}) - k_{106}\,(k_{69}\,x_{36}\,x_{37} - k_{70}\,x_{38}))/k_{106}$$

$$\dot{x}_{37} = (-k_{106}\,(k_{69}\,x_{36}\,x_{37} - k_{70}\,x_{38}) + k_{106}\,k_{77}\,x_{39})/k_{106}$$

$$\dot{x}_{38} = (k_{106}\,(k_{69}\,x_{36}\,x_{37} - k_{70}\,x_{38}) - k_{106}\,(k_{78}\,x_{38} - k_{79}\,x_{62}\,x_{40}))/k_{106}$$

$$\dot{x}_{39} = (-k_{106}\,k_{77}\,x_{39} + k_{106}\,(k_{80}\,x_{41}\,x_{40} - k_{81}\,x_{39}))/k_{106}$$

$$\begin{aligned}\dot{x}_{40} = (k_{106}\,(k_{78}\,x_{38} - k_{79}\,x_{62}\,x_{40}) - k_{106}\,(k_{80}\,x_{41}\,x_{40} - k_{81}\,x_{39}) - k_{106}\,(k_{82}\,x_{40}\,x_{42} - k_{83}\,x_{43}) + k_{106}\,k_{84}\,x_{43} \\ - k_{106}\,(k_{85}\,x_{44}\,x_{40} - k_{86}\,x_{56}) + k_{106}\,k_{91}\,x_{56})/k_{106}\end{aligned}$$

$$\dot{x}_{41} = (k_{106}\,k_{77}\,x_{39} - k_{106}\,(k_{80}\,x_{41}\,x_{40} - k_{81}\,x_{39}))/k_{106}$$

$$\dot{x}_{42} = (-k_{106}\,(k_{82}\,x_{40}\,x_{42} - k_{83}\,x_{43}) + k_{106}\,k_{87}\,x_{45})/k_{106}$$

$$\dot{x}_{43} = (k_{106}\,(k_{82}\,x_{40}\,x_{42} - k_{83}\,x_{43}) - k_{106}\,k_{84}\,x_{43})/k_{106}$$

$$\dot{x}_{44} = (k_{106}\,k_{84}\,x_{43} - k_{106}\,(k_{85}\,x_{44}\,x_{40} - k_{86}\,x_{56}) + k_{106}\,k_{88}\,x_{59} - k_{106}\,(k_{89}\,x_{44}\,x_{46} - k_{90}\,x_{45}))/k_{106}$$

$$\dot{x}_{45} = (-k_{106}\,k_{87}\,x_{45} + k_{106}\,(k_{89}\,x_{44}\,x_{46} - k_{90}\,x_{45}))/k_{106}$$

$$\dot{x}_{46} = (k_{106}\,k_{87}\,x_{45} + k_{106}\,k_{88}\,x_{59} - k_{106}\,(k_{89}\,x_{44}\,x_{46} - k_{90}\,x_{45}) - k_{106}\,(k_{92}\,x_{47}\,x_{46} - k_{93}\,x_{59}))/k_{106}$$

$$\begin{aligned}\dot{x}_{47} = (k_{106}\,k_{91}\,x_{56} - k_{106}\,(k_{92}\,x_{47}\,x_{46} - k_{93}\,x_{59}) - k_{106}\,(k_{94}\,x_{47}\,x_{48} - k_{95}\,x_{49}) + k_{106}\,k_{96}\,x_{49} + k_{106}\,(k_{97}\,x_{64} - k_{98}\,x_{47}\,x_{50}) \\ + k_{106}\,k_{99}\,x_{64})/k_{106}\end{aligned}$$

$$\dot{x}_{48} = (-k_{106}\,(k_{94}\,x_{47}\,x_{48} - k_{95}\,x_{49}) + k_{106}\,k_{100}\,x_{52})/k_{106}$$

$$\dot{x}_{49} = (k_{106}\,(k_{94}\,x_{47}\,x_{48} - k_{95}\,x_{49}) - k_{106}\,k_{96}\,x_{49})/k_{106}$$

$$\dot{x}_{50} = (k_{106}\,k_{96}\,x_{49} + k_{106}\,(k_{97}\,x_{64} - k_{98}\,x_{47}\,x_{50}) + k_{106}\,k_{101}\,x_{68} - k_{106}\,(k_{102}\,x_{50}\,x_{67} - k_{103}\,x_{52}))/k_{106}$$

$$\dot{x}_{51} = (k_{106}\,k_{99}\,x_{64} - k_{106}\,(k_{104}\,x_{51}\,x_{67} - k_{105}\,x_{68}))/k_{106}$$

$$\dot{x}_{52} = (-k_{106}\,k_{100}\,x_{52} + k_{106}\,(k_{102}\,x_{50}\,x_{67} - k_{103}\,x_{52}))/k_{106}$$

$$\dot{x}_{53} = (k_{106}\,(k_{55}\,k_{66} - k_{56}\,x_{33}\,k_{53}) - k_{106}\,(k_{59}\,k_{53}\,x_{17} - k_{60}\,x_{19}) - k_{106}\,(k_{61}\,k_{53}\,x_{18} - k_{62}\,x_{20}))/k_{106}$$

$$\dot{x}_{54} = (k_{107}\,(k_{42}\,x_{29}\,x_{28} - k_{43}\,x_{54}) - k_{107}\,k_{46}\,x_{54})/k_{107}$$

$$\dot{x}_{55} = (k_{106}\,(k_{12}\,x_{9}\,x_{14} - k_{13}\,x_{55}) - k_{106}\,(k_{17}\,x_{8}\,x_{55} - k_{18}\,x_{25}))/k_{106}$$

$$\dot{x}_{56} = (k_{106}\,(k_{85}\,x_{44}\,x_{40} - k_{86}\,x_{56}) - k_{106}\,k_{91}\,x_{56})/k_{106}$$

$$\dot{x}_{57} = (-k_{106}\,(k_{65}\,x_{57} - k_{66}\,x_{34}\,x_{19}) + k_{106}\,(k_{75}\,x_{62}\,x_{19} - k_{76}\,x_{57}))/k_{106}$$

$$\dot{x}_{58} = 0$$

$$\dot{x}_{59} = (-k_{106}\,k_{88}\,x_{59} + k_{106}\,(k_{92}\,x_{47}\,x_{46} - k_{93}\,x_{59}))/k_{106}$$

$$\dot{x}_{60} = -k_{106}\,(k_{4}\,k_{109}\,x_{60} - k_{5}\,x_{4})/k_{106}$$

$$\dot{x}_{61} = (k_{107}\,k_{49}\,x_{32} - k_{107}\,k_{50}\,x_{61})/k_{107}$$

$$\dot{x}_{62} = (-k_{106}\,(k_{75}\,x_{62}\,x_{19} - k_{76}\,x_{57}) + k_{106}\,(k_{78}\,x_{38} - k_{79}\,x_{62}\,x_{40}))/k_{106}$$

$$\dot{x}_{63} = k_{106}\,k_{52}\,x_{25}/k_{106}$$

$$\dot{x}_{64} = (-k_{106}\,(k_{97}\,x_{64} - k_{98}\,x_{47}\,x_{50}) - k_{106}\,k_{99}\,x_{64})/k_{106}$$

$$\dot{x}_{65} = (k_{106}\,(k_{33}\,x_{26}\,x_{22} - k_{34}\,x_{65}) - k_{106}\,k_{27}\,x_{65})/k_{106}$$

$$\dot{x}_{66} = (-k_{106}\,(k_{55}\,k_{66} - k_{56}\,x_{33}\,k_{53}) - k_{106}\,(k_{71}\,k_{66}\,x_{15} - k_{72}\,x_{19}) + k_{106}\,(k_{73}\,x_{20} - k_{74}\,k_{66}\,x_{16}))/k_{106}$$

$$\dot{x}_{67} = (k_{106}\,k_{100}\,x_{52} + k_{106}\,k_{101}\,x_{68} - k_{106}\,(k_{102}\,x_{50}\,x_{67} - k_{103}\,x_{52}) - k_{106}\,(k_{104}\,x_{51}\,x_{67} - k_{105}\,x_{68}))/k_{106}$$

$$\dot{x}_{68} = (-k_{106}\,k_{101}\,x_{68} + k_{106}\,(k_{104}\,x_{51}\,x_{67} - k_{105}\,x_{68}))/k_{106}$$

### S2 EGFR Signaling

Source model: Ung *et al.* (2008) [2]. 194 state variables, 351 kinetic parameters. Translated from the SageMath reference sketch; $k_1 = 1$ is a trivial compartment scaling.

The state vector is $x = (x_1, \ldots, x_{194})$; species names are listed in Table S3 and the default kinetic parameters in Table S4. The system of ordinary differential equations is given below.

Table S3: State variables of the EGFR Signaling model.

| $i$ | Species | $i$ | Species |
|---|---|---|---|
| $x_1$ | species_0 | $x_{98}$ | species_97 |
| $x_2$ | species_1 | $x_{99}$ | species_98 |
| $x_3$ | species_2 | $x_{100}$ | species_99 |
| $x_4$ | species_3 | $x_{101}$ | species_100 |
| $x_5$ | species_4 | $x_{102}$ | species_101 |
| $x_6$ | species_5 | $x_{103}$ | species_102 |
| $x_7$ | species_6 | $x_{104}$ | species_103 |
| $x_8$ | species_7 | $x_{105}$ | species_104 |
| $x_9$ | species_8 | $x_{106}$ | species_105 |
| $x_{10}$ | species_9 | $x_{107}$ | species_106 |
| $x_{11}$ | species_10 | $x_{108}$ | species_107 |
| $x_{12}$ | species_11 | $x_{109}$ | species_108 |
| $x_{13}$ | species_12 | $x_{110}$ | species_109 |
| $x_{14}$ | species_13 | $x_{111}$ | species_110 |
| $x_{15}$ | species_14 | $x_{112}$ | species_111 |
| $x_{16}$ | species_15 | $x_{113}$ | species_112 |
| $x_{17}$ | species_16 | $x_{114}$ | species_113 |
| $x_{18}$ | species_17 | $x_{115}$ | species_114 |
| $x_{19}$ | species_18 | $x_{116}$ | species_115 |
| $x_{20}$ | species_19 | $x_{117}$ | species_116 |
| $x_{21}$ | species_20 | $x_{118}$ | species_117 |
| $x_{22}$ | species_21 | $x_{119}$ | species_118 |
| $x_{23}$ | species_22 | $x_{120}$ | species_119 |
| $x_{24}$ | species_23 | $x_{121}$ | species_120 |
| $x_{25}$ | species_24 | $x_{122}$ | species_121 |
| $x_{26}$ | species_25 | $x_{123}$ | species_122 |
| $x_{27}$ | species_26 | $x_{124}$ | species_123 |
| $x_{28}$ | species_27 | $x_{125}$ | species_124 |
| $x_{29}$ | species_28 | $x_{126}$ | species_125 |
| $x_{30}$ | species_29 | $x_{127}$ | species_126 |
| $x_{31}$ | species_30 | $x_{128}$ | species_127 |
| $x_{32}$ | species_31 | $x_{129}$ | species_128 |
| $x_{33}$ | species_32 | $x_{130}$ | species_129 |
| $x_{34}$ | species_33 | $x_{131}$ | species_130 |
| $x_{35}$ | species_34 | $x_{132}$ | species_131 |
| $x_{36}$ | species_35 | $x_{133}$ | species_132 |
| $x_{37}$ | species_36 | $x_{134}$ | species_133 |
| $x_{38}$ | species_37 | $x_{135}$ | species_134 |
| $x_{39}$ | species_38 | $x_{136}$ | species_135 |
| $x_{40}$ | species_39 | $x_{137}$ | species_136 |
| $x_{41}$ | species_40 | $x_{138}$ | species_137 |
| $x_{42}$ | species_41 | $x_{139}$ | species_138 |
| $x_{43}$ | species_42 | $x_{140}$ | species_139 |
| $x_{44}$ | species_43 | $x_{141}$ | species_140 |
| $x_{45}$ | species_44 | $x_{142}$ | species_141 |
| $x_{46}$ | species_45 | $x_{143}$ | species_142 |
| $x_{47}$ | species_46 | $x_{144}$ | species_143 |
| $x_{48}$ | species_47 | $x_{145}$ | species_144 |
| $x_{49}$ | species_48 | $x_{146}$ | species_145 |
| $x_{50}$ | species_49 | $x_{147}$ | species_146 |
| $x_{51}$ | species_50 | $x_{148}$ | species_147 |
| $x_{52}$ | species_51 | $x_{149}$ | species_148 |
| $x_{53}$ | species_52 | $x_{150}$ | species_149 |
| $x_{54}$ | species_53 | $x_{151}$ | species_150 |
| $x_{55}$ | species_54 | $x_{152}$ | species_151 |
| $x_{56}$ | species_55 | $x_{153}$ | species_152 |
| $x_{57}$ | species_56 | $x_{154}$ | species_153 |
| $x_{58}$ | species_57 | $x_{155}$ | species_154 |
| $x_{59}$ | species_58 | $x_{156}$ | species_155 |
| $x_{60}$ | species_59 | $x_{157}$ | species_156 |
| $x_{61}$ | species_60 | $x_{158}$ | species_157 |
| $x_{62}$ | species_61 | $x_{159}$ | species_158 |
| $x_{63}$ | species_62 | $x_{160}$ | species_159 |
| $x_{64}$ | species_63 | $x_{161}$ | species_160 |
| $x_{65}$ | species_64 | $x_{162}$ | species_161 |
| $x_{66}$ | species_65 | $x_{163}$ | species_162 |

| $i$ | Species | $i$ | Species |
|---:|:---|---:|:---|
| $x_{67}$ | species_66 | $x_{164}$ | species_163 |
| $x_{68}$ | species_67 | $x_{165}$ | species_164 |
| $x_{69}$ | species_68 | $x_{166}$ | species_165 |
| $x_{70}$ | species_69 | $x_{167}$ | species_166 |
| $x_{71}$ | species_70 | $x_{168}$ | species_167 |
| $x_{72}$ | species_71 | $x_{169}$ | species_168 |
| $x_{73}$ | species_72 | $x_{170}$ | species_169 |
| $x_{74}$ | species_73 | $x_{171}$ | species_170 |
| $x_{75}$ | species_74 | $x_{172}$ | species_171 |
| $x_{76}$ | species_75 | $x_{173}$ | species_172 |
| $x_{77}$ | species_76 | $x_{174}$ | species_173 |
| $x_{78}$ | species_77 | $x_{175}$ | species_174 |
| $x_{79}$ | species_78 | $x_{176}$ | species_175 |
| $x_{80}$ | species_79 | $x_{177}$ | species_176 |
| $x_{81}$ | species_80 | $x_{178}$ | species_177 |
| $x_{82}$ | species_81 | $x_{179}$ | species_178 |
| $x_{83}$ | species_82 | $x_{180}$ | species_179 |
| $x_{84}$ | species_83 | $x_{181}$ | species_180 |
| $x_{85}$ | species_84 | $x_{182}$ | species_181 |
| $x_{86}$ | species_85 | $x_{183}$ | species_182 |
| $x_{87}$ | species_86 | $x_{184}$ | species_183 |
| $x_{88}$ | species_87 | $x_{185}$ | species_184 |
| $x_{89}$ | species_88 | $x_{186}$ | species_185 |
| $x_{90}$ | species_89 | $x_{187}$ | species_186 |
| $x_{91}$ | species_90 | $x_{188}$ | species_187 |
| $x_{92}$ | species_91 | $x_{189}$ | species_188 |
| $x_{93}$ | species_92 | $x_{190}$ | species_189 |
| $x_{94}$ | species_93 | $x_{191}$ | species_190 |
| $x_{95}$ | species_94 | $x_{192}$ | species_191 |
| $x_{96}$ | species_95 | $x_{193}$ | species_192 |
| $x_{97}$ | species_96 | $x_{194}$ | species_193 |

Table S4: Default kinetic parameters of the EGFR Signaling model (values as implemented).

| Param | Value | Param | Value | Param | Value |
|:---|---:|:---|---:|:---|---:|
| $k_{1}$ | 1 | $k_{118}$ | 2.845 | $k_{235}$ | 5 |
| $k_{2}$ | 100 | $k_{119}$ | 0.96 | $k_{236}$ | 1.67 |
| $k_{3}$ | 0.0038 | $k_{120}$ | 1.205 | $k_{237}$ | 1.693 |
| $k_{4}$ | 10 | $k_{121}$ | 20.29 | $k_{238}$ | 1.693 |
| $k_{5}$ | 0.02 | $k_{122}$ | 0.18 | $k_{239}$ | 1.67 |
| $k_{6}$ | 2.014 | $k_{123}$ | 20.29 | $k_{240}$ | 5 |
| $k_{7}$ | 3.14 | $k_{124}$ | 0.18 | $k_{241}$ | 1.667 |
| $k_{8}$ | 0.2 | $k_{125}$ | 4.98 | $k_{242}$ | 0.5 |
| $k_{9}$ | 0.2661 | $k_{126}$ | 0.262 | $k_{243}$ | 5 |
| $k_{10}$ | 90 | $k_{127}$ | 0.1 | $k_{244}$ | 1.67 |
| $k_{11}$ | 0.6 | $k_{128}$ | 0.01 | $k_{245}$ | 1.693 |
| $k_{12}$ | 0.5838 | $k_{129}$ | 2.854 | $k_{246}$ | 1.693 |
| $k_{13}$ | 4.481 | $k_{130}$ | 0.96 | $k_{247}$ | 1.67 |
| $k_{14}$ | 0.3 | $k_{131}$ | 7.76 | $k_{248}$ | 5 |
| $k_{15}$ | 3.114 | $k_{132}$ | 10 | $k_{249}$ | 5 |
| $k_{16}$ | 0.2 | $k_{133}$ | 1 | $k_{250}$ | 1.67 |
| $k_{17}$ | 0.2661 | $k_{134}$ | 10 | $k_{251}$ | 0.1002 |
| $k_{18}$ | 3 | $k_{135}$ | 1 | $k_{252}$ | 0.1002 |
| $k_{19}$ | 0.1 | $k_{136}$ | 2.661 | $k_{253}$ | 1.67 |
| $k_{20}$ | 10 | $k_{137}$ | 2.661 | $k_{254}$ | 5 |
| $k_{21}$ | 0.0214 | $k_{138}$ | 3.114 | $k_{255}$ | 1.67 |
| $k_{22}$ | 0.1 | $k_{139}$ | 0.2 | $k_{256}$ | 0.1002 |
| $k_{23}$ | 0.0015 | $k_{140}$ | 2.661 | $k_{257}$ | 0.1002 |
| $k_{24}$ | 10 | $k_{141}$ | 3.114 | $k_{258}$ | 1.67 |
| $k_{25}$ | 0.045 | $k_{142}$ | 0.2 | $k_{259}$ | 1.667 |
| $k_{26}$ | 202.9 | $k_{143}$ | 2.661 | $k_{260}$ | 0.5 |
| $k_{27}$ | 0.18 | $k_{144}$ | 3.114 | $k_{261}$ | 5 |
| $k_{28}$ | 0.1434 | $k_{145}$ | 0.2 | $k_{262}$ | 1.67 |
| $k_{29}$ | 3 | $k_{146}$ | 2.661 | $k_{263}$ | 1.693 |
| $k_{30}$ | 0.05 | $k_{147}$ | 3.114 | $k_{264}$ | 1.693 |
| $k_{31}$ | 10 | $k_{148}$ | 0.2 | $k_{265}$ | 1.67 |
| $k_{32}$ | 0.06 | $k_{149}$ | 2.661 | $k_{266}$ | 5 |
| $k_{33}$ | 2.734 | $k_{150}$ | 3.114 | $k_{267}$ | 1.667 |
| $k_{34}$ | 0.025 | $k_{151}$ | 0.2 | $k_{268}$ | 0.5 |
| $k_{35}$ | 202.9 | $k_{152}$ | 2.661 | $k_{269}$ | 5 |
| $k_{36}$ | 0.18 | $k_{153}$ | 40 | $k_{270}$ | 1.67 |
| $k_{37}$ | 0.1434 | $k_{154}$ | 0.9356 | $k_{271}$ | 1.693 |
| $k_{38}$ | 1.754 | $k_{155}$ | 10 | $k_{272}$ | 1.693 |

| Param | Value | Param | Value | Param | Value |
|---|---:|---|---:|---|---:|
| $k_{39}$ | 0.05 | $k_{156}$ | 0.1298 | $k_{273}$ | 1.67 |
| $k_{40}$ | 0.7624 | $k_{157}$ | 40 | $k_{274}$ | 5 |
| $k_{41}$ | 4 | $k_{158}$ | 0.9356 | $k_{275}$ | 16.67 |
| $k_{42}$ | 0.01833 | $k_{159}$ | 10 | $k_{276}$ | 0.05 |
| $k_{43}$ | 3.5 | $k_{160}$ | 2.845 | $k_{277}$ | 16.67 |
| $k_{44}$ | 4 | $k_{161}$ | 0.96 | $k_{278}$ | 0.05 |
| $k_{45}$ | 0.01833 | $k_{162}$ | 1.205 | $k_{279}$ | 16.67 |
| $k_{46}$ | 2.9 | $k_{163}$ | 1.754 | $k_{280}$ | 0.05 |
| $k_{47}$ | 3 | $k_{164}$ | 0.5 | $k_{281}$ | 16.67 |
| $k_{48}$ | 0.033 | $k_{165}$ | 7.624 | $k_{282}$ | 0.05 |
| $k_{49}$ | 16 | $k_{166}$ | 40 | $k_{283}$ | 5 |
| $k_{50}$ | 3 | $k_{167}$ | 0.9356 | $k_{284}$ | 1.67 |
| $k_{51}$ | 0.033 | $k_{168}$ | 40 | $k_{285}$ | 0.1002 |
| $k_{52}$ | 5.7 | $k_{169}$ | 0.001 | $k_{286}$ | 0.1002 |
| $k_{53}$ | 71.7 | $k_{170}$ | 0.0003302 | $k_{287}$ | 1.67 |
| $k_{54}$ | 0.2 | $k_{171}$ | 1 | $k_{288}$ | 5 |
| $k_{55}$ | 1 | $k_{172}$ | 1 | $k_{289}$ | 1.67 |
| $k_{56}$ | 14.3 | $k_{173}$ | 0.01 | $k_{290}$ | 0.1002 |
| $k_{57}$ | 0.8 | $k_{174}$ | 0.1 | $k_{291}$ | 0.1002 |
| $k_{58}$ | 0.058 | $k_{175}$ | 1.2987 | $k_{292}$ | 1.67 |
| $k_{59}$ | 0.25 | $k_{176}$ | 0.5 | $k_{293}$ | 5 |
| $k_{60}$ | 0.5 | $k_{177}$ | 0.005 | $k_{294}$ | 1.67 |
| $k_{61}$ | 0.058 | $k_{178}$ | 0.5 | $k_{295}$ | 0.1002 |
| $k_{62}$ | 7 | $k_{179}$ | 0.005 | $k_{296}$ | 0.1002 |
| $k_{63}$ | 0.6 | $k_{180}$ | 5 | $k_{297}$ | 1.67 |
| $k_{64}$ | 0.27 | $k_{181}$ | 0.01 | $k_{298}$ | 5 |
| $k_{65}$ | 5 | $k_{182}$ | 5 | $k_{299}$ | 1.67 |
| $k_{66}$ | 0.5 | $k_{183}$ | 0.01 | $k_{300}$ | 0.1002 |
| $k_{67}$ | 0.3 | $k_{184}$ | 0.001 | $k_{301}$ | 0.1002 |
| $k_{68}$ | 1.667e-05 | $k_{185}$ | 0.001 | $k_{302}$ | 1.67 |
| $k_{69}$ | 2.854 | $k_{186}$ | 0.005 | $k_{303}$ | 1.667 |
| $k_{70}$ | 0.96 | $k_{187}$ | 1.1 | $k_{304}$ | 0.5 |
| $k_{71}$ | 7.6 | $k_{188}$ | 0.033 | $k_{305}$ | 1.205 |
| $k_{72}$ | 8.898 | $k_{189}$ | 16 | $k_{306}$ | 1.667 |
| $k_{73}$ | 0.1 | $k_{190}$ | 10 | $k_{307}$ | 0.5 |
| $k_{74}$ | 0.426 | $k_{191}$ | 0.005 | $k_{308}$ | 1.205 |
| $k_{75}$ | 8.898 | $k_{192}$ | 129.8 | $k_{309}$ | 1.667 |
| $k_{76}$ | 0.1 | $k_{193}$ | 1.754 | $k_{310}$ | 0.5 |
| $k_{77}$ | 0.426 | $k_{194}$ | 0.05 | $k_{311}$ | 1.205 |
| $k_{78}$ | 0.002 | $k_{195}$ | 0.07624 | $k_{312}$ | 1.667 |
| $k_{79}$ | 14 | $k_{196}$ | 8.898 | $k_{313}$ | 0.5 |
| $k_{80}$ | 0.1743 | $k_{197}$ | 1 | $k_{314}$ | 1.205 |
| $k_{81}$ | 33.72 | $k_{198}$ | 0.426 | $k_{315}$ | 1.0442 |
| $k_{82}$ | 1 | $k_{199}$ | 3 | $k_{316}$ | 0.0081967 |
| $k_{83}$ | 0.038 | $k_{200}$ | 0.05 | $k_{317}$ | 3001.34 |
| $k_{84}$ | 0.595 | $k_{201}$ | 3 | $k_{318}$ | 3000.3 |
| $k_{85}$ | 25 | $k_{202}$ | 0.1 | $k_{319}$ | 0.1 |
| $k_{86}$ | 3.5 | $k_{203}$ | 3 | $k_{320}$ | 1 |
| $k_{87}$ | 25 | $k_{204}$ | 0.5 | $k_{321}$ | 1 |
| $k_{88}$ | 3 | $k_{205}$ | 5 | $k_{322}$ | 0.3 |
| $k_{89}$ | 1 | $k_{206}$ | 1.67 | $k_{323}$ | 0.15 |
| $k_{90}$ | 3 | $k_{207}$ | 1.693 | $k_{324}$ | 0.5 |
| $k_{91}$ | 1 | $k_{208}$ | 1.693 | $k_{325}$ | 0.68 |
| $k_{92}$ | 3 | $k_{209}$ | 1.67 | $k_{326}$ | 0.4 |
| $k_{93}$ | 0.001 | $k_{210}$ | 5 | $k_{327}$ | 0.5 |
| $k_{94}$ | 10 | $k_{211}$ | 5 | $k_{328}$ | 0.02 |
| $k_{95}$ | 1 | $k_{212}$ | 1.67 | $k_{329}$ | 0.002 |
| $k_{96}$ | 0.9 | $k_{213}$ | 1.693 | $k_{330}$ | 0.1 |
| $k_{97}$ | 0.001 | $k_{214}$ | 1.693 | $k_{331}$ | 0.01 |
| $k_{98}$ | 3 | $k_{215}$ | 1.67 | $k_{332}$ | 0.2 |
| $k_{99}$ | 0.5 | $k_{216}$ | 5 | $k_{333}$ | 1 |
| $k_{100}$ | 3 | $k_{217}$ | 1.667 | $k_{334}$ | 0.1 |
| $k_{101}$ | 0.001 | $k_{218}$ | 0.5 | $k_{335}$ | 0.1 |
| $k_{102}$ | 1.1 | $k_{219}$ | 5 | $k_{336}$ | 0.1 |
| $k_{103}$ | 0.033 | $k_{220}$ | 1.67 | $k_{337}$ | 0.68 |
| $k_{104}$ | 16 | $k_{221}$ | 1.693 | $k_{338}$ | 0.1 |
| $k_{105}$ | 5 | $k_{222}$ | 1.693 | $k_{339}$ | 0.1 |
| $k_{106}$ | 0.5 | $k_{223}$ | 1.67 | $k_{340}$ | 0.2 |
| $k_{107}$ | 5 | $k_{224}$ | 5 | $k_{341}$ | 0.1 |
| $k_{108}$ | 0.1298 | $k_{225}$ | 1.667 | $k_{342}$ | 0.1 |
| $k_{109}$ | 17 | $k_{226}$ | 0.5 | $k_{343}$ | 0.15 |
| $k_{110}$ | 10 | $k_{227}$ | 5 | $k_{344}$ | 0.1 |
| $k_{111}$ | 0.0214 | $k_{228}$ | 1.67 | $k_{345}$ | 0.1 |
| $k_{112}$ | 2.029 | $k_{229}$ | 1.693 | $k_{346}$ | 0.5 |
| $k_{113}$ | 0.18 | $k_{230}$ | 1.693 | $k_{347}$ | 0.518 |
| $k_{114}$ | 0.1434 | $k_{231}$ | 1.67 | $k_{348}$ | 0.8 |

| Param | Value | Param | Value | Param | Value |
|---|---:|---|---:|---|---:|
| $k_{115}$ | 2.845 | $k_{232}$ | 5 | $k_{349}$ | 0.5 |
| $k_{116}$ | 0.96 | $k_{233}$ | 1.667 | $k_{350}$ | 1 |
| $k_{117}$ | 0.262 | $k_{234}$ | 0.5 | $k_{351}$ | 0.5 |

$$\dot{x}_1 = -(k_2\, x_1\, x_2 - k_3\, x_3)$$

$$\dot{x}_2 = -(k_2\, x_1\, x_2 - k_3\, x_3) + k_{186}\, x_{123}$$

$$\dot{x}_3 = k_2\, x_1\, x_2 - k_3\, x_3 - 2\,(k_4\, x_3^2 - k_5\, x_4)$$

$$\dot{x}_4 = k_4\, x_3^2 - k_5\, x_4 - k_6\, x_4 + k_9\, x_7 + k_{136}\, x_{92} + k_{137}\, x_{93} + k_{152}\, x_{101}$$

$$\begin{aligned}
\dot{x}_5 = {} & k_6\, x_4 - (k_7\, x_5\, x_6 - k_8\, x_7) - (k_{10}\, x_5\, x_8 - k_{11}\, x_9) + k_{13}\, x_{10} - k_{14}\, x_5\, x_{11} - (k_{29}\, x_5\, x_{13} - k_{30}\, x_{21}) \\
& - (k_{33}\, x_5\, x_{17} - k_{34}\, x_{22}) + k_{74}\, x_{47} + k_{77}\, x_{49} - (k_{79}\, x_5\, x_{50} - k_{80}\, x_{51}) - (k_{127}\, x_5\, x_{45} - k_{128}\, x_{88}) \\
& - (k_{166}\, x_5\, x_{108} - k_{167}\, x_{109}) - (k_{169}\, x_5 - k_{170}\, x_{111}\, x_{102}) - (k_{203}\, x_5\, x_{132} - k_{204}\, x_{134})
\end{aligned}$$

$$\dot{x}_6 = -(k_7\, x_5\, x_6 - k_8\, x_7) + k_9\, x_7 - (k_{15}\, x_{11}\, x_6 - k_{16}\, x_{12}) + k_{17}\, x_{12}$$

$$\dot{x}_7 = k_7\, x_5\, x_6 - k_8\, x_7 - k_9\, x_7$$

$$\dot{x}_8 = -(k_{10}\, x_5\, x_8 - k_{11}\, x_9) + k_{17}\, x_{12}$$

$$\dot{x}_9 = k_{10}\, x_5\, x_8 - k_{11}\, x_9 - k_{12}\, x_9$$

$$\dot{x}_{10} = k_{12}\, x_9 - (k_{13}\, x_{10} - k_{14}\, x_5\, x_{11}) - (k_{18}\, x_{10}\, x_{13} - k_{19}\, x_{14}) - (k_{24}\, x_{10}\, x_{17} - k_{25}\, x_{16}) - (k_{201}\, x_{10}\, x_{132} - k_{202}\, x_{133})$$

$$\dot{x}_{11} = k_{13}\, x_{10} - k_{14}\, x_5\, x_{11} - (k_{15}\, x_{11}\, x_6 - k_{16}\, x_{12}) + k_{74}\, x_{47} + k_{136}\, x_{92}$$

$$\dot{x}_{12} = k_{15}\, x_{11}\, x_6 - k_{16}\, x_{12} - k_{17}\, x_{12}$$

$$\begin{aligned}
\dot{x}_{13} = {} & -(k_{18}\, x_{10}\, x_{13} - k_{19}\, x_{14}) - (k_{22}\, x_{13}\, x_{15} - k_{23}\, x_{17}) - (k_{29}\, x_5\, x_{13} - k_{30}\, x_{21}) \\
& + k_{74}\, x_{47} + k_{77}\, x_{49} + k_{136}\, x_{92} + k_{137}\, x_{93} - (k_{199}\, x_{13}\, x_{131} - k_{200}\, x_{132})
\end{aligned}$$

$$\dot{x}_{14} = k_{18}\, x_{10}\, x_{13} - k_{19}\, x_{14} - (k_{20}\, x_{14}\, x_{15} - k_{21}\, x_{16}) - (k_{132}\, x_{14}\, x_{91} - k_{133}\, x_{92})$$

$$\dot{x}_{15} = -(k_{20}\, x_{14}\, x_{15} - k_{21}\, x_{16}) - (k_{22}\, x_{13}\, x_{15} - k_{23}\, x_{17}) - (k_{31}\, x_{21}\, x_{15} - k_{32}\, x_{22}) + k_{78}\, x_{48}$$

$$\begin{aligned}
\dot{x}_{16} = {} & k_{20}\, x_{14}\, x_{15} - k_{21}\, x_{16} + k_{24}\, x_{10}\, x_{17} - k_{25}\, x_{16} - (k_{26}\, x_{16}\, x_{18} - k_{27}\, x_{19}) \\
& + k_{28}\, x_{19} - (k_{72}\, x_{36}\, x_{16} - k_{73}\, x_{47}) - (k_{176}\, x_{16}\, x_{115} - k_{177}\, x_{116})
\end{aligned}$$

$$\dot{x}_{17} = k_{22}\, x_{13}\, x_{15} - k_{23}\, x_{17} - (k_{24}\, x_{10}\, x_{17} - k_{25}\, x_{16}) - (k_{33}\, x_5\, x_{17} - k_{34}\, x_{22}) + k_{185}\, x_{120}$$

$$\dot{x}_{18} = -(k_{26}\, x_{16}\, x_{18} - k_{27}\, x_{19}) - (k_{35}\, x_{22}\, x_{18} - k_{36}\, x_{23}) + k_{68}\, x_{20} + k_{71}\, x_{46} + k_{131}\, x_{89}$$

$$\dot{x}_{19} = k_{26}\, x_{16}\, x_{18} - k_{27}\, x_{19} - k_{28}\, x_{19}$$

$$\begin{aligned}
\dot{x}_{20} = {} & k_{28}\, x_{19} + k_{37}\, x_{23} - (k_{38}\, x_{24}\, x_{20} - k_{39}\, x_{25}) + k_{40}\, x_{25} - k_{68}\, x_{20} - (k_{69}\, x_{20}\, x_{45} - k_{70}\, x_{46}) - (k_{129}\, x_{88}\, x_{20} - k_{130}\, x_{89}) \\
& - (k_{193}\, x_{20}\, x_{95} - k_{194}\, x_{129}) + k_{195}\, x_{129} - (k_{233}\, x_{133}\, x_{20} - k_{234}\, x_{149}) - (k_{241}\, x_{134}\, x_{20} - k_{242}\, x_{153})
\end{aligned}$$

$$\dot{x}_{21} = k_{29}\, x_5\, x_{13} - k_{30}\, x_{21} - (k_{31}\, x_{21}\, x_{15} - k_{32}\, x_{22}) - (k_{134}\, x_{21}\, x_{91} - k_{135}\, x_{93})$$

$$\begin{aligned}
\dot{x}_{22} = {} & k_{31}\, x_{21}\, x_{15} - k_{32}\, x_{22} + k_{33}\, x_5\, x_{17} - k_{34}\, x_{22} - (k_{35}\, x_{22}\, x_{18} - k_{36}\, x_{23}) \\
& + k_{37}\, x_{23} - (k_{75}\, x_{36}\, x_{22} - k_{76}\, x_{49}) - (k_{178}\, x_{22}\, x_{115} - k_{179}\, x_{117})
\end{aligned}$$

$$\dot{x}_{23} = k_{35}\, x_{22}\, x_{18} - k_{36}\, x_{23} - k_{37}\, x_{23}$$

$$\dot{x}_{24} = -(k_{38}\, x_{24}\, x_{20} - k_{39}\, x_{25}) + k_{55}\, x_{38} - (k_{217}\, x_{133}\, x_{24} - k_{218}\, x_{141}) - (k_{225}\, x_{134}\, x_{24} - k_{226}\, x_{145})$$

$$\dot{x}_{25} = k_{38}\, x_{24}\, x_{20} - k_{39}\, x_{25} - k_{40}\, x_{25}$$

$$\begin{aligned}
\dot{x}_{26} = {} & k_{40}\, x_{25} - (k_{41}\, x_{26}\, x_{27} - k_{42}\, x_{28}) + k_{43}\, x_{28} - (k_{44}\, x_{26}\, x_{29} - k_{45}\, x_{30}) + k_{46}\, x_{30} - (k_{53}\, x_{26}\, x_{37} - k_{54}\, x_{38}) \\
& - (k_{98}\, x_{26}\, x_{63} - k_{99}\, x_{67}) + k_{101}\, x_{68} - (k_{259}\, x_{133}\, x_{26} - k_{260}\, x_{163}) - (k_{267}\, x_{134}\, x_{26} - k_{268}\, x_{167})
\end{aligned}$$

$$\begin{aligned}
\dot{x}_{27} = {} & -(k_{41}\, x_{26}\, x_{27} - k_{42}\, x_{28}) + k_{61}\, x_{41} - (k_{205}\, x_{133}\, x_{27} - k_{206}\, x_{135}) - (k_{211}\, x_{134}\, x_{27} - k_{212}\, x_{138}) \\
& - (k_{219}\, x_{141}\, x_{27} - k_{220}\, x_{142}) - (k_{227}\, x_{145}\, x_{27} - k_{228}\, x_{146}) - (k_{235}\, x_{149}\, x_{27} - k_{236}\, x_{150}) \\
& - (k_{243}\, x_{153}\, x_{27} - k_{244}\, x_{154}) - (k_{261}\, x_{163}\, x_{27} - k_{262}\, x_{164}) - (k_{269}\, x_{167}\, x_{27} - k_{270}\, x_{168})
\end{aligned}$$

$$\dot{x}_{28} = k_{41}\, x_{26}\, x_{27} - k_{42}\, x_{28} - k_{43}\, x_{28}$$

$$\dot{x}_{29} = k_{43}\, x_{28} - (k_{44}\, x_{26}\, x_{29} - k_{45}\, x_{30}) + k_{58}\, x_{40} - (k_{59}\, x_{29}\, x_{39} - k_{60}\, x_{41})$$

$$\dot{x}_{30} = k_{44}\, x_{26}\, x_{29} - k_{45}\, x_{30} - k_{46}\, x_{30}$$

$$\begin{aligned}
\dot{x}_{31} = {} & k_{46}\, x_{30} - (k_{47}\, x_{31}\, x_{32} - k_{48}\, x_{33}) + k_{49}\, x_{33} - (k_{50}\, x_{31}\, x_{34} - k_{51}\, x_{35}) + k_{52}\, x_{35} - (k_{56}\, x_{31}\, x_{39} - k_{57}\, x_{40}) \\
& + k_{209}\, x_{137} - k_{210}\, x_{133}\, x_{31} + k_{215}\, x_{140} - k_{216}\, x_{134}\, x_{31} + k_{223}\, x_{144} - k_{224}\, x_{141}\, x_{31} + k_{231}\, x_{148} - k_{232}\, x_{145}\, x_{31} \\
& + k_{239}\, x_{152} - k_{240}\, x_{149}\, x_{31} + k_{247}\, x_{156} - k_{248}\, x_{153}\, x_{31} + k_{265}\, x_{166} - k_{266}\, x_{163}\, x_{31} + k_{273}\, x_{170} - k_{274}\, x_{167}\, x_{31}
\end{aligned}$$

$$\begin{aligned}
\dot{x}_{32} = {} & -(k_{47}\, x_{31}\, x_{32} - k_{48}\, x_{33}) + k_{67}\, x_{44} - (k_{249}\, x_{152}\, x_{32} - k_{250}\, x_{157}) - (k_{254}\, x_{156}\, x_{32} - k_{255}\, x_{160}) \\
& - (k_{283}\, x_{137}\, x_{32} - k_{284}\, x_{179}) - (k_{288}\, x_{140}\, x_{32} - k_{289}\, x_{182}) - (k_{293}\, x_{144}\, x_{32} - k_{294}\, x_{185}) - (k_{298}\, x_{148}\, x_{32} - k_{299}\, x_{188})
\end{aligned}$$

$$\dot{x}_{33} = k_{47}\, x_{31}\, x_{32} - k_{48}\, x_{33} - k_{49}\, x_{33}$$

$$\dot{x}_{34} = k_{49}\, x_{33} - (k_{50}\, x_{31}\, x_{34} - k_{51}\, x_{35}) + k_{64}\, x_{43} - (k_{65}\, x_{34}\, x_{42} - k_{66}\, x_{44})$$

$$\dot{x}_{35} = k_{50}\, x_{31}\, x_{34} - k_{51}\, x_{35} - k_{52}\, x_{35}$$

$$\begin{aligned}
\dot{x}_{36} = {} & k_{52}\, x_{35} - (k_{62}\, x_{36}\, x_{42} - k_{63}\, x_{43}) - (k_{72}\, x_{36}\, x_{16} - k_{73}\, x_{47}) + k_{74}\, x_{47} - (k_{75}\, x_{36}\, x_{22} - k_{76}\, x_{49}) + k_{77}\, x_{49} \\
& - (k_{196}\, x_{36}\, x_{69} - k_{197}\, x_{130}) + k_{198}\, x_{130} + k_{253}\, x_{159} + k_{258}\, x_{162} + k_{287}\, x_{181} + k_{292}\, x_{184} + k_{297}\, x_{187} + k_{302}\, x_{190}
\end{aligned}$$

$$\dot{x}_{37} = -(k_{53}\, x_{26}\, x_{37} - k_{54}\, x_{38}) + k_{55}\, x_{38}$$

$$\dot{x}_{38} = k_{53}\, x_{26}\, x_{37} - k_{54}\, x_{38} - k_{55}\, x_{38}$$

$$\dot{x}_{39} = -(k_{56}\, x_{31}\, x_{39} - k_{57}\, x_{40}) + k_{58}\, x_{40} - (k_{59}\, x_{29}\, x_{39} - k_{60}\, x_{41}) + k_{61}\, x_{41}$$

$$\dot{x}_{40} = k_{56}\, x_{31}\, x_{39} - k_{57}\, x_{40} - k_{58}\, x_{40}$$

$$\dot{x}_{41} = k_{59}\, x_{29}\, x_{39} - k_{60}\, x_{41} - k_{61}\, x_{41}$$

$$\dot{x}_{42} = -(k_{62}\, x_{36}\, x_{42} - k_{63}\, x_{43}) + k_{64}\, x_{43} - (k_{65}\, x_{34}\, x_{42} - k_{66}\, x_{44}) + k_{67}\, x_{44}$$

$$\dot{x}_{43} = k_{62}\, x_{36}\, x_{42} - k_{63}\, x_{43} - k_{64}\, x_{43}$$

$$\dot{x}_{44} = k_{65}\, x_{34}\, x_{42} - k_{66}\, x_{44} - k_{67}\, x_{44}$$

$$\dot{x}_{45} = -(k_{69}\, x_{20}\, x_{45} - k_{70}\, x_{46}) + k_{71}\, x_{46} - (k_{127}\, x_{5}\, x_{45} - k_{128}\, x_{88}) + k_{152}\, x_{101}$$

$$\dot{x}_{46} = k_{69}\, x_{20}\, x_{45} - k_{70}\, x_{46} - k_{71}\, x_{46}$$

$$\dot{x}_{47} = k_{72}\, x_{36}\, x_{16} - k_{73}\, x_{47} - k_{74}\, x_{47}$$

$$\dot{x}_{48} = k_{74}\, x_{47} + k_{77}\, x_{49} - k_{78}\, x_{48}$$

$$\dot{x}_{49} = k_{75}\, x_{36}\, x_{22} - k_{76}\, x_{49} - k_{77}\, x_{49}$$

$$\dot{x}_{50} = -(k_{79}\, x_{5}\, x_{50} - k_{80}\, x_{51}) + k_{84}\, x_{55}$$

$$\dot{x}_{51} = k_{79}\, x_{5}\, x_{50} - k_{80}\, x_{51} - k_{81}\, x_{51}$$

$$\dot{x}_{52} = k_{81}\, x_{51}$$

$$\dot{x}_{53} = k_{81}\, x_{51} - (k_{82}\, x_{53}\, x_{54} - k_{83}\, x_{55}) - (k_{85}\, x_{53}\, x_{56} - k_{86}\, x_{57}) + k_{87}\, x_{57}$$

$$\dot{x}_{54} = -(k_{82}\, x_{53}\, x_{54} - k_{83}\, x_{55}) + k_{84}\, x_{55}$$

$$\dot{x}_{55} = k_{82}\, x_{53}\, x_{54} - k_{83}\, x_{55} - k_{84}\, x_{55}$$

$$\dot{x}_{56} = -(k_{85}\, x_{53}\, x_{56} - k_{86}\, x_{57}) + k_{107}\, x_{73} + k_{109}\, x_{58}$$

$$\dot{x}_{57} = k_{85}\, x_{53}\, x_{56} - k_{86}\, x_{57} - k_{87}\, x_{57}$$

$$\dot{x}_{58} = k_{87}\, x_{57} - (k_{88}\, x_{59}\, x_{58} - k_{89}\, x_{60}) + k_{93}\, x_{63} - k_{94}\, x_{64}\, x_{58} - (k_{105}\, x_{72}\, x_{58} - k_{106}\, x_{73}) - k_{109}\, x_{58} - (k_{110}\, x_{58}\, x_{74} - k_{111}\, x_{75})$$

$$\dot{x}_{59} = -(k_{88}\, x_{59}\, x_{58} - k_{89}\, x_{60})$$

$$\dot{x}_{60} = k_{88}\, x_{59}\, x_{58} - k_{89}\, x_{60} - (k_{90}\, x_{60}\, x_{61} - k_{91}\, x_{62}) + k_{97}\, x_{66}$$

$$\dot{x}_{61} = -(k_{90}\, x_{60}\, x_{61} - k_{91}\, x_{62}) + k_{92}\, x_{62}$$

$$\dot{x}_{62} = k_{90}\, x_{60}\, x_{61} - k_{91}\, x_{62} - k_{92}\, x_{62}$$

$$\dot{x}_{63} = k_{92}\, x_{62} - (k_{93}\, x_{63} - k_{94}\, x_{64}\, x_{58}) - (k_{95}\, x_{63}\, x_{65} - k_{96}\, x_{66}) - (k_{98}\, x_{26}\, x_{63} - k_{99}\, x_{67}) + k_{100}\, x_{67}$$

$$\dot{x}_{64} = k_{93}\, x_{63} - k_{94}\, x_{64}\, x_{58}$$

$$\dot{x}_{65} = -(k_{95}\, x_{63}\, x_{65} - k_{96}\, x_{66}) + k_{97}\, x_{66}$$

$$\dot{x}_{66} = k_{95}\, x_{63}\, x_{65} - k_{96}\, x_{66} - k_{97}\, x_{66}$$

$$\dot{x}_{67} = k_{98}\, x_{26}\, x_{63} - k_{99}\, x_{67} - k_{100}\, x_{67}$$

$$\dot{x}_{68} = k_{100}\, x_{67} - k_{101}\, x_{68}$$

$$\dot{x}_{69} = -(k_{102}\, x_{69}\, x_{70} - k_{103}\, x_{71}) + k_{104}\, x_{71} + k_{165}\, x_{107} - (k_{187}\, x_{69}\, x_{118} - k_{188}\, x_{124}) + k_{189}\, x_{124} - (k_{196}\, x_{36}\, x_{69} - k_{197}\, x_{130})$$

$$\dot{x}_{70} = -(k_{102}\, x_{69}\, x_{70} - k_{103}\, x_{71}) + k_{108}\, x_{72}$$

$$\dot{x}_{71} = k_{102}\, x_{69}\, x_{70} - k_{103}\, x_{71} - k_{104}\, x_{71}$$

$$\dot{x}_{72} = k_{104}\, x_{71} - (k_{105}\, x_{72}\, x_{58} - k_{106}\, x_{73}) + k_{107}\, x_{73} - k_{108}\, x_{72}$$

$$\dot{x}_{73} = k_{105}\, x_{72}\, x_{58} - k_{106}\, x_{73} - k_{107}\, x_{73}$$

$$\dot{x}_{74} = -(k_{110}\, x_{58}\, x_{74} - k_{111}\, x_{75})$$

$$\dot{x}_{75} = k_{110}\, x_{58}\, x_{74} - k_{111}\, x_{75} - (k_{112}\, x_{75}\, x_{76} - k_{113}\, x_{77}) + k_{114}\, x_{77}$$

$$\dot{x}_{76} = -(k_{112}\, x_{75}\, x_{76} - k_{113}\, x_{77}) - (k_{115}\, x_{79}\, x_{76} - k_{116}\, x_{80}) + k_{117}\, x_{78} + k_{120}\, x_{82}$$

$$\dot{x}_{77} = k_{112}\, x_{75}\, x_{76} - k_{113}\, x_{77} - k_{114}\, x_{77}$$

$$\dot{x}_{78} = k_{114}\, x_{77} - k_{117}\, x_{78} - (k_{118}\, x_{78}\, x_{81} - k_{119}\, x_{82})$$

$$\dot{x}_{79} = -(k_{115}\, x_{79}\, x_{76} - k_{116}\, x_{80}) - (k_{121}\, x_{83}\, x_{79} - k_{122}\, x_{84})$$

$$\dot{x}_{80} = k_{115}\, x_{79}\, x_{76} - k_{116}\, x_{80}$$

$$\dot{x}_{81} = -(k_{118}\, x_{78}\, x_{81} - k_{119}\, x_{82}) + k_{120}\, x_{82}$$

$$\dot{x}_{82} = k_{118}\, x_{78}\, x_{81} - k_{119}\, x_{82} - k_{120}\, x_{82}$$

$$\dot{x}_{83} = -(k_{121}\, x_{83}\, x_{79} - k_{122}\, x_{84}) - (k_{123}\, x_{83}\, x_{85} - k_{124}\, x_{86}) + k_{126}\, x_{87} + k_{162}\, x_{105} + k_{305}\, x_{191} + k_{308}\, x_{192} + k_{311}\, x_{193} + k_{314}\, x_{194}$$

$$\dot{x}_{84} = k_{121}\, x_{83}\, x_{79} - k_{122}\, x_{84}$$

$$\begin{aligned}
\dot{x}_{85} = {} & -(k_{123}\, x_{83}\, x_{85} - k_{124}\, x_{86}) + k_{125}\, x_{86} - (k_{138}\, x_{92}\, x_{85} - k_{139}\, x_{94}) \\
& - (k_{144}\, x_{93}\, x_{85} - k_{145}\, x_{99}) + k_{155}\, x_{103} - k_{156}\, x_{85} + k_{195}\, x_{129}
\end{aligned}$$

$$\dot{x}_{86} = k_{123}\, x_{83}\, x_{85} - k_{124}\, x_{86} - k_{125}\, x_{86}$$

$$\begin{aligned}
\dot{x}_{87} = {} & k_{125}\, x_{86} - k_{126}\, x_{87} - (k_{160}\, x_{96}\, x_{87} - k_{161}\, x_{105}) - (k_{163}\, x_{87}\, x_{106} - k_{164}\, x_{107}) + k_{165}\, x_{107} \\
& - (k_{275}\, x_{135}\, x_{87} - k_{276}\, x_{171}) - (k_{277}\, x_{138}\, x_{87} - k_{278}\, x_{173}) - (k_{279}\, x_{142}\, x_{87} - k_{280}\, x_{175}) - (k_{281}\, x_{146}\, x_{87} - k_{282}\, x_{177})
\end{aligned}$$

$$\dot{x}_{88} = k_{127}\, x_{5}\, x_{45} - k_{128}\, x_{88} - (k_{129}\, x_{88}\, x_{20} - k_{130}\, x_{89}) - (k_{150}\, x_{88}\, x_{91} - k_{151}\, x_{101})$$

$$\dot{x}_{89} = k_{129}\, x_{88}\, x_{20} - k_{130}\, x_{89} - k_{131}\, x_{89}$$

$$\dot{x}_{90} = k_{131}\, x_{89}$$

$$\dot{x}_{91} = -(k_{132}\, x_{14}\, x_{91} - k_{133}\, x_{92}) - (k_{134}\, x_{21}\, x_{91} - k_{135}\, x_{93}) + k_{136}\, x_{92} + k_{137}\, x_{93} - (k_{150}\, x_{88}\, x_{91} - k_{151}\, x_{101}) + k_{152}\, x_{101}$$

$$\dot{x}_{92} = k_{132}\, x_{14}\, x_{91} - k_{133}\, x_{92} - k_{136}\, x_{92} - (k_{138}\, x_{92}\, x_{85} - k_{139}\, x_{94}) + k_{140}\, x_{94} - (k_{141}\, x_{92}\, x_{96} - k_{142}\, x_{97}) + k_{143}\, x_{97}$$

$$\dot{x}_{93} = k_{134}\, x_{21}\, x_{91} - k_{135}\, x_{93} - k_{137}\, x_{93} - (k_{144}\, x_{93}\, x_{85} - k_{145}\, x_{99}) + k_{146}\, x_{99} - (k_{147}\, x_{93}\, x_{96} - k_{148}\, x_{100}) + k_{149}\, x_{100}$$

$$\dot{x}_{94} = k_{138}\, x_{92}\, x_{85} - k_{139}\, x_{94} - k_{140}\, x_{94}$$

$$\dot{x}_{95} = k_{140}\, x_{94} + k_{146}\, x_{99} - (k_{153}\, x_{102}\, x_{95} - k_{154}\, x_{103}) + k_{156}\, x_{85} - (k_{193}\, x_{20}\, x_{95} - k_{194}\, x_{129})$$

$$\begin{aligned}
\dot{x}_{96} = {} & -(k_{141}\, x_{92}\, x_{96} - k_{142}\, x_{97}) - (k_{147}\, x_{93}\, x_{96} - k_{148}\, x_{100}) + k_{159}\, x_{104} - (k_{160}\, x_{96}\, x_{87} - k_{161}\, x_{105}) \\
& + k_{162}\, x_{105} - (k_{303}\, x_{172}\, x_{96} - k_{304}\, x_{191}) + k_{305}\, x_{191} - (k_{306}\, x_{174}\, x_{96} - k_{307}\, x_{192}) + k_{308}\, x_{192} \\
& - (k_{309}\, x_{176}\, x_{96} - k_{310}\, x_{193}) + k_{311}\, x_{193} - (k_{312}\, x_{178}\, x_{96} - k_{313}\, x_{194}) + k_{314}\, x_{194}
\end{aligned}$$

$$\dot{x}_{97} = k_{141}\, x_{92}\, x_{96} - k_{142}\, x_{97} - k_{143}\, x_{97}$$

$$\dot{x}_{98} = k_{143}\, x_{97} + k_{149}\, x_{100} - (k_{157}\, x_{102}\, x_{98} - k_{158}\, x_{104})$$

$$\dot{x}_{99} = k_{144}\, x_{93}\, x_{85} - k_{145}\, x_{99} - k_{146}\, x_{99}$$

$$\dot{x}_{100} = k_{147}\, x_{93}\, x_{96} - k_{148}\, x_{100} - k_{149}\, x_{100}$$

$$\dot{x}_{101} = k_{150}\, x_{88}\, x_{91} - k_{151}\, x_{101} - k_{152}\, x_{101}$$

$$\begin{aligned}
\dot{x}_{102} = {} & -(k_{153}\, x_{102}\, x_{95} - k_{154}\, x_{103}) + k_{155}\, x_{103} - (k_{157}\, x_{102}\, x_{98} - k_{158}\, x_{104}) \\
& + k_{159}\, x_{104} + k_{169}\, x_{5} - k_{170}\, x_{111}\, x_{102} - (k_{171}\, x_{102}\, x_{112} - k_{172}\, x_{113})
\end{aligned}$$

$$\dot{x}_{103} = k_{153}\, x_{102}\, x_{95} - k_{154}\, x_{103} - k_{155}\, x_{103}$$

$$\dot{x}_{104} = k_{157}\, x_{102}\, x_{98} - k_{158}\, x_{104} - k_{159}\, x_{104}$$

$$\dot{x}_{105} = k_{160}\, x_{96}\, x_{87} - k_{161}\, x_{105} - k_{162}\, x_{105}$$

$$\dot{x}_{106} = -(k_{163}\, x_{87}\, x_{106} - k_{164}\, x_{107}) + k_{198}\, x_{130}$$

$$\dot{x}_{107} = k_{163}\, x_{87}\, x_{106} - k_{164}\, x_{107} - k_{165}\, x_{107}$$

$$\dot{x}_{108} = -(k_{166}\, x_{5}\, x_{108} - k_{167}\, x_{109}) + k_{174}\, x_{114} - k_{175}\, x_{108}\, x_{112}$$

$$\dot{x}_{109} = k_{166}\, x_{5}\, x_{108} - k_{167}\, x_{109} - k_{168}\, x_{109}$$

$$\dot{x}_{110} = k_{168}\, x_{109}$$

$$\dot{x}_{111} = k_{169}\, x_{5} - k_{170}\, x_{111}\, x_{102}$$

$$\dot{x}_{112} = -(k_{171}\, x_{102}\, x_{112} - k_{172}\, x_{113}) + k_{174}\, x_{114} - k_{175}\, x_{108}\, x_{112}$$

$$\dot{x}_{113} = k_{171}\, x_{102}\, x_{112} - k_{172}\, x_{113} - k_{173}\, x_{113}$$

$$\dot{x}_{114} = k_{173}\, x_{113} - (k_{174}\, x_{114} - k_{175}\, x_{108}\, x_{112})$$

$$\dot{x}_{115} = -(k_{176}\, x_{16}\, x_{115} - k_{177}\, x_{116}) - (k_{178}\, x_{22}\, x_{115} - k_{179}\, x_{117}) + k_{184}\, x_{119} + k_{185}\, x_{120}$$

$$\dot{x}_{116} = k_{176}\, x_{16}\, x_{115} - k_{177}\, x_{116} - (k_{180}\, x_{116}\, x_{118} - k_{181}\, x_{119})$$

$$\dot{x}_{117} = k_{178}\, x_{22}\, x_{115} - k_{179}\, x_{117} - (k_{182}\, x_{117}\, x_{118} - k_{183}\, x_{120})$$

$$\dot{x}_{118} = -(k_{180}\, x_{116}\, x_{118} - k_{181}\, x_{119}) - (k_{182}\, x_{117}\, x_{118} - k_{183}\, x_{120}) + k_{184}\, x_{119} + k_{185}\, x_{120} - (k_{187}\, x_{69}\, x_{118} - k_{188}\, x_{124}) + k_{192}\, x_{128}$$

$$\dot{x}_{119} = k_{180}\, x_{116}\, x_{118} - k_{181}\, x_{119} - k_{184}\, x_{119}$$

$$\dot{x}_{120} = k_{182}\, x_{117}\, x_{118} - k_{183}\, x_{120} - k_{185}\, x_{120}$$

$$\dot{x}_{121} = k_{184}\, x_{119} + k_{185}\, x_{120}$$

$$\dot{x}_{122} = k_{184}\, x_{119}$$

$$\dot{x}_{123} = -k_{186}\, x_{123}$$

$$\dot{x}_{124} = k_{187}\, x_{69}\, x_{118} - k_{188}\, x_{124} - k_{189}\, x_{124}$$

$$\dot{x}_{125} = k_{189}\, x_{124} - (k_{190}\, x_{125}\, x_{126} - k_{191}\, x_{127})$$

$$\dot{x}_{126} = -(k_{190}\, x_{125}\, x_{126} - k_{191}\, x_{127}) + k_{192}\, x_{128}$$

$$\dot{x}_{127} = k_{190}\, x_{125}\, x_{126} - k_{191}\, x_{127}$$

$$\dot{x}_{128} = -k_{192}\, x_{128}$$

$$\dot{x}_{129} = k_{193}\, x_{20}\, x_{95} - k_{194}\, x_{129} - k_{195}\, x_{129}$$

$$\dot{x}_{130} = k_{196}\, x_{36}\, x_{69} - k_{197}\, x_{130} - k_{198}\, x_{130}$$

$$\dot{x}_{131} = -(k_{199}\, x_{13}\, x_{131} - k_{200}\, x_{132})$$

$$\dot{x}_{132} = k_{199}\, x_{13}\, x_{131} - k_{200}\, x_{132} - (k_{201}\, x_{10}\, x_{132} - k_{202}\, x_{133}) - (k_{203}\, x_{5}\, x_{132} - k_{204}\, x_{134})$$

$$\begin{aligned}
\dot{x}_{133} = {} & k_{201}\, x_{10}\, x_{132} - k_{202}\, x_{133} - (k_{205}\, x_{133}\, x_{27} - k_{206}\, x_{135}) + k_{209}\, x_{137} - k_{210}\, x_{133}\, x_{31} \\
& - (k_{217}\, x_{133}\, x_{24} - k_{218}\, x_{141}) - (k_{233}\, x_{133}\, x_{20} - k_{234}\, x_{149}) - (k_{259}\, x_{133}\, x_{26} - k_{260}\, x_{163})
\end{aligned}$$

$$\begin{aligned}
\dot{x}_{134} = {} & k_{203}\, x_{5}\, x_{132} - k_{204}\, x_{134} - (k_{211}\, x_{134}\, x_{27} - k_{212}\, x_{138}) + k_{215}\, x_{140} - k_{216}\, x_{134}\, x_{31} \\
& - (k_{225}\, x_{134}\, x_{24} - k_{226}\, x_{145}) - (k_{241}\, x_{134}\, x_{20} - k_{242}\, x_{153}) - (k_{267}\, x_{134}\, x_{26} - k_{268}\, x_{167})
\end{aligned}$$

$$\dot{x}_{135} = k_{205}\, x_{133}\, x_{27} - k_{206}\, x_{135} - k_{207}\, x_{135} - (k_{275}\, x_{135}\, x_{87} - k_{276}\, x_{171})$$

$$\dot{x}_{136} = k_{207}\, x_{135} - k_{208}\, x_{136}$$

$$\dot{x}_{137} = k_{208}\, x_{136} - (k_{209}\, x_{137} - k_{210}\, x_{133}\, x_{31}) - (k_{283}\, x_{137}\, x_{32} - k_{284}\, x_{179}) + k_{287}\, x_{181}$$

$$\dot{x}_{138} = k_{211}\, x_{134}\, x_{27} - k_{212}\, x_{138} - k_{213}\, x_{138} - (k_{277}\, x_{138}\, x_{87} - k_{278}\, x_{173})$$

$$\dot{x}_{139} = k_{213}\, x_{138} - k_{214}\, x_{139}$$

$$\dot{x}_{140} = k_{214}\, x_{139} - (k_{215}\, x_{140} - k_{216}\, x_{134}\, x_{31}) - (k_{288}\, x_{140}\, x_{32} - k_{289}\, x_{182}) + k_{292}\, x_{184}$$

$$\dot{x}_{141} = k_{217}\, x_{133}\, x_{24} - k_{218}\, x_{141} - (k_{219}\, x_{141}\, x_{27} - k_{220}\, x_{142}) + k_{223}\, x_{144} - k_{224}\, x_{141}\, x_{31} + k_{311}\, x_{193}$$

$$\dot{x}_{142} = k_{219}\, x_{141}\, x_{27} - k_{220}\, x_{142} - k_{221}\, x_{142} - (k_{279}\, x_{142}\, x_{87} - k_{280}\, x_{175})$$

$$\dot{x}_{143} = k_{221}\, x_{142} - k_{222}\, x_{143}$$

$$\dot{x}_{144} = k_{222}\, x_{143} - (k_{223}\, x_{144} - k_{224}\, x_{141}\, x_{31}) - (k_{293}\, x_{144}\, x_{32} - k_{294}\, x_{185}) + k_{297}\, x_{187} + k_{305}\, x_{191}$$

$$\dot{x}_{145} = k_{225}\, x_{134}\, x_{24} - k_{226}\, x_{145} - (k_{227}\, x_{145}\, x_{27} - k_{228}\, x_{146}) + k_{231}\, x_{148} - k_{232}\, x_{145}\, x_{31} + k_{314}\, x_{194}$$

$$\dot{x}_{146} = k_{227}\, x_{145}\, x_{27} - k_{228}\, x_{146} - k_{229}\, x_{146} - (k_{281}\, x_{146}\, x_{87} - k_{282}\, x_{177})$$

$$\dot{x}_{147} = k_{229}\, x_{146} - k_{230}\, x_{147}$$

$$\dot{x}_{148} = k_{230}\, x_{147} - (k_{231}\, x_{148} - k_{232}\, x_{145}\, x_{31}) - (k_{298}\, x_{148}\, x_{32} - k_{299}\, x_{188}) + k_{302}\, x_{190} + k_{308}\, x_{192}$$

$$\dot{x}_{149} = k_{233}\, x_{133}\, x_{20} - k_{234}\, x_{149} - (k_{235}\, x_{149}\, x_{27} - k_{236}\, x_{150}) + k_{239}\, x_{152} - k_{240}\, x_{149}\, x_{31}$$

$$\dot{x}_{150} = k_{235}\, x_{149}\, x_{27} - k_{236}\, x_{150} - k_{237}\, x_{150}$$

$$\dot{x}_{151} = k_{237}\, x_{150} - k_{238}\, x_{151}$$

$$\dot{x}_{152} = k_{238}\, x_{151} - (k_{239}\, x_{152} - k_{240}\, x_{149}\, x_{31}) - (k_{249}\, x_{152}\, x_{32} - k_{250}\, x_{157}) + k_{253}\, x_{159}$$

$$\dot{x}_{153} = k_{241}\, x_{134}\, x_{20} - k_{242}\, x_{153} - (k_{243}\, x_{153}\, x_{27} - k_{244}\, x_{154}) + k_{247}\, x_{156} - k_{248}\, x_{153}\, x_{31}$$

$$\dot{x}_{154} = k_{243}\, x_{153}\, x_{27} - k_{244}\, x_{154} - k_{245}\, x_{154}$$

$$\dot{x}_{155} = k_{245}\, x_{154} - k_{246}\, x_{155}$$

$$\dot{x}_{156} = k_{246}\, x_{155} - (k_{247}\, x_{156} - k_{248}\, x_{153}\, x_{31}) - (k_{254}\, x_{156}\, x_{32} - k_{255}\, x_{160}) + k_{258}\, x_{162}$$

$$\dot{x}_{157} = k_{249}\, x_{152}\, x_{32} - k_{250}\, x_{157} - k_{251}\, x_{157}$$

$$\dot{x}_{158} = k_{251}\, x_{157} - k_{252}\, x_{158}$$

$$\dot{x}_{159} = k_{252}\, x_{158} - k_{253}\, x_{159}$$

$$\dot{x}_{160} = k_{254}\, x_{156}\, x_{32} - k_{255}\, x_{160} - k_{256}\, x_{160}$$

$$\dot{x}_{161} = k_{256}\, x_{160} - k_{257}\, x_{161}$$

$$\dot{x}_{162} = k_{257}\, x_{161} - k_{258}\, x_{162}$$

$$\dot{x}_{163} = k_{259}\, x_{133}\, x_{26} - k_{260}\, x_{163} - (k_{261}\, x_{163}\, x_{27} - k_{262}\, x_{164}) + k_{265}\, x_{166} - k_{266}\, x_{163}\, x_{31}$$

$$\dot{x}_{164} = k_{261}\, x_{163}\, x_{27} - k_{262}\, x_{164} - k_{263}\, x_{164}$$

$$\dot{x}_{165} = k_{263}\, x_{164} - k_{264}\, x_{165}$$

$$\dot{x}_{166} = k_{264}\, x_{165} - (k_{265}\, x_{166} - k_{266}\, x_{163}\, x_{31})$$

$$\dot{x}_{167} = k_{267}\, x_{134}\, x_{26} - k_{268}\, x_{167} - (k_{269}\, x_{167}\, x_{27} - k_{270}\, x_{168}) + k_{273}\, x_{170} - k_{274}\, x_{167}\, x_{31}$$

$$\dot{x}_{168} = k_{269}\, x_{167}\, x_{27} - k_{270}\, x_{168} - k_{271}\, x_{168}$$

$$\dot{x}_{169} = k_{271}\, x_{168} - k_{272}\, x_{169}$$

$$\dot{x}_{170} = k_{272}\, x_{169} - (k_{273}\, x_{170} - k_{274}\, x_{167}\, x_{31})$$

$$\dot{x}_{171} = k_{275}\, x_{135}\, x_{87} - k_{276}\, x_{171}$$

$$\dot{x}_{172} = -(k_{303}\, x_{172}\, x_{96} - k_{304}\, x_{191})$$

$$\dot{x}_{173} = k_{277}\, x_{138}\, x_{87} - k_{278}\, x_{173}$$

$$\dot{x}_{174} = -(k_{306}\, x_{174}\, x_{96} - k_{307}\, x_{192})$$

$$\dot{x}_{175} = k_{279}\, x_{142}\, x_{87} - k_{280}\, x_{175}$$

$$\dot{x}_{176} = -(k_{309}\, x_{176}\, x_{96} - k_{310}\, x_{193})$$

$$\dot{x}_{177} = k_{281}\, x_{146}\, x_{87} - k_{282}\, x_{177}$$

$$\dot{x}_{178} = -(k_{312}\, x_{178}\, x_{96} - k_{313}\, x_{194})$$

$$\dot{x}_{179} = k_{283}\, x_{137}\, x_{32} - k_{284}\, x_{179} - k_{285}\, x_{179}$$

$$\dot{x}_{180} = k_{285}\, x_{179} - k_{286}\, x_{180}$$

$$\dot{x}_{181} = k_{286}\, x_{180} - k_{287}\, x_{181}$$

$$\dot{x}_{182} = k_{288}\, x_{140}\, x_{32} - k_{289}\, x_{182} - k_{290}\, x_{182}$$

$$\dot{x}_{183} = k_{290}\, x_{182} - k_{291}\, x_{183}$$

$$\dot{x}_{184} = k_{291}\, x_{183} - k_{292}\, x_{184}$$

$$\dot{x}_{185} = k_{293}\, x_{144}\, x_{32} - k_{294}\, x_{185} - k_{295}\, x_{185}$$

$$\dot{x}_{186} = k_{295}\, x_{185} - k_{296}\, x_{186}$$

$$\dot{x}_{187} = k_{296}\, x_{186} - k_{297}\, x_{187}$$

$$\dot{x}_{188} = k_{298}\, x_{148}\, x_{32} - k_{299}\, x_{188} - k_{300}\, x_{188}$$

$$\dot{x}_{189} = k_{300}\, x_{188} - k_{301}\, x_{189}$$

$$\dot{x}_{190} = k_{301}\, x_{189} - k_{302}\, x_{190}$$

$$\dot{x}_{191} = k_{303}\, x_{172}\, x_{96} - k_{304}\, x_{191} - k_{305}\, x_{191}$$

$$\dot{x}_{192} = k_{306}\, x_{174}\, x_{96} - k_{307}\, x_{192} - k_{308}\, x_{192}$$

$$\dot{x}_{193} = k_{309}\, x_{176}\, x_{96} - k_{310}\, x_{193} - k_{311}\, x_{193}$$

$$\dot{x}_{194} = k_{312}\, x_{178}\, x_{96} - k_{313}\, x_{194} - k_{314}\, x_{194}$$

### S3 Smith Insulin/FoxO Signaling

Source model: Smith & Shanley (2013) [3]. 133 state variables, 412 kinetic parameters. Compartment volumes: $k_{83}$ (extracellular), $k_{84}$ (cytoplasm), $k_{85}$ (nucleus), $k_{86}$ (DNA-bound).

The state vector is $x = (x_1, \ldots, x_{133})$; species names are listed in Table S5 and the default kinetic parameters in Table S6. The system of ordinary differential equations is given below.

Table S5: State variables of the Smith Insulin/FoxO Signaling model.

| $i$ | Species | $i$ | Species |
|---|---|---|---|
| $x_{1}$ | NULL | $x_{68}$ | dnabound_Foxo1_Pa0_Pd0_Pe1_pUb0 |
| $x_{2}$ | Ins | $x_{69}$ | cytoplasm_Foxo1_Pa0_Pd0_Pe1_pUb1 |
| $x_{3}$ | InR | $x_{70}$ | nucleus_Foxo1_Pa0_Pd0_Pe1_pUb1 |
| $x_{4}$ | Ins_InR | $x_{71}$ | dnabound_Foxo1_Pa0_Pd0_Pe1_pUb1 |
| $x_{5}$ | Ins_InR_P | $x_{72}$ | cytoplasm_Foxo1_Pa0_Pd1_Pe0_pUb0 |
| $x_{6}$ | Ins_2_InR_P | $x_{73}$ | nucleus_Foxo1_Pa0_Pd1_Pe0_pUb0 |
| $x_{7}$ | cytoplasm_InR | $x_{74}$ | dnabound_Foxo1_Pa0_Pd1_Pe0_pUb0 |
| $x_{8}$ | cytoplasm_Ins_2_InR_P | $x_{75}$ | cytoplasm_Foxo1_Pa0_Pd1_Pe0_pUb1 |
| $x_{9}$ | cytoplasm_Ins_InR_P | $x_{76}$ | nucleus_Foxo1_Pa0_Pd1_Pe0_pUb1 |
| $x_{10}$ | InR_tot | $x_{77}$ | dnabound_Foxo1_Pa0_Pd1_Pe0_pUb1 |
| $x_{11}$ | InR_bound | $x_{78}$ | cytoplasm_Foxo1_Pa0_Pd1_Pe1_pUb0 |
| $x_{12}$ | InR_active | $x_{79}$ | nucleus_Foxo1_Pa0_Pd1_Pe1_pUb0 |
| $x_{13}$ | PTP1B | $x_{80}$ | dnabound_Foxo1_Pa0_Pd1_Pe1_pUb0 |
| $x_{14}$ | IRS1_TyrP_PI3K | $x_{81}$ | cytoplasm_Foxo1_Pa0_Pd1_Pe1_pUb1 |
| $x_{15}$ | PI345P3 | $x_{82}$ | nucleus_Foxo1_Pa0_Pd1_Pe1_pUb1 |
| $x_{16}$ | PIP2 | $x_{83}$ | dnabound_Foxo1_Pa0_Pd1_Pe1_pUb1 |
| $x_{17}$ | PI345P3_mol | $x_{84}$ | cytoplasm_Foxo1_Pa1_Pd0_Pe0_pUb0 |
| $x_{18}$ | PIP2_mol | $x_{85}$ | nucleus_Foxo1_Pa1_Pd0_Pe0_pUb0 |
| $x_{19}$ | Akt | $x_{86}$ | dnabound_Foxo1_Pa1_Pd0_Pe0_pUb0 |
| $x_{20}$ | Akt_P2 | $x_{87}$ | cytoplasm_Foxo1_Pa1_Pd0_Pe0_pUb1 |
| $x_{21}$ | PKC | $x_{88}$ | nucleus_Foxo1_Pa1_Pd0_Pe0_pUb1 |
| $x_{22}$ | PKC_P | $x_{89}$ | dnabound_Foxo1_Pa1_Pd0_Pe0_pUb1 |
| $x_{23}$ | AS160 | $x_{90}$ | cytoplasm_Foxo1_Pa1_Pd0_Pe1_pUb0 |
| $x_{24}$ | AS160_P | $x_{91}$ | nucleus_Foxo1_Pa1_Pd0_Pe1_pUb0 |
| $x_{25}$ | cytoplasm_GLUT4 | $x_{92}$ | dnabound_Foxo1_Pa1_Pd0_Pe1_pUb0 |
| $x_{26}$ | cellsurface_GLUT4 | $x_{93}$ | cytoplasm_Foxo1_Pa1_Pd0_Pe1_pUb1 |
| $x_{27}$ | PTEN | $x_{94}$ | nucleus_Foxo1_Pa1_Pd0_Pe1_pUb1 |
| $x_{28}$ | PP2A | $x_{95}$ | dnabound_Foxo1_Pa1_Pd0_Pe1_pUb1 |
| $x_{29}$ | extracellular_ROS | $x_{96}$ | cytoplasm_Foxo1_Pa1_Pd1_Pe0_pUb0 |
| $x_{30}$ | PTP1B_ox | $x_{97}$ | nucleus_Foxo1_Pa1_Pd1_Pe0_pUb0 |
| $x_{31}$ | PTP1B_plus_PTP1B_ox | $x_{98}$ | dnabound_Foxo1_Pa1_Pd1_Pe0_pUb0 |
| $x_{32}$ | PTEN_ox | $x_{99}$ | cytoplasm_Foxo1_Pa1_Pd1_Pe0_pUb1 |
| $x_{33}$ | PTEN_plus_PTEN_ox | $x_{100}$ | nucleus_Foxo1_Pa1_Pd1_Pe0_pUb1 |
| $x_{34}$ | ROS | $x_{101}$ | dnabound_Foxo1_Pa1_Pd1_Pe0_pUb1 |
| $x_{35}$ | GSH | $x_{102}$ | cytoplasm_Foxo1_Pa1_Pd1_Pe1_pUb0 |
| $x_{36}$ | GSSG | $x_{103}$ | nucleus_Foxo1_Pa1_Pd1_Pe1_pUb0 |
| $x_{37}$ | cytoplasm_SOD2 | $x_{104}$ | dnabound_Foxo1_Pa1_Pd1_Pe1_pUb0 |
| $x_{38}$ | NOX_inact | $x_{105}$ | cytoplasm_Foxo1_Pa1_Pd1_Pe1_pUb1 |
| $x_{39}$ | NOX | $x_{106}$ | nucleus_Foxo1_Pa1_Pd1_Pe1_pUb1 |
| $x_{40}$ | NOX_deact | $x_{107}$ | dnabound_Foxo1_Pa1_Pd1_Pe1_pUb1 |
| $x_{41}$ | NOX_total | $x_{108}$ | Foxo1_Pa0_tot |
| $x_{42}$ | Mt | $x_{109}$ | Foxo1_Pa1_tot |
| $x_{43}$ | IRS1 | $x_{110}$ | Foxo1_Pd0_tot |
| $x_{44}$ | IRS1_TyrP | $x_{111}$ | Foxo1_Pd1_tot |
| $x_{45}$ | IRS1_PolySerP | $x_{112}$ | Foxo1_Pe0_tot |
| $x_{46}$ | IRS1_TyrP_PolySerP | $x_{113}$ | Foxo1_Pe1_tot |
| $x_{47}$ | IRS_total | $x_{114}$ | Foxo1_pUb0_tot |
| $x_{48}$ | PI3K | $x_{115}$ | Foxo1_pUb1_tot |
| $x_{49}$ | JNK_P | $x_{116}$ | cytoplasm_Foxo1_tot |
| $x_{50}$ | IKK_P | $x_{117}$ | nucleus_Foxo1_tot |
| $x_{51}$ | JNK | $x_{118}$ | dnabound_Foxo1_tot |
| $x_{52}$ | JNK_plus_JNK_P | $x_{119}$ | Foxo1_all |
| $x_{53}$ | IKK | $x_{120}$ | nucleus_RNA_InR |
| $x_{54}$ | IKK_plus_IKK_P | $x_{121}$ | cytoplasm_RNA_InR |
| $x_{55}$ | DUSP | $x_{122}$ | nucleus_RNA_SOD2 |
| $x_{56}$ | DUSP_ox | $x_{123}$ | cytoplasm_RNA_SOD2 |
| $x_{57}$ | DUSP_plus_DUSP_ox | $x_{124}$ | E2F1 |
| $x_{58}$ | null | $x_{125}$ | SGK |
| $x_{59}$ | degr_Foxo1 | $x_{126}$ | CDK2 |
| $x_{60}$ | cytoplasm_Foxo1_Pa0_Pd0_Pe0_pUb0 | $x_{127}$ | AMPK |
| $x_{61}$ | nucleus_Foxo1_Pa0_Pd0_Pe0_pUb0 | $x_{128}$ | CBPP300 |
| $x_{62}$ | dnabound_Foxo1_Pa0_Pd0_Pe0_pUb0 | $x_{129}$ | SIRT1 |
| $x_{63}$ | cytoplasm_Foxo1_Pa0_Pd0_Pe0_pUb1 | $x_{130}$ | E3 |
| $x_{64}$ | nucleus_Foxo1_Pa0_Pd0_Pe0_pUb1 | $x_{131}$ | USP7 |
| $x_{65}$ | dnabound_Foxo1_Pa0_Pd0_Pe0_pUb1 | $x_{132}$ | SCF |

| $i$ | Species | $i$ | Species |
|---|---|---|---|
| $x_{66}$ | `cytoplasm_Foxo1_Pa0_Pd0_Pe1_pUb0` | $x_{133}$ | `Proteasome` |
| $x_{67}$ | `nucleus_Foxo1_Pa0_Pd0_Pe1_pUb0` | | |

Table S6: Default kinetic parameters of the Smith Insulin/FoxO Signaling model (values as implemented).

| Param | Value | Param | Value | Param | Value |
|---|---|---|---|---|---|
| $k_{1}$ | 2e-05 | $k_{139}$ | 0.125 | $k_{277}$ | 5e-05 |
| $k_{2}$ | 12072 | $k_{140}$ | 0.00909091 | $k_{278}$ | 1e-06 |
| $k_{3}$ | 1.2e-05 | $k_{141}$ | 5.5 | $k_{279}$ | 1e-06 |
| $k_{4}$ | 90000 | $k_{142}$ | 0.125 | $k_{280}$ | 1e-06 |
| $k_{5}$ | 2500 | $k_{143}$ | 0.125 | $k_{281}$ | 1e-06 |
| $k_{6}$ | 2e-06 | $k_{144}$ | 0.0909091 | $k_{282}$ | 1e-06 |
| $k_{7}$ | 0.0333333 | $k_{145}$ | 0.55 | $k_{283}$ | 1e-06 |
| $k_{8}$ | 0.3 | $k_{146}$ | 0.125 | $k_{284}$ | 5e-05 |
| $k_{9}$ | 0.0021 | $k_{147}$ | 0.125 | $k_{285}$ | 5e-05 |
| $k_{10}$ | 0.00021 | $k_{148}$ | 0.0909091 | $k_{286}$ | 5e-05 |
| $k_{11}$ | 4.61e-06 | $k_{149}$ | 0.55 | $k_{287}$ | 5e-05 |
| $k_{12}$ | 1 | $k_{150}$ | 0.125 | $k_{288}$ | 5e-05 |
| $k_{13}$ | 1 | $k_{151}$ | 0.125 | $k_{289}$ | 5e-05 |
| $k_{14}$ | 8.3e-12 | $k_{152}$ | 0.0003 | $k_{290}$ | 1e-06 |
| $k_{15}$ | 6.4e-14 | $k_{153}$ | 0.0003 | $k_{291}$ | 1e-06 |
| $k_{16}$ | 1.65e-11 | $k_{154}$ | 0.0003 | $k_{292}$ | 1e-06 |
| $k_{17}$ | 6.02e+23 | $k_{155}$ | 0.0003 | $k_{293}$ | 1e-06 |
| $k_{18}$ | 0 | $k_{156}$ | 0.0003 | $k_{294}$ | 1e-06 |
| $k_{19}$ | 0.13145 | $k_{157}$ | 0.0003 | $k_{295}$ | 1e-06 |
| $k_{20}$ | 0.0055 | $k_{158}$ | 0.0003 | $k_{296}$ | 5e-05 |
| $k_{21}$ | 2.7 | $k_{159}$ | 0.0003 | $k_{297}$ | 5e-05 |
| $k_{22}$ | 0.0014 | $k_{160}$ | 0.0003 | $k_{298}$ | 5e-05 |
| $k_{23}$ | 2.5e-05 | $k_{161}$ | 0.0003 | $k_{299}$ | 5e-05 |
| $k_{24}$ | 1.1878e-06 | $k_{162}$ | 0.0003 | $k_{300}$ | 5e-05 |
| $k_{25}$ | 3.5e-05 | $k_{163}$ | 0.0003 | $k_{301}$ | 5e-05 |
| $k_{26}$ | 1.25e-06 | $k_{164}$ | 0.0003 | $k_{302}$ | 1e-06 |
| $k_{27}$ | 0.000333 | $k_{165}$ | 0.0003 | $k_{303}$ | 1e-06 |
| $k_{28}$ | 1e-06 | $k_{166}$ | 0.0003 | $k_{304}$ | 1e-06 |
| $k_{29}$ | 0.015 | $k_{167}$ | 0.0003 | $k_{305}$ | 1e-06 |
| $k_{30}$ | 7.5e-06 | $k_{168}$ | 0.0003 | $k_{306}$ | 1e-06 |
| $k_{31}$ | 0.167 | $k_{169}$ | 0.0003 | $k_{307}$ | 1e-06 |
| $k_{32}$ | 110.88 | $k_{170}$ | 0.0003 | $k_{308}$ | 5e-05 |
| $k_{33}$ | 0.001155 | $k_{171}$ | 0.0003 | $k_{309}$ | 5e-05 |
| $k_{34}$ | 1000 | $k_{172}$ | 0.0003 | $k_{310}$ | 5e-05 |
| $k_{35}$ | 200 | $k_{173}$ | 0.0003 | $k_{311}$ | 5e-05 |
| $k_{36}$ | 0.08 | $k_{174}$ | 0.0003 | $k_{312}$ | 5e-05 |
| $k_{37}$ | 0.005 | $k_{175}$ | 0.0003 | $k_{313}$ | 5e-05 |
| $k_{38}$ | 0.00027 | $k_{176}$ | 0.0003 | $k_{314}$ | 1e-06 |
| $k_{39}$ | 0.002 | $k_{177}$ | 0.0003 | $k_{315}$ | 1e-06 |
| $k_{40}$ | 2e-05 | $k_{178}$ | 0.0003 | $k_{316}$ | 1e-06 |
| $k_{41}$ | 0.001 | $k_{179}$ | 0.0003 | $k_{317}$ | 1e-06 |
| $k_{42}$ | 0.25 | $k_{180}$ | 0.0003 | $k_{318}$ | 1e-06 |
| $k_{43}$ | 0.001 | $k_{181}$ | 0.0003 | $k_{319}$ | 1e-06 |
| $k_{44}$ | 450 | $k_{182}$ | 0.0003 | $k_{320}$ | 1e-06 |
| $k_{45}$ | 0.12 | $k_{183}$ | 0.0003 | $k_{321}$ | 1e-06 |
| $k_{46}$ | 180 | $k_{184}$ | 0.0003 | $k_{322}$ | 1e-06 |
| $k_{47}$ | 4.81 | $k_{185}$ | 0.0003 | $k_{323}$ | 1e-06 |
| $k_{48}$ | 740000000 | $k_{186}$ | 0.0003 | $k_{324}$ | 1e-06 |
| $k_{49}$ | 6.5e-09 | $k_{187}$ | 0.0003 | $k_{325}$ | 1e-06 |
| $k_{50}$ | 2 | $k_{188}$ | 0.0003 | $k_{326}$ | 2.2e-05 |
| $k_{51}$ | 0.05 | $k_{189}$ | 0.0003 | $k_{327}$ | 2.2e-05 |
| $k_{52}$ | 0 | $k_{190}$ | 0.0003 | $k_{328}$ | 2.2e-05 |
| $k_{53}$ | 0 | $k_{191}$ | 0.0003 | $k_{329}$ | 2.2e-05 |
| $k_{54}$ | 1000 | $k_{192}$ | 0.0003 | $k_{330}$ | 2.2e-05 |
| $k_{55}$ | 5.8 | $k_{193}$ | 0.0003 | $k_{331}$ | 2.2e-05 |
| $k_{56}$ | 8.75e-05 | $k_{194}$ | 0.0003 | $k_{332}$ | 3e-06 |
| $k_{57}$ | 2.8e-06 | $k_{195}$ | 0.0003 | $k_{333}$ | 3e-06 |
| $k_{58}$ | 2.6e-06 | $k_{196}$ | 0.0003 | $k_{334}$ | 3e-06 |
| $k_{59}$ | 1.55 | $k_{197}$ | 0.0003 | $k_{335}$ | 3e-06 |
| $k_{60}$ | 90000 | $k_{198}$ | 0.0003 | $k_{336}$ | 3e-06 |
| $k_{61}$ | 602000000 | $k_{199}$ | 0.0003 | $k_{337}$ | 3e-06 |
| $k_{62}$ | 0.00022 | $k_{200}$ | 1e-06 | $k_{338}$ | 6.6e-05 |
| $k_{63}$ | 3 | $k_{201}$ | 1e-06 | $k_{339}$ | 6.6e-05 |
| $k_{64}$ | 100 | $k_{202}$ | 1e-06 | $k_{340}$ | 6.6e-05 |
| $k_{65}$ | 260 | $k_{203}$ | 1e-06 | $k_{341}$ | 6.6e-05 |
| $k_{66}$ | 0.001 | $k_{204}$ | 1e-06 | $k_{342}$ | 6.6e-05 |
| $k_{67}$ | 0.01 | $k_{205}$ | 1e-06 | $k_{343}$ | 6.6e-05 |

| Param | Value | Param | Value | Param | Value |
|---|---|---|---|---|---|
| $k_{68}$ | 0.87 | $k_{206}$ | 1e-06 | $k_{344}$ | 0.0001 |
| $k_{69}$ | 6.95 | $k_{207}$ | 1e-06 | $k_{345}$ | 0.0001 |
| $k_{70}$ | 100 | $k_{208}$ | 1e-06 | $k_{346}$ | 0.0001 |
| $k_{71}$ | 100 | $k_{209}$ | 1e-06 | $k_{347}$ | 0.0001 |
| $k_{72}$ | 5e-05 | $k_{210}$ | 1e-06 | $k_{348}$ | 0.0001 |
| $k_{73}$ | 5e-07 | $k_{211}$ | 1e-06 | $k_{349}$ | 0.0001 |
| $k_{74}$ | 5e-05 | $k_{212}$ | 1e-06 | $k_{350}$ | 0.0001 |
| $k_{75}$ | 5e-07 | $k_{213}$ | 1e-06 | $k_{351}$ | 0.0001 |
| $k_{76}$ | 5 | $k_{214}$ | 1e-06 | $k_{352}$ | 0.24 |
| $k_{77}$ | 0.0006 | $k_{215}$ | 1e-06 | $k_{353}$ | 0.95 |
| $k_{78}$ | 0.0004 | $k_{216}$ | 1e-06 | $k_{354}$ | 0.24 |
| $k_{79}$ | 0 | $k_{217}$ | 1e-06 | $k_{355}$ | 0.95 |
| $k_{80}$ | 2 | $k_{218}$ | 1e-06 | $k_{356}$ | 0.24 |
| $k_{81}$ | 3 | $k_{219}$ | 1e-06 | $k_{357}$ | 0.95 |
| $k_{82}$ | 8.3e-12 | $k_{220}$ | 1e-06 | $k_{358}$ | 0.24 |
| $k_{83}$ | 6.4e-14 | $k_{221}$ | 1e-06 | $k_{359}$ | 0.95 |
| $k_{84}$ | 1.65e-11 | $k_{222}$ | 1e-06 | $k_{360}$ | 0.24 |
| $k_{85}$ | 5e-13 | $k_{223}$ | 1e-06 | $k_{361}$ | 0.95 |
| $k_{86}$ | 1e-13 | $k_{224}$ | 5e-05 | $k_{362}$ | 0.24 |
| $k_{87}$ | 0.0055 | $k_{225}$ | 5e-05 | $k_{363}$ | 0.95 |
| $k_{88}$ | 0.181818 | $k_{226}$ | 5e-05 | $k_{364}$ | 0.24 |
| $k_{89}$ | 0.055 | $k_{227}$ | 5e-05 | $k_{365}$ | 0.95 |
| $k_{90}$ | 0.25 | $k_{228}$ | 5e-05 | $k_{366}$ | 0.24 |
| $k_{91}$ | 0.125 | $k_{229}$ | 5e-05 | $k_{367}$ | 0.95 |
| $k_{92}$ | 0.181818 | $k_{230}$ | 5e-05 | $k_{368}$ | 0.24 |
| $k_{93}$ | 0.055 | $k_{231}$ | 5e-05 | $k_{369}$ | 0.95 |
| $k_{94}$ | 0.25 | $k_{232}$ | 5e-05 | $k_{370}$ | 0.24 |
| $k_{95}$ | 0.125 | $k_{233}$ | 5e-05 | $k_{371}$ | 0.95 |
| $k_{96}$ | 1.81818 | $k_{234}$ | 5e-05 | $k_{372}$ | 0.24 |
| $k_{97}$ | 0.0055 | $k_{235}$ | 5e-05 | $k_{373}$ | 0.95 |
| $k_{98}$ | 0.25 | $k_{236}$ | 1e-06 | $k_{374}$ | 0.24 |
| $k_{99}$ | 0.125 | $k_{237}$ | 1e-06 | $k_{375}$ | 0.95 |
| $k_{100}$ | 1.81818 | $k_{238}$ | 1e-06 | $k_{376}$ | 0.24 |
| $k_{101}$ | 0.0055 | $k_{239}$ | 1e-06 | $k_{377}$ | 0.95 |
| $k_{102}$ | 0.25 | $k_{240}$ | 1e-06 | $k_{378}$ | 0.24 |
| $k_{103}$ | 0.125 | $k_{241}$ | 1e-06 | $k_{379}$ | 0.95 |
| $k_{104}$ | 0.0909091 | $k_{242}$ | 1e-06 | $k_{380}$ | 0.24 |
| $k_{105}$ | 0.55 | $k_{243}$ | 1e-06 | $k_{381}$ | 0.95 |
| $k_{106}$ | 0.25 | $k_{244}$ | 1e-06 | $k_{382}$ | 0.24 |
| $k_{107}$ | 0.125 | $k_{245}$ | 1e-06 | $k_{383}$ | 0.95 |
| $k_{108}$ | 0.0909091 | $k_{246}$ | 1e-06 | $k_{384}$ | 5 |
| $k_{109}$ | 0.55 | $k_{247}$ | 1e-06 | $k_{385}$ | 0.22 |
| $k_{110}$ | 0.25 | $k_{248}$ | 5e-05 | $k_{386}$ | 5.622 |
| $k_{111}$ | 0.125 | $k_{249}$ | 5e-05 | $k_{387}$ | 2.46 |
| $k_{112}$ | 0.909091 | $k_{250}$ | 5e-05 | $k_{388}$ | 0.0044 |
| $k_{113}$ | 0.055 | $k_{251}$ | 5e-05 | $k_{389}$ | 15 |
| $k_{114}$ | 0.25 | $k_{252}$ | 5e-05 | $k_{390}$ | 0.22 |
| $k_{115}$ | 0.125 | $k_{253}$ | 5e-05 | $k_{391}$ | 5.622 |
| $k_{116}$ | 0.909091 | $k_{254}$ | 5e-05 | $k_{392}$ | 1.23 |
| $k_{117}$ | 0.055 | $k_{255}$ | 5e-05 | $k_{393}$ | 0.0019 |
| $k_{118}$ | 0.25 | $k_{256}$ | 5e-05 | $k_{394}$ | 0 |
| $k_{119}$ | 0.125 | $k_{257}$ | 5e-05 | $k_{395}$ | 0 |
| $k_{120}$ | 0.0181818 | $k_{258}$ | 5e-05 | $k_{396}$ | 0 |
| $k_{121}$ | 0.55 | $k_{259}$ | 5e-05 | $k_{397}$ | 3.0303e+12 |
| $k_{122}$ | 0.125 | $k_{260}$ | 1e-06 | $k_{398}$ | 0 |
| $k_{123}$ | 0.125 | $k_{261}$ | 1e-06 | $k_{399}$ | 100000 |
| $k_{124}$ | 0.0181818 | $k_{262}$ | 1e-06 | $k_{400}$ | 10000 |
| $k_{125}$ | 0.55 | $k_{263}$ | 1e-06 | $k_{401}$ | 201000 |
| $k_{126}$ | 0.125 | $k_{264}$ | 1e-06 | $k_{402}$ | 100000 |
| $k_{127}$ | 0.125 | $k_{265}$ | 1e-06 | $k_{403}$ | 100000 |
| $k_{128}$ | 0.181818 | $k_{266}$ | 1e-06 | $k_{404}$ | 20000 |
| $k_{129}$ | 0.055 | $k_{267}$ | 1e-06 | $k_{405}$ | 96000 |
| $k_{130}$ | 0.125 | $k_{268}$ | 1e-06 | $k_{406}$ | 4000 |
| $k_{131}$ | 0.125 | $k_{269}$ | 1e-06 | $k_{407}$ | 100000 |
| $k_{132}$ | 0.181818 | $k_{270}$ | 1e-06 | $k_{408}$ | 100 |
| $k_{133}$ | 0.055 | $k_{271}$ | 1e-06 | $k_{409}$ | 100 |
| $k_{134}$ | 0.125 | $k_{272}$ | 5e-05 | $k_{410}$ | 16000 |
| $k_{135}$ | 0.125 | $k_{273}$ | 5e-05 | $k_{411}$ | 2000 |
| $k_{136}$ | 0.00909091 | $k_{274}$ | 5e-05 | $k_{412}$ | 100000 |
| $k_{137}$ | 5.5 | $k_{275}$ | 5e-05 | | |
| $k_{138}$ | 0.125 | $k_{276}$ | 5e-05 | | |

$$\dot{x}_1 = 0$$

$$\dot{x}_2 = 0$$

$$\dot{x}_3 = (-k_1\, k_{395}\, k_{82}\, x_3\, k_{83} + k_2\, x_4\, k_{83} + k_{83}\, k_6\, x_{13}\, k_{84}\, x_5 - k_7\, x_3\, k_{83} + k_8\, x_7\, k_{84})/k_{83}$$

$$\dot{x}_4 = (k_1\, k_{395}\, k_{82}\, x_3\, k_{83} - k_2\, x_4\, k_{83} - k_5\, x_4\, k_{83})/k_{83}$$

$$\dot{x}_5 = (k_5\, x_4\, k_{83} - k_3\, k_{395}\, k_{82}\, x_5\, k_{83} + k_4\, x_6\, k_{83} - k_{83}\, k_6\, x_{13}\, k_{84}\, x_5 - k_9\, x_5\, k_{83} + k_{10}\, x_9\, k_{84})/k_{83}$$

$$\dot{x}_6 = (k_3\, k_{395}\, k_{82}\, x_5\, k_{83} - k_4\, x_6\, k_{83} - k_9\, x_6\, k_{83} + k_{10}\, x_8\, k_{84})/k_{83}$$

$$\dot{x}_7 = (k_7\, x_3\, k_{83} - k_8\, x_7\, k_{84} + k_{11}\, x_{13}\, k_{84}\, x_8\, k_{84} + k_{11}\, x_{13}\, k_{84}\, x_9\, k_{84} + x_{121}\, k_{84}\, k_{387} - x_7\, k_{84}\, k_{388})/k_{84}$$

$$\dot{x}_8 = (k_9\, x_6\, k_{83} - k_{10}\, x_8\, k_{84} - k_{11}\, x_{13}\, k_{84}\, x_8\, k_{84})/k_{84}$$

$$\dot{x}_9 = (k_9\, x_5\, k_{83} - k_{10}\, x_9\, k_{84} - k_{11}\, x_{13}\, k_{84}\, x_9\, k_{84})/k_{84}$$

$$\dot{x}_{10} = 0$$

$$\dot{x}_{11} = 0$$

$$\dot{x}_{12} = 0$$

$$\dot{x}_{13} = (-k_{36}\, x_{13}\, k_{84}\, x_{34}\, k_{84} + k_{37}\, x_{30}\, k_{84}\, x_{35}\, k_{84})/k_{84}$$

$$\dot{x}_{14} = (k_{13}\, k_{58}\, x_{44}\, k_{84}\, x_{48}\, k_{84} - k_{13}\, k_{59}\, x_{14}\, k_{84})/k_{84}$$

$$\dot{x}_{15} = ((k_{19} + k_{20}\, x_{14}\, k_{84})\, x_{16}\, k_{84} - (k_{21} + k_{22}\, x_{27}\, k_{84})\, x_{15}\, k_{84})/k_{84}$$

$$\dot{x}_{16} = (-(k_{19} + k_{20}\, x_{14}\, k_{84})\, x_{16}\, k_{84} + (k_{21} + k_{22}\, x_{27}\, k_{84})\, x_{15}\, k_{84})/k_{84}$$

$$\dot{x}_{17} = 0$$

$$\dot{x}_{18} = 0$$

$$\dot{x}_{19} = (-k_{23}\, x_{19}\, k_{84}\, pw + k_{24}\, x_{28}\, k_{84}\, x_{20}\, k_{84})/k_{84}$$

$$\dot{x}_{20} = (k_{23}\, x_{19}\, k_{84}\, pw - k_{24}\, x_{28}\, k_{84}\, x_{20}\, k_{84})/k_{84}$$

$$\dot{x}_{21} = (-k_{25}\, x_{21}\, k_{84}\, pw + k_{26}\, x_{28}\, k_{84}\, x_{22}\, k_{84})/k_{84}$$

$$\dot{x}_{22} = (k_{25}\, x_{21}\, k_{84}\, pw - k_{26}\, x_{28}\, k_{84}\, x_{22}\, k_{84})/k_{84}$$

$$\dot{x}_{23} = (-k_{27}\, x_{20}\, k_{84}\, x_{23}\, k_{84} + k_{28}\, x_{28}\, k_{84}\, x_{24}\, k_{84})/k_{84}$$

$$\dot{x}_{24} = (k_{27}\, x_{20}\, k_{84}\, x_{23}\, k_{84} - k_{28}\, x_{28}\, k_{84}\, x_{24}\, k_{84})/k_{84}$$

$$\dot{x}_{25} = (-(k_{29} + k_{30}\, x_{24}\, k_{84})\, x_{25}\, k_{84} + k_{31}\, x_{26}\, k_{83})/k_{84}$$

$$\dot{x}_{26} = ((k_{29} + k_{30}\, x_{24}\, k_{84})\, x_{25}\, k_{84} - k_{31}\, x_{26}\, k_{83})/k_{83}$$

$$\dot{x}_{27} = (-k_{38}\, x_{27}\, k_{84}\, x_{34}\, k_{84} + k_{39}\, x_{32}\, k_{84}\, x_{35}\, k_{84})/k_{84}$$

$$\dot{x}_{28} = 0$$

$$\dot{x}_{29} = 0$$

$$\dot{x}_{30} = (k_{36}\, x_{13}\, k_{84}\, x_{34}\, k_{84} - k_{37}\, x_{30}\, k_{84}\, x_{35}\, k_{84})/k_{84}$$

$$\dot{x}_{31} = 0$$

$$\dot{x}_{32} = (k_{38}\, x_{27}\, k_{84}\, x_{34}\, k_{84} - k_{39}\, x_{32}\, k_{84}\, x_{35}\, k_{84})/k_{84}$$

$$\dot{x}_{33} = 0$$

$$\dot{x}_{34} = (k_{44}\,x_{39}\,k_{84} - k_{45}\,x_{34}\,k_{84}\,x_{37}\,k_{84} + k_{46}\,k_{397}\,k_{84} + k_{48}\,k_{49}\,k_{396}\,k_{82} - k_{48}\,k_{49}\,k_{82}\,x_{34}\,k_{84})/k_{84}$$

$$\dot{x}_{35} = (-k_{51}\,x_{35}\,k_{84}\,x_{34}\,k_{84} + k_{50}\,x_{36}\,k_{84})/k_{84}$$

$$\dot{x}_{36} = (k_{51}\,x_{35}\,k_{84}\,x_{34}\,k_{84} - k_{50}\,x_{36}\,k_{84})/k_{84}$$

$$\dot{x}_{37} = (x_{123}\,k_{84}\,k_{392} - x_{37}\,k_{84}\,k_{393})/k_{84}$$

$$\dot{x}_{38} = (-k_{40}\,x_{38}\,k_{84}\,k_{395}\,k_{82} + k_{42}\,x_{39}\,k_{84} + k_{43}\,x_{40}\,k_{84}\,x_{40}\,k_{84})/k_{84}$$

$$\dot{x}_{39} = (k_{40}\,x_{38}\,k_{84}\,k_{395}\,k_{82} - k_{41}\,x_{39}\,k_{84}\,x_{39}\,k_{84} - k_{42}\,x_{39}\,k_{84})/k_{84}$$

$$\dot{x}_{40} = (k_{41}\,x_{39}\,k_{84}\,x_{39}\,k_{84} - k_{43}\,x_{40}\,k_{84}\,x_{40}\,k_{84})/k_{84}$$

$$\dot{x}_{41} = 0$$

$$\dot{x}_{42} = 0$$

$$\begin{aligned}
\dot{x}_{43} = (&-k_{13}\,k_{55}\,x_{43}\,k_{84}\,(x_6\,k_{83} + x_5\,k_{83})/k_{60} + k_{13}\,k_{56}\,x_{13}\,k_{84}\,x_{44}\,k_{84} - k_{13}\,k_{62}\,x_{43}\,k_{84}\,x_{22}\,k_{84} + k_{13}\,k_{57}\,x_{28}\,k_{84}\,x_{45}\,k_{84} \\
&+ k_{65} - x_{43}\,k_{84}\,k_{66} - k_{68}\,x_{43}\,k_{84}\,x_{50}\,k_{84}/(k_{70} + x_{43}\,k_{84}) - k_{69}\,x_{43}\,k_{84}\,x_{49}\,k_{84}/(k_{71} + x_{43}\,k_{84}))/k_{84}
\end{aligned}$$

$$\begin{aligned}
\dot{x}_{44} = (&k_{13}\,k_{55}\,x_{43}\,k_{84}\,(x_6\,k_{83} + x_5\,k_{83})/k_{60} - k_{13}\,k_{56}\,x_{13}\,k_{84}\,x_{44}\,k_{84} - k_{13}\,k_{62}\,x_{44}\,k_{84}\,x_{22}\,k_{84} + k_{13}\,k_{57}\,x_{28}\,k_{84}\,x_{46}\,k_{84} \\
&- k_{13}\,k_{58}\,x_{44}\,k_{84}\,x_{48}\,k_{84} + k_{13}\,k_{59}\,x_{14}\,k_{84} - x_{44}\,k_{84}\,k_{66})/k_{84}
\end{aligned}$$

$$\begin{aligned}
\dot{x}_{45} = (&k_{13}\,k_{62}\,x_{43}\,k_{84}\,x_{22}\,k_{84} - k_{13}\,k_{57}\,x_{28}\,k_{84}\,x_{45}\,k_{84} - x_{45}\,k_{84}\,k_{67} \\
&+ k_{68}\,x_{43}\,k_{84}\,x_{50}\,k_{84}/(k_{70} + x_{43}\,k_{84}) + k_{69}\,x_{43}\,k_{84}\,x_{49}\,k_{84}/(k_{71} + x_{43}\,k_{84}))/k_{84}
\end{aligned}$$

$$\dot{x}_{46} = (k_{13}\,k_{62}\,x_{44}\,k_{84}\,x_{22}\,k_{84} - k_{13}\,k_{57}\,x_{28}\,k_{84}\,x_{46}\,k_{84} - x_{46}\,k_{84}\,k_{67})/k_{84}$$

$$\dot{x}_{47} = 0$$

$$\dot{x}_{48} = (-k_{13}\,k_{58}\,x_{44}\,k_{84}\,x_{48}\,k_{84} + k_{13}\,k_{59}\,x_{14}\,k_{84})/k_{84}$$

$$\dot{x}_{49} = (k_{72}\,k_{76}\,x_{51}\,k_{84}\,x_{34}\,k_{84} - k_{73}\,x_{49}\,k_{84}\,x_{55}\,k_{84})/k_{84}$$

$$\dot{x}_{50} = (k_{74}\,x_{53}\,k_{84}\,x_{34}\,k_{84} - k_{75}\,x_{50}\,k_{84}\,x_{55}\,k_{84})/k_{84}$$

$$\dot{x}_{51} = (-k_{72}\,k_{76}\,x_{51}\,k_{84}\,x_{34}\,k_{84} + k_{73}\,x_{49}\,k_{84}\,x_{55}\,k_{84})/k_{84}$$

$$\dot{x}_{52} = 0$$

$$\dot{x}_{53} = (-k_{74}\,x_{53}\,k_{84}\,x_{34}\,k_{84} + k_{75}\,x_{50}\,k_{84}\,x_{55}\,k_{84})/k_{84}$$

$$\dot{x}_{54} = 0$$

$$\dot{x}_{55} = (-k_{77}\,x_{55}\,k_{84}\,x_{34}\,k_{84} + k_{78}\,x_{56}\,k_{84}\,x_{35}\,k_{84})/k_{84}$$

$$\dot{x}_{56} = (k_{77}\,x_{55}\,k_{84}\,x_{34}\,k_{84} - k_{78}\,x_{56}\,k_{84}\,x_{35}\,k_{84})/k_{84}$$

$$\dot{x}_{57} = 0$$

$$\dot{x}_{58} = 0$$

$$\begin{aligned}
\dot{x}_{59} = (&x_{63}\,k_{84}\,x_{133}\,k_{84}\,k_{344} + x_{69}\,k_{84}\,x_{133}\,k_{84}\,k_{345} + x_{75}\,k_{84}\,x_{133}\,k_{84}\,k_{346} + x_{81}\,k_{84}\,x_{133}\,k_{84}\,k_{347} + x_{87}\,k_{84}\,x_{133}\,k_{84}\,k_{348} \\
&+ x_{93}\,k_{84}\,x_{133}\,k_{84}\,k_{349} + x_{99}\,k_{84}\,x_{133}\,k_{84}\,k_{350} + x_{105}\,k_{84}\,x_{133}\,k_{84}\,k_{351})/k_{84}
\end{aligned}$$

$$\begin{aligned}
\dot{x}_{60} = (&x_{124}\,k_{84}\,k_{87} - x_{60}\,k_{84}\,k_{88} + x_{61}\,k_{85}\,k_{89} - x_{60}\,k_{84}\,x_{20}\,k_{84}\,k_{152} - x_{60}\,k_{84}\,x_{125}\,k_{84}\,k_{176} + x_{84}\,k_{84}\,x_{28}\,k_{84}\,k_{200} \\
&- x_{60}\,k_{84}\,x_{50}\,k_{84}\,k_{81}\,k_{224} + x_{72}\,k_{84}\,x_{28}\,k_{84}\,k_{236} - x_{60}\,k_{84}\,x_{49}\,k_{84}\,k_{80}\,k_{272} + x_{66}\,k_{84}\,x_{28}\,k_{84}\,k_{278} \\
&- x_{60}\,k_{84}\,x_{132}\,k_{84}\,k_{320})/k_{84}
\end{aligned}$$

$$\begin{aligned}
\dot{x}_{61} = (&x_{60}\,k_{84}\,k_{88} - x_{61}\,k_{85}\,k_{89} - x_{61}\,k_{85}\,k_{90} + x_{62}\,k_{86}\,k_{91} - x_{61}\,k_{85}\,x_{20}\,k_{84}\,k_{153} - x_{61}\,k_{85}\,x_{125}\,k_{84}\,k_{177} \\
&+ x_{85}\,k_{85}\,x_{28}\,k_{84}\,k_{201} - x_{61}\,k_{85}\,x_{50}\,k_{84}\,k_{81}\,k_{225} + x_{73}\,k_{85}\,x_{28}\,k_{84}\,k_{237} - x_{61}\,k_{85}\,x_{49}\,k_{84}\,k_{80}\,k_{273} + x_{67}\,k_{85}\,x_{28}\,k_{84}\,k_{279} \\
&- x_{61}\,k_{85}\,x_{132}\,k_{84}\,k_{321})/k_{85}
\end{aligned}$$

$$\begin{aligned}
\dot{x}_{62} = (&x_{61}\,k_{85}\,k_{90} - x_{62}\,k_{86}\,k_{91} - x_{62}\,k_{86}\,x_{20}\,k_{84}\,k_{154} - x_{62}\,k_{86}\,x_{125}\,k_{84}\,k_{178} + x_{86}\,k_{86}\,x_{28}\,k_{84}\,k_{202} - x_{62}\,k_{86}\,x_{50}\,k_{84}\,k_{81}\,k_{226} \\
&+ x_{74}\,k_{86}\,x_{28}\,k_{84}\,k_{238} - x_{62}\,k_{86}\,x_{49}\,k_{84}\,k_{80}\,k_{274} + x_{68}\,k_{86}\,x_{28}\,k_{84}\,k_{280} - x_{62}\,k_{86}\,x_{132}\,k_{84}\,k_{322})/k_{86}
\end{aligned}$$

$$\begin{aligned}
\dot{x}_{63} = (&-x_{63}\,k_{84}\,k_{92} + x_{64}\,k_{85}\,k_{93} - x_{63}\,k_{84}\,x_{20}\,k_{84}\,k_{155} - x_{63}\,k_{84}\,x_{125}\,k_{84}\,k_{179} + x_{87}\,k_{84}\,x_{28}\,k_{84}\,k_{203} - x_{63}\,k_{84}\,x_{50}\,k_{84}\,k_{81}\,k_{227} \\
&+ x_{75}\,k_{84}\,x_{28}\,k_{84}\,k_{239} - x_{63}\,k_{84}\,x_{49}\,k_{84}\,k_{80}\,k_{275} + x_{69}\,k_{84}\,x_{28}\,k_{84}\,k_{281} + x_{60}\,k_{84}\,x_{132}\,k_{84}\,k_{320} - x_{63}\,k_{84}\,x_{133}\,k_{84}\,k_{344})/k_{84}
\end{aligned}$$

$$\begin{aligned}
\dot{x}_{64} = (&x_{63}\,k_{84}\,k_{92} - x_{64}\,k_{85}\,k_{93} - x_{64}\,k_{85}\,k_{94} + x_{65}\,k_{86}\,k_{95} - x_{64}\,k_{85}\,x_{20}\,k_{84}\,k_{156} - x_{64}\,k_{85}\,x_{125}\,k_{84}\,k_{180} \\
&+ x_{88}\,k_{85}\,x_{28}\,k_{84}\,k_{204} - x_{64}\,k_{85}\,x_{50}\,k_{84}\,k_{81}\,k_{228} + x_{76}\,k_{85}\,x_{28}\,k_{84}\,k_{240} - x_{64}\,k_{85}\,x_{49}\,k_{84}\,k_{80}\,k_{276} + x_{70}\,k_{85}\,x_{28}\,k_{84}\,k_{282} \\
&+ x_{61}\,k_{85}\,x_{132}\,k_{84}\,k_{321})/k_{85}
\end{aligned}$$

$$\begin{aligned}
\dot{x}_{65} = (&x_{64}\,k_{85}\,k_{94} - x_{65}\,k_{86}\,k_{95} - x_{65}\,k_{86}\,x_{20}\,k_{84}\,k_{157} - x_{65}\,k_{86}\,x_{125}\,k_{84}\,k_{181} + x_{89}\,k_{86}\,x_{28}\,k_{84}\,k_{205} - x_{65}\,k_{86}\,x_{50}\,k_{84}\,k_{81}\,k_{229} \\
&+ x_{77}\,k_{86}\,x_{28}\,k_{84}\,k_{241} - x_{65}\,k_{86}\,x_{49}\,k_{84}\,k_{80}\,k_{277} + x_{71}\,k_{86}\,x_{28}\,k_{84}\,k_{283} + x_{62}\,k_{86}\,x_{132}\,k_{84}\,k_{322})/k_{86}
\end{aligned}$$

$$\begin{aligned}
\dot{x}_{66} = (&-x_{66}\,k_{84}\,k_{96} + x_{67}\,k_{85}\,k_{97} - x_{66}\,k_{84}\,x_{20}\,k_{84}\,k_{158} - x_{66}\,k_{84}\,x_{125}\,k_{84}\,k_{182} + x_{90}\,k_{84}\,x_{28}\,k_{84}\,k_{206} - x_{66}\,k_{84}\,x_{50}\,k_{84}\,k_{81}\,k_{230} \\
&+ x_{78}\,k_{84}\,x_{28}\,k_{84}\,k_{242} + x_{60}\,k_{84}\,x_{49}\,k_{84}\,k_{80}\,k_{272} - x_{66}\,k_{84}\,x_{28}\,k_{84}\,k_{278} - x_{66}\,k_{84}\,x_{132}\,k_{84}\,k_{323})/k_{84}
\end{aligned}$$

$$\begin{aligned}
\dot{x}_{67} = (&x_{66}\,k_{84}\,k_{96} - x_{67}\,k_{85}\,k_{97} - x_{67}\,k_{85}\,k_{98} + x_{68}\,k_{86}\,k_{99} - x_{67}\,k_{85}\,x_{20}\,k_{84}\,k_{159} - x_{67}\,k_{85}\,x_{125}\,k_{84}\,k_{183} \\
&+ x_{91}\,k_{85}\,x_{28}\,k_{84}\,k_{207} - x_{67}\,k_{85}\,x_{50}\,k_{84}\,k_{81}\,k_{231} + x_{79}\,k_{85}\,x_{28}\,k_{84}\,k_{243} + x_{61}\,k_{85}\,x_{49}\,k_{84}\,k_{80}\,k_{273} - x_{67}\,k_{85}\,x_{28}\,k_{84}\,k_{279} \\
&- x_{67}\,k_{85}\,x_{132}\,k_{84}\,k_{324})/k_{85}
\end{aligned}$$

$$\begin{aligned}
\dot{x}_{68} = (&x_{67}\,k_{85}\,k_{98} - x_{68}\,k_{86}\,k_{99} - x_{68}\,k_{86}\,x_{20}\,k_{84}\,k_{160} - x_{68}\,k_{86}\,x_{125}\,k_{84}\,k_{184} + x_{92}\,k_{86}\,x_{28}\,k_{84}\,k_{208} - x_{68}\,k_{86}\,x_{50}\,k_{84}\,k_{81}\,k_{232} \\
&+ x_{80}\,k_{86}\,x_{28}\,k_{84}\,k_{244} + x_{62}\,k_{86}\,x_{49}\,k_{84}\,k_{80}\,k_{274} - x_{68}\,k_{86}\,x_{28}\,k_{84}\,k_{280} - x_{68}\,k_{86}\,x_{132}\,k_{84}\,k_{325})/k_{86}
\end{aligned}$$

$$\begin{aligned}
\dot{x}_{69} = (&-x_{69}\,k_{84}\,k_{100} + x_{70}\,k_{85}\,k_{101} - x_{69}\,k_{84}\,x_{20}\,k_{84}\,k_{161} - x_{69}\,k_{84}\,x_{125}\,k_{84}\,k_{185} + x_{93}\,k_{84}\,x_{28}\,k_{84}\,k_{209} - x_{69}\,k_{84}\,x_{50}\,k_{84}\,k_{81}\,k_{233} \\
&+ x_{81}\,k_{84}\,x_{28}\,k_{84}\,k_{245} + x_{63}\,k_{84}\,x_{49}\,k_{84}\,k_{80}\,k_{275} - x_{69}\,k_{84}\,x_{28}\,k_{84}\,k_{281} + x_{66}\,k_{84}\,x_{132}\,k_{84}\,k_{323} - x_{69}\,k_{84}\,x_{133}\,k_{84}\,k_{345})/k_{84}
\end{aligned}$$

$$\begin{aligned}
\dot{x}_{70} = (&x_{69}\,k_{84}\,k_{100} - x_{70}\,k_{85}\,k_{101} - x_{70}\,k_{85}\,k_{102} + x_{71}\,k_{86}\,k_{103} - x_{70}\,k_{85}\,x_{20}\,k_{84}\,k_{162} - x_{70}\,k_{85}\,x_{125}\,k_{84}\,k_{186} \\
&+ x_{94}\,k_{85}\,x_{28}\,k_{84}\,k_{210} - x_{70}\,k_{85}\,x_{50}\,k_{84}\,k_{81}\,k_{234} + x_{82}\,k_{85}\,x_{28}\,k_{84}\,k_{246} + x_{64}\,k_{85}\,x_{49}\,k_{84}\,k_{80}\,k_{276} - x_{70}\,k_{85}\,x_{28}\,k_{84}\,k_{282} \\
&+ x_{67}\,k_{85}\,x_{132}\,k_{84}\,k_{324})/k_{85}
\end{aligned}$$

$$\begin{aligned}
\dot{x}_{71} = (&x_{70}\,k_{85}\,k_{102} - x_{71}\,k_{86}\,k_{103} - x_{71}\,k_{86}\,x_{20}\,k_{84}\,k_{163} - x_{71}\,k_{86}\,x_{125}\,k_{84}\,k_{187} + x_{95}\,k_{86}\,x_{28}\,k_{84}\,k_{211} - x_{71}\,k_{86}\,x_{50}\,k_{84}\,k_{81}\,k_{235} \\
&+ x_{83}\,k_{86}\,x_{28}\,k_{84}\,k_{247} + x_{65}\,k_{86}\,x_{49}\,k_{84}\,k_{80}\,k_{277} - x_{71}\,k_{86}\,x_{28}\,k_{84}\,k_{283} + x_{68}\,k_{86}\,x_{132}\,k_{84}\,k_{325})/k_{86}
\end{aligned}$$

$$\begin{aligned}
\dot{x}_{72} = (&-x_{72}\,k_{84}\,k_{104} + x_{73}\,k_{85}\,k_{105} - x_{72}\,k_{84}\,x_{20}\,k_{84}\,k_{164} - x_{72}\,k_{84}\,x_{125}\,k_{84}\,k_{188} + x_{96}\,k_{84}\,x_{28}\,k_{84}\,k_{212} + x_{60}\,k_{84}\,x_{50}\,k_{84}\,k_{81}\,k_{224} \\
&- x_{72}\,k_{84}\,x_{28}\,k_{84}\,k_{236} - x_{72}\,k_{84}\,x_{49}\,k_{84}\,k_{80}\,k_{284} + x_{78}\,k_{84}\,x_{28}\,k_{84}\,k_{290} - x_{72}\,k_{84}\,x_{132}\,k_{84}\,k_{326})/k_{84}
\end{aligned}$$

$$\begin{aligned}
\dot{x}_{73} = (&x_{72}\,k_{84}\,k_{104} - x_{73}\,k_{85}\,k_{105} - x_{73}\,k_{85}\,k_{106} + x_{74}\,k_{86}\,k_{107} - x_{73}\,k_{85}\,x_{20}\,k_{84}\,k_{165} - x_{73}\,k_{85}\,x_{125}\,k_{84}\,k_{189} \\
&+ x_{97}\,k_{85}\,x_{28}\,k_{84}\,k_{213} + x_{61}\,k_{85}\,x_{50}\,k_{84}\,k_{81}\,k_{225} - x_{73}\,k_{85}\,x_{28}\,k_{84}\,k_{237} - x_{73}\,k_{85}\,x_{49}\,k_{84}\,k_{80}\,k_{285} + x_{79}\,k_{85}\,x_{28}\,k_{84}\,k_{291} \\
&- x_{73}\,k_{85}\,x_{132}\,k_{84}\,k_{327})/k_{85}
\end{aligned}$$

$$\begin{aligned}
\dot{x}_{74} = (&x_{73}\,k_{85}\,k_{106} - x_{74}\,k_{86}\,k_{107} - x_{74}\,k_{86}\,x_{20}\,k_{84}\,k_{166} - x_{74}\,k_{86}\,x_{125}\,k_{84}\,k_{190} + x_{98}\,k_{86}\,x_{28}\,k_{84}\,k_{214} + x_{62}\,k_{86}\,x_{50}\,k_{84}\,k_{81}\,k_{226} \\
&- x_{74}\,k_{86}\,x_{28}\,k_{84}\,k_{238} - x_{74}\,k_{86}\,x_{49}\,k_{84}\,k_{80}\,k_{286} + x_{80}\,k_{86}\,x_{28}\,k_{84}\,k_{292} - x_{74}\,k_{86}\,x_{132}\,k_{84}\,k_{328})/k_{86}
\end{aligned}$$

$$\begin{aligned}
\dot{x}_{75} = (&-x_{75}\,k_{84}\,k_{108} + x_{76}\,k_{85}\,k_{109} - x_{75}\,k_{84}\,x_{20}\,k_{84}\,k_{167} - x_{75}\,k_{84}\,x_{125}\,k_{84}\,k_{191} + x_{99}\,k_{84}\,x_{28}\,k_{84}\,k_{215} + x_{63}\,k_{84}\,x_{50}\,k_{84}\,k_{81}\,k_{227} \\
&- x_{75}\,k_{84}\,x_{28}\,k_{84}\,k_{239} - x_{75}\,k_{84}\,x_{49}\,k_{84}\,k_{80}\,k_{287} + x_{81}\,k_{84}\,x_{28}\,k_{84}\,k_{293} + x_{72}\,k_{84}\,x_{132}\,k_{84}\,k_{326} - x_{75}\,k_{84}\,x_{133}\,k_{84}\,k_{346})/k_{84}
\end{aligned}$$

$$\begin{aligned}
\dot{x}_{76} = (&x_{75}\,k_{84}\,k_{108} - x_{76}\,k_{85}\,k_{109} - x_{76}\,k_{85}\,k_{110} + x_{77}\,k_{86}\,k_{111} - x_{76}\,k_{85}\,x_{20}\,k_{84}\,k_{168} - x_{76}\,k_{85}\,x_{125}\,k_{84}\,k_{192} \\
&+ x_{100}\,k_{85}\,x_{28}\,k_{84}\,k_{216} + x_{64}\,k_{85}\,x_{50}\,k_{84}\,k_{81}\,k_{228} - x_{76}\,k_{85}\,x_{28}\,k_{84}\,k_{240} - x_{76}\,k_{85}\,x_{49}\,k_{84}\,k_{80}\,k_{288} + x_{82}\,k_{85}\,x_{28}\,k_{84}\,k_{294} \\
&+ x_{73}\,k_{85}\,x_{132}\,k_{84}\,k_{327})/k_{85}
\end{aligned}$$

$$\begin{aligned}
\dot{x}_{77} = (&x_{76}\,k_{85}\,k_{110} - x_{77}\,k_{86}\,k_{111} - x_{77}\,k_{86}\,x_{20}\,k_{84}\,k_{169} - x_{77}\,k_{86}\,x_{125}\,k_{84}\,k_{193} + x_{101}\,k_{86}\,x_{28}\,k_{84}\,k_{217} + x_{65}\,k_{86}\,x_{50}\,k_{84}\,k_{81}\,k_{229} \\
&- x_{77}\,k_{86}\,x_{28}\,k_{84}\,k_{241} - x_{77}\,k_{86}\,x_{49}\,k_{84}\,k_{80}\,k_{289} + x_{83}\,k_{86}\,x_{28}\,k_{84}\,k_{295} + x_{74}\,k_{86}\,x_{132}\,k_{84}\,k_{328})/k_{86}
\end{aligned}$$

$$\begin{aligned}
\dot{x}_{78} = (&-x_{78}\,k_{84}\,k_{112} + x_{79}\,k_{85}\,k_{113} - x_{78}\,k_{84}\,x_{20}\,k_{84}\,k_{170} - x_{78}\,k_{84}\,x_{125}\,k_{84}\,k_{194} + x_{102}\,k_{84}\,x_{28}\,k_{84}\,k_{218} + x_{66}\,k_{84}\,x_{50}\,k_{84}\,k_{81}\,k_{230} \\
&- x_{78}\,k_{84}\,x_{28}\,k_{84}\,k_{242} + x_{72}\,k_{84}\,x_{49}\,k_{84}\,k_{80}\,k_{284} - x_{78}\,k_{84}\,x_{28}\,k_{84}\,k_{290} - x_{78}\,k_{84}\,x_{132}\,k_{84}\,k_{329})/k_{84}
\end{aligned}$$

$$\begin{aligned}
\dot{x}_{79} = (&x_{78}\,k_{84}\,k_{112} - x_{79}\,k_{85}\,k_{113} - x_{79}\,k_{85}\,k_{114} + x_{80}\,k_{86}\,k_{115} - x_{79}\,k_{85}\,x_{20}\,k_{84}\,k_{171} - x_{79}\,k_{85}\,x_{125}\,k_{84}\,k_{195} \\
&+ x_{103}\,k_{85}\,x_{28}\,k_{84}\,k_{219} + x_{67}\,k_{85}\,x_{50}\,k_{84}\,k_{81}\,k_{231} - x_{79}\,k_{85}\,x_{28}\,k_{84}\,k_{243} + x_{73}\,k_{85}\,x_{49}\,k_{84}\,k_{80}\,k_{285} - x_{79}\,k_{85}\,x_{28}\,k_{84}\,k_{291} \\
&- x_{79}\,k_{85}\,x_{132}\,k_{84}\,k_{330})/k_{85}
\end{aligned}$$

$$\begin{aligned}
\dot{x}_{80} = (&x_{79}\,k_{85}\,k_{114} - x_{80}\,k_{86}\,k_{115} - x_{80}\,k_{86}\,x_{20}\,k_{84}\,k_{172} - x_{80}\,k_{86}\,x_{125}\,k_{84}\,k_{196} + x_{104}\,k_{86}\,x_{28}\,k_{84}\,k_{220} + x_{68}\,k_{86}\,x_{50}\,k_{84}\,k_{81}\,k_{232} \\
&- x_{80}\,k_{86}\,x_{28}\,k_{84}\,k_{244} + x_{74}\,k_{86}\,x_{49}\,k_{84}\,k_{80}\,k_{286} - x_{80}\,k_{86}\,x_{28}\,k_{84}\,k_{292} - x_{80}\,k_{86}\,x_{132}\,k_{84}\,k_{331})/k_{86}
\end{aligned}$$

$$\begin{aligned}
\dot{x}_{81} = (&-x_{81}\,k_{84}\,k_{116} + x_{82}\,k_{85}\,k_{117} - x_{81}\,k_{84}\,x_{20}\,k_{84}\,k_{173} - x_{81}\,k_{84}\,x_{125}\,k_{84}\,k_{197} + x_{105}\,k_{84}\,x_{28}\,k_{84}\,k_{221} + x_{69}\,k_{84}\,x_{50}\,k_{84}\,k_{81}\,k_{233} \\
&- x_{81}\,k_{84}\,x_{28}\,k_{84}\,k_{245} + x_{75}\,k_{84}\,x_{49}\,k_{84}\,k_{80}\,k_{287} - x_{81}\,k_{84}\,x_{28}\,k_{84}\,k_{293} + x_{78}\,k_{84}\,x_{132}\,k_{84}\,k_{329} - x_{81}\,k_{84}\,x_{133}\,k_{84}\,k_{347})/k_{84}
\end{aligned}$$

$$\begin{aligned}
\dot{x}_{82} = (&x_{81}\,k_{84}\,k_{116} - x_{82}\,k_{85}\,k_{117} - x_{82}\,k_{85}\,k_{118} + x_{83}\,k_{86}\,k_{119} - x_{82}\,k_{85}\,x_{20}\,k_{84}\,k_{174} - x_{82}\,k_{85}\,x_{125}\,k_{84}\,k_{198} \\
&+ x_{106}\,k_{85}\,x_{28}\,k_{84}\,k_{222} + x_{70}\,k_{85}\,x_{50}\,k_{84}\,k_{81}\,k_{234} - x_{82}\,k_{85}\,x_{28}\,k_{84}\,k_{246} + x_{76}\,k_{85}\,x_{49}\,k_{84}\,k_{80}\,k_{288} - x_{82}\,k_{85}\,x_{28}\,k_{84}\,k_{294} \\
&+ x_{79}\,k_{85}\,x_{132}\,k_{84}\,k_{330})/k_{85}
\end{aligned}$$

$$\begin{aligned}
\dot{x}_{83} = (&x_{82}\,k_{85}\,k_{118} - x_{83}\,k_{86}\,k_{119} - x_{83}\,k_{86}\,x_{20}\,k_{84}\,k_{175} - x_{83}\,k_{86}\,x_{125}\,k_{84}\,k_{199} + x_{107}\,k_{86}\,x_{28}\,k_{84}\,k_{223} + x_{71}\,k_{86}\,x_{50}\,k_{84}\,k_{81}\,k_{235} \\
&- x_{83}\,k_{86}\,x_{28}\,k_{84}\,k_{247} + x_{77}\,k_{86}\,x_{49}\,k_{84}\,k_{80}\,k_{289} - x_{83}\,k_{86}\,x_{28}\,k_{84}\,k_{295} + x_{80}\,k_{86}\,x_{132}\,k_{84}\,k_{331})/k_{86}
\end{aligned}$$

$$\begin{aligned}
\dot{x}_{84} = (&-x_{84}\,k_{84}\,k_{120} + x_{85}\,k_{85}\,k_{121} + x_{60}\,k_{84}\,x_{20}\,k_{84}\,k_{152} + x_{60}\,k_{84}\,x_{125}\,k_{84}\,k_{176} - x_{84}\,k_{84}\,x_{28}\,k_{84}\,k_{200} - x_{84}\,k_{84}\,x_{50}\,k_{84}\,k_{81}\,k_{248} \\
&+ x_{96}\,k_{84}\,x_{28}\,k_{84}\,k_{260} - x_{84}\,k_{84}\,x_{49}\,k_{84}\,k_{80}\,k_{296} + x_{90}\,k_{84}\,x_{28}\,k_{84}\,k_{302} - x_{84}\,k_{84}\,x_{132}\,k_{84}\,k_{332})/k_{84}
\end{aligned}$$

$$\begin{aligned}
\dot{x}_{85} = (&x_{84}\,k_{84}\,k_{120} - x_{85}\,k_{85}\,k_{121} - x_{85}\,k_{85}\,k_{122} + x_{86}\,k_{86}\,k_{123} + x_{61}\,k_{85}\,x_{20}\,k_{84}\,k_{153} + x_{61}\,k_{85}\,x_{125}\,k_{84}\,k_{177} \\
&- x_{85}\,k_{85}\,x_{28}\,k_{84}\,k_{201} - x_{85}\,k_{85}\,x_{50}\,k_{84}\,k_{81}\,k_{249} + x_{97}\,k_{85}\,x_{28}\,k_{84}\,k_{261} - x_{85}\,k_{85}\,x_{49}\,k_{84}\,k_{80}\,k_{297} + x_{91}\,k_{85}\,x_{28}\,k_{84}\,k_{303} \\
&- x_{85}\,k_{85}\,x_{132}\,k_{84}\,k_{333})/k_{85}
\end{aligned}$$

$$\begin{aligned}
\dot{x}_{86} = (&x_{85}\,k_{85}\,k_{122} - x_{86}\,k_{86}\,k_{123} + x_{62}\,k_{86}\,x_{20}\,k_{84}\,k_{154} + x_{62}\,k_{86}\,x_{125}\,k_{84}\,k_{178} - x_{86}\,k_{86}\,x_{28}\,k_{84}\,k_{202} - x_{86}\,k_{86}\,x_{50}\,k_{84}\,k_{81}\,k_{250} \\
&+ x_{98}\,k_{86}\,x_{28}\,k_{84}\,k_{262} - x_{86}\,k_{86}\,x_{49}\,k_{84}\,k_{80}\,k_{298} + x_{92}\,k_{86}\,x_{28}\,k_{84}\,k_{304} - x_{86}\,k_{86}\,x_{132}\,k_{84}\,k_{334})/k_{86}
\end{aligned}$$

$$\begin{aligned}
\dot{x}_{87} = (&-x_{87}\,k_{84}\,k_{124} + x_{88}\,k_{85}\,k_{125} + x_{63}\,k_{84}\,x_{20}\,k_{84}\,k_{155} + x_{63}\,k_{84}\,x_{125}\,k_{84}\,k_{179} - x_{87}\,k_{84}\,x_{28}\,k_{84}\,k_{203} - x_{87}\,k_{84}\,x_{50}\,k_{84}\,k_{81}\,k_{251} \\
&+ x_{99}\,k_{84}\,x_{28}\,k_{84}\,k_{263} - x_{87}\,k_{84}\,x_{49}\,k_{84}\,k_{80}\,k_{299} + x_{93}\,k_{84}\,x_{28}\,k_{84}\,k_{305} + x_{84}\,k_{84}\,x_{132}\,k_{84}\,k_{332} - x_{87}\,k_{84}\,x_{133}\,k_{84}\,k_{348})/k_{84}
\end{aligned}$$

$$\begin{aligned}
\dot{x}_{88} = (&x_{87}\,k_{84}\,k_{124} - x_{88}\,k_{85}\,k_{125} - x_{88}\,k_{85}\,k_{126} + x_{89}\,k_{86}\,k_{127} + x_{64}\,k_{85}\,x_{20}\,k_{84}\,k_{156} + x_{64}\,k_{85}\,x_{125}\,k_{84}\,k_{180} \\
&- x_{88}\,k_{85}\,x_{28}\,k_{84}\,k_{204} - x_{88}\,k_{85}\,x_{50}\,k_{84}\,k_{81}\,k_{252} + x_{100}\,k_{85}\,x_{28}\,k_{84}\,k_{264} - x_{88}\,k_{85}\,x_{49}\,k_{84}\,k_{80}\,k_{300} + x_{94}\,k_{85}\,x_{28}\,k_{84}\,k_{306} \\
&+ x_{85}\,k_{85}\,x_{132}\,k_{84}\,k_{333})/k_{85}
\end{aligned}$$

$$\begin{aligned}
\dot{x}_{89} = (&x_{88}\,k_{85}\,k_{126} - x_{89}\,k_{86}\,k_{127} + x_{65}\,k_{86}\,x_{20}\,k_{84}\,k_{157} + x_{65}\,k_{86}\,x_{125}\,k_{84}\,k_{181} - x_{89}\,k_{86}\,x_{28}\,k_{84}\,k_{205} - x_{89}\,k_{86}\,x_{50}\,k_{84}\,k_{81}\,k_{253} \\
&+ x_{101}\,k_{86}\,x_{28}\,k_{84}\,k_{265} - x_{89}\,k_{86}\,x_{49}\,k_{84}\,k_{80}\,k_{301} + x_{95}\,k_{86}\,x_{28}\,k_{84}\,k_{307} + x_{86}\,k_{86}\,x_{132}\,k_{84}\,k_{334})/k_{86}
\end{aligned}$$

$$\begin{aligned}
\dot{x}_{90} = (&-x_{90}\,k_{84}\,k_{128} + x_{91}\,k_{85}\,k_{129} + x_{66}\,k_{84}\,x_{20}\,k_{84}\,k_{158} + x_{66}\,k_{84}\,x_{125}\,k_{84}\,k_{182} - x_{90}\,k_{84}\,x_{28}\,k_{84}\,k_{206} - x_{90}\,k_{84}\,x_{50}\,k_{84}\,k_{81}\,k_{254} \\
&+ x_{102}\,k_{84}\,x_{28}\,k_{84}\,k_{266} + x_{84}\,k_{84}\,x_{49}\,k_{84}\,k_{80}\,k_{296} - x_{90}\,k_{84}\,x_{28}\,k_{84}\,k_{302} - x_{90}\,k_{84}\,x_{132}\,k_{84}\,k_{335})/k_{84}
\end{aligned}$$

$$\begin{aligned}
\dot{x}_{91} = (&x_{90}\,k_{84}\,k_{128} - x_{91}\,k_{85}\,k_{129} - x_{91}\,k_{85}\,k_{130} + x_{92}\,k_{86}\,k_{131} + x_{67}\,k_{85}\,x_{20}\,k_{84}\,k_{159} + x_{67}\,k_{85}\,x_{125}\,k_{84}\,k_{183} \\
&- x_{91}\,k_{85}\,x_{28}\,k_{84}\,k_{207} - x_{91}\,k_{85}\,x_{50}\,k_{84}\,k_{81}\,k_{255} + x_{103}\,k_{85}\,x_{28}\,k_{84}\,k_{267} + x_{85}\,k_{85}\,x_{49}\,k_{84}\,k_{80}\,k_{297} - x_{91}\,k_{85}\,x_{28}\,k_{84}\,k_{303} \\
&- x_{91}\,k_{85}\,x_{132}\,k_{84}\,k_{336})/k_{85}
\end{aligned}$$

$$\begin{aligned}
\dot{x}_{92} = (&x_{91}\,k_{85}\,k_{130} - x_{92}\,k_{86}\,k_{131} + x_{68}\,k_{86}\,x_{20}\,k_{84}\,k_{160} + x_{68}\,k_{86}\,x_{125}\,k_{84}\,k_{184} - x_{92}\,k_{86}\,x_{28}\,k_{84}\,k_{208} - x_{92}\,k_{86}\,x_{50}\,k_{84}\,k_{81}\,k_{256} \\
&+ x_{104}\,k_{86}\,x_{28}\,k_{84}\,k_{268} + x_{86}\,k_{86}\,x_{49}\,k_{84}\,k_{80}\,k_{298} - x_{92}\,k_{86}\,x_{28}\,k_{84}\,k_{304} - x_{92}\,k_{86}\,x_{132}\,k_{84}\,k_{337})/k_{86}
\end{aligned}$$

$$\begin{aligned}
\dot{x}_{93} = (&-x_{93}\,k_{84}\,k_{132} + x_{94}\,k_{85}\,k_{133} + x_{69}\,k_{84}\,x_{20}\,k_{84}\,k_{161} + x_{69}\,k_{84}\,x_{125}\,k_{84}\,k_{185} - x_{93}\,k_{84}\,x_{28}\,k_{84}\,k_{209} - x_{93}\,k_{84}\,x_{50}\,k_{84}\,k_{81}\,k_{257} \\
&+ x_{105}\,k_{84}\,x_{28}\,k_{84}\,k_{269} + x_{87}\,k_{84}\,x_{49}\,k_{84}\,k_{80}\,k_{299} - x_{93}\,k_{84}\,x_{28}\,k_{84}\,k_{305} + x_{90}\,k_{84}\,x_{132}\,k_{84}\,k_{335} - x_{93}\,k_{84}\,x_{133}\,k_{84}\,k_{349})/k_{84}
\end{aligned}$$

$$\begin{aligned}
\dot{x}_{94} = (&x_{93}\,k_{84}\,k_{132} - x_{94}\,k_{85}\,k_{133} - x_{94}\,k_{85}\,k_{134} + x_{95}\,k_{86}\,k_{135} + x_{70}\,k_{85}\,x_{20}\,k_{84}\,k_{162} + x_{70}\,k_{85}\,x_{125}\,k_{84}\,k_{186} \\
&- x_{94}\,k_{85}\,x_{28}\,k_{84}\,k_{210} - x_{94}\,k_{85}\,x_{50}\,k_{84}\,k_{81}\,k_{258} + x_{106}\,k_{85}\,x_{28}\,k_{84}\,k_{270} + x_{88}\,k_{85}\,x_{49}\,k_{84}\,k_{80}\,k_{300} - x_{94}\,k_{85}\,x_{28}\,k_{84}\,k_{306} \\
&+ x_{91}\,k_{85}\,x_{132}\,k_{84}\,k_{336})/k_{85}
\end{aligned}$$

$$\begin{aligned}
\dot{x}_{95} = (&x_{94}\,k_{85}\,k_{134} - x_{95}\,k_{86}\,k_{135} + x_{71}\,k_{86}\,x_{20}\,k_{84}\,k_{163} + x_{71}\,k_{86}\,x_{125}\,k_{84}\,k_{187} - x_{95}\,k_{86}\,x_{28}\,k_{84}\,k_{211} - x_{95}\,k_{86}\,x_{50}\,k_{84}\,k_{81}\,k_{259} \\
&+ x_{107}\,k_{86}\,x_{28}\,k_{84}\,k_{271} + x_{89}\,k_{86}\,x_{49}\,k_{84}\,k_{80}\,k_{301} - x_{95}\,k_{86}\,x_{28}\,k_{84}\,k_{307} + x_{92}\,k_{86}\,x_{132}\,k_{84}\,k_{337})/k_{86}
\end{aligned}$$

$$\begin{aligned}
\dot{x}_{96} = (&-x_{96}\,k_{84}\,k_{136} + x_{97}\,k_{85}\,k_{137} + x_{72}\,k_{84}\,x_{20}\,k_{84}\,k_{164} + x_{72}\,k_{84}\,x_{125}\,k_{84}\,k_{188} - x_{96}\,k_{84}\,x_{28}\,k_{84}\,k_{212} + x_{84}\,k_{84}\,x_{50}\,k_{84}\,k_{81}\,k_{248} \\
&- x_{96}\,k_{84}\,x_{28}\,k_{84}\,k_{260} - x_{96}\,k_{84}\,x_{49}\,k_{84}\,k_{80}\,k_{308} + x_{102}\,k_{84}\,x_{28}\,k_{84}\,k_{314} - x_{96}\,k_{84}\,x_{132}\,k_{84}\,k_{338})/k_{84}
\end{aligned}$$

$$\begin{aligned}
\dot{x}_{97} = (&x_{96}\,k_{84}\,k_{136} - x_{97}\,k_{85}\,k_{137} - x_{97}\,k_{85}\,k_{138} + x_{98}\,k_{86}\,k_{139} + x_{73}\,k_{85}\,x_{20}\,k_{84}\,k_{165} + x_{73}\,k_{85}\,x_{125}\,k_{84}\,k_{189} \\
&- x_{97}\,k_{85}\,x_{28}\,k_{84}\,k_{213} + x_{85}\,k_{85}\,x_{50}\,k_{84}\,k_{81}\,k_{249} - x_{97}\,k_{85}\,x_{28}\,k_{84}\,k_{261} - x_{97}\,k_{85}\,x_{49}\,k_{84}\,k_{80}\,k_{309} + x_{103}\,k_{85}\,x_{28}\,k_{84}\,k_{315} \\
&- x_{97}\,k_{85}\,x_{132}\,k_{84}\,k_{339})/k_{85}
\end{aligned}$$

$$\begin{aligned}
\dot{x}_{98} = (&x_{97}\,k_{85}\,k_{138} - x_{98}\,k_{86}\,k_{139} + x_{74}\,k_{86}\,x_{20}\,k_{84}\,k_{166} + x_{74}\,k_{86}\,x_{125}\,k_{84}\,k_{190} - x_{98}\,k_{86}\,x_{28}\,k_{84}\,k_{214} + x_{86}\,k_{86}\,x_{50}\,k_{84}\,k_{81}\,k_{250} \\
&- x_{98}\,k_{86}\,x_{28}\,k_{84}\,k_{262} - x_{98}\,k_{86}\,x_{49}\,k_{84}\,k_{80}\,k_{310} + x_{104}\,k_{86}\,x_{28}\,k_{84}\,k_{316} - x_{98}\,k_{86}\,x_{132}\,k_{84}\,k_{340})/k_{86}
\end{aligned}$$

$$\begin{aligned}
\dot{x}_{99} = (&-x_{99}\,k_{84}\,k_{140} + x_{100}\,k_{85}\,k_{141} + x_{75}\,k_{84}\,x_{20}\,k_{84}\,k_{167} + x_{75}\,k_{84}\,x_{125}\,k_{84}\,k_{191} - x_{99}\,k_{84}\,x_{28}\,k_{84}\,k_{215} + x_{87}\,k_{84}\,x_{50}\,k_{84}\,k_{81}\,k_{251} \\
&- x_{99}\,k_{84}\,x_{28}\,k_{84}\,k_{263} - x_{99}\,k_{84}\,x_{49}\,k_{84}\,k_{80}\,k_{311} + x_{105}\,k_{84}\,x_{28}\,k_{84}\,k_{317} + x_{96}\,k_{84}\,x_{132}\,k_{84}\,k_{338} - x_{99}\,k_{84}\,x_{133}\,k_{84}\,k_{350})/k_{84}
\end{aligned}$$

$$\begin{aligned}
\dot{x}_{100} = (&x_{99}\,k_{84}\,k_{140} - x_{100}\,k_{85}\,k_{141} - x_{100}\,k_{85}\,k_{142} + x_{101}\,k_{86}\,k_{143} + x_{76}\,k_{85}\,x_{20}\,k_{84}\,k_{168} + x_{76}\,k_{85}\,x_{125}\,k_{84}\,k_{192} \\
&- x_{100}\,k_{85}\,x_{28}\,k_{84}\,k_{216} + x_{88}\,k_{85}\,x_{50}\,k_{84}\,k_{81}\,k_{252} - x_{100}\,k_{85}\,x_{28}\,k_{84}\,k_{264} - x_{100}\,k_{85}\,x_{49}\,k_{84}\,k_{80}\,k_{312} \\
&+ x_{106}\,k_{85}\,x_{28}\,k_{84}\,k_{318} + x_{97}\,k_{85}\,x_{132}\,k_{84}\,k_{339})/k_{85}
\end{aligned}$$

$$\begin{aligned}
\dot{x}_{101} = (&x_{100}\,k_{85}\,k_{142} - x_{101}\,k_{86}\,k_{143} + x_{77}\,k_{86}\,x_{20}\,k_{84}\,k_{169} + x_{77}\,k_{86}\,x_{125}\,k_{84}\,k_{193} - x_{101}\,k_{86}\,x_{28}\,k_{84}\,k_{217} \\
&+ x_{89}\,k_{86}\,x_{50}\,k_{84}\,k_{81}\,k_{253} - x_{101}\,k_{86}\,x_{28}\,k_{84}\,k_{265} - x_{101}\,k_{86}\,x_{49}\,k_{84}\,k_{80}\,k_{313} + x_{107}\,k_{86}\,x_{28}\,k_{84}\,k_{319} \\
&+ x_{98}\,k_{86}\,x_{132}\,k_{84}\,k_{340})/k_{86}
\end{aligned}$$

$$\begin{aligned}
\dot{x}_{102} = (&-x_{102}\,k_{84}\,k_{144} + x_{103}\,k_{85}\,k_{145} + x_{78}\,k_{84}\,x_{20}\,k_{84}\,k_{170} + x_{78}\,k_{84}\,x_{125}\,k_{84}\,k_{194} - x_{102}\,k_{84}\,x_{28}\,k_{84}\,k_{218} \\
&+ x_{90}\,k_{84}\,x_{50}\,k_{84}\,k_{81}\,k_{254} - x_{102}\,k_{84}\,x_{28}\,k_{84}\,k_{266} + x_{96}\,k_{84}\,x_{49}\,k_{84}\,k_{80}\,k_{308} - x_{102}\,k_{84}\,x_{28}\,k_{84}\,k_{314} \\
&- x_{102}\,k_{84}\,x_{132}\,k_{84}\,k_{341})/k_{84}
\end{aligned}$$

$$\begin{aligned}
\dot{x}_{103} = (&x_{102}\,k_{84}\,k_{144} - x_{103}\,k_{85}\,k_{145} - x_{103}\,k_{85}\,k_{146} + x_{104}\,k_{86}\,k_{147} + x_{79}\,k_{85}\,x_{20}\,k_{84}\,k_{171} + x_{79}\,k_{85}\,x_{125}\,k_{84}\,k_{195} \\
&- x_{103}\,k_{85}\,x_{28}\,k_{84}\,k_{219} + x_{91}\,k_{85}\,x_{50}\,k_{84}\,k_{81}\,k_{255} - x_{103}\,k_{85}\,x_{28}\,k_{84}\,k_{267} + x_{97}\,k_{85}\,x_{49}\,k_{84}\,k_{80}\,k_{309} \\
&- x_{103}\,k_{85}\,x_{28}\,k_{84}\,k_{315} - x_{103}\,k_{85}\,x_{132}\,k_{84}\,k_{342})/k_{85}
\end{aligned}$$

$$\begin{aligned}
\dot{x}_{104} = (&x_{103}\,k_{85}\,k_{146} - x_{104}\,k_{86}\,k_{147} + x_{80}\,k_{86}\,x_{20}\,k_{84}\,k_{172} + x_{80}\,k_{86}\,x_{125}\,k_{84}\,k_{196} - x_{104}\,k_{86}\,x_{28}\,k_{84}\,k_{220} \\
&+ x_{92}\,k_{86}\,x_{50}\,k_{84}\,k_{81}\,k_{256} - x_{104}\,k_{86}\,x_{28}\,k_{84}\,k_{268} + x_{98}\,k_{86}\,x_{49}\,k_{84}\,k_{80}\,k_{310} - x_{104}\,k_{86}\,x_{28}\,k_{84}\,k_{316} \\
&- x_{104}\,k_{86}\,x_{132}\,k_{84}\,k_{343})/k_{86}
\end{aligned}$$

$$\begin{aligned}
\dot{x}_{105} = (&-x_{105}\,k_{84}\,k_{148} + x_{106}\,k_{85}\,k_{149} + x_{81}\,k_{84}\,x_{20}\,k_{84}\,k_{173} + x_{81}\,k_{84}\,x_{125}\,k_{84}\,k_{197} - x_{105}\,k_{84}\,x_{28}\,k_{84}\,k_{221} \\
&+ x_{93}\,k_{84}\,x_{50}\,k_{84}\,k_{81}\,k_{257} - x_{105}\,k_{84}\,x_{28}\,k_{84}\,k_{269} + x_{99}\,k_{84}\,x_{49}\,k_{84}\,k_{80}\,k_{311} - x_{105}\,k_{84}\,x_{28}\,k_{84}\,k_{317} \\
&+ x_{102}\,k_{84}\,x_{132}\,k_{84}\,k_{341} - x_{105}\,k_{84}\,x_{133}\,k_{84}\,k_{351})/k_{84}
\end{aligned}$$

$$\begin{aligned}
\dot{x}_{106} = (&x_{105}\,k_{84}\,k_{148} - x_{106}\,k_{85}\,k_{149} - x_{106}\,k_{85}\,k_{150} + x_{107}\,k_{86}\,k_{151} + x_{82}\,k_{85}\,x_{20}\,k_{84}\,k_{174} + x_{82}\,k_{85}\,x_{125}\,k_{84}\,k_{198} \\
&- x_{106}\,k_{85}\,x_{28}\,k_{84}\,k_{222} + x_{94}\,k_{85}\,x_{50}\,k_{84}\,k_{81}\,k_{258} - x_{106}\,k_{85}\,x_{28}\,k_{84}\,k_{270} + x_{100}\,k_{85}\,x_{49}\,k_{84}\,k_{80}\,k_{312} \\
&- x_{106}\,k_{85}\,x_{28}\,k_{84}\,k_{318} + x_{103}\,k_{85}\,x_{132}\,k_{84}\,k_{342})/k_{85}
\end{aligned}$$

$$\begin{aligned}
\dot{x}_{107} = (&x_{106}\,k_{85}\,k_{150} - x_{107}\,k_{86}\,k_{151} + x_{83}\,k_{86}\,x_{20}\,k_{84}\,k_{175} + x_{83}\,k_{86}\,x_{125}\,k_{84}\,k_{199} - x_{107}\,k_{86}\,x_{28}\,k_{84}\,k_{223} \\
&+ x_{95}\,k_{86}\,x_{50}\,k_{84}\,k_{81}\,k_{259} - x_{107}\,k_{86}\,x_{28}\,k_{84}\,k_{271} + x_{101}\,k_{86}\,x_{49}\,k_{84}\,k_{80}\,k_{313} - x_{107}\,k_{86}\,x_{28}\,k_{84}\,k_{319} \\
&+ x_{104}\,k_{86}\,x_{132}\,k_{84}\,k_{343})/k_{86}
\end{aligned}$$

$$\dot{x}_{108} = 0$$

$$\dot{x}_{109} = 0$$

$$\dot{x}_{110} = 0$$

$$\dot{x}_{111} = 0$$

$$\dot{x}_{112} = 0$$

$$\dot{x}_{113} = 0$$

$$\dot{x}_{114} = 0$$

$$\dot{x}_{115} = 0$$

$$\dot{x}_{116} = 0$$

$$\dot{x}_{117} = 0$$

$$\dot{x}_{118} = 0$$

$$\dot{x}_{119} = 0$$

$$\begin{aligned}
\dot{x}_{120} = (&x_{62}\, k_{86}\, k_{352} + x_{65}\, k_{86}\, k_{354} + x_{68}\, k_{86}\, k_{356} + x_{71}\, k_{86}\, k_{358} + x_{74}\, k_{86}\, k_{360} + x_{77}\, k_{86}\, k_{362} + x_{80}\, k_{86}\, k_{364} + x_{83}\, k_{86}\, k_{366} \\
&+ x_{86}\, k_{86}\, k_{368} + x_{89}\, k_{86}\, k_{370} + x_{92}\, k_{86}\, k_{372} + x_{95}\, k_{86}\, k_{374} + x_{98}\, k_{86}\, k_{376} + x_{101}\, k_{86}\, k_{378} + x_{104}\, k_{86}\, k_{380} \\
&+ x_{107}\, k_{86}\, k_{382} + k_{384} - x_{120}\, k_{85}\, k_{385})/k_{85}
\end{aligned}$$

$$\dot{x}_{121} = (x_{120}\, k_{85}\, k_{385} - x_{121}\, k_{84}\, k_{386})/k_{84}$$

$$\begin{aligned}
\dot{x}_{122} = (&x_{62}\, k_{86}\, k_{353} + x_{65}\, k_{86}\, k_{355} + x_{68}\, k_{86}\, k_{357} + x_{71}\, k_{86}\, k_{359} + x_{74}\, k_{86}\, k_{361} + x_{77}\, k_{86}\, k_{363} + x_{80}\, k_{86}\, k_{365} + x_{83}\, k_{86}\, k_{367} \\
&+ x_{86}\, k_{86}\, k_{369} + x_{89}\, k_{86}\, k_{371} + x_{92}\, k_{86}\, k_{373} + x_{95}\, k_{86}\, k_{375} + x_{98}\, k_{86}\, k_{377} + x_{101}\, k_{86}\, k_{379} + x_{104}\, k_{86}\, k_{381} \\
&+ x_{107}\, k_{86}\, k_{383} + k_{389} - x_{122}\, k_{85}\, k_{390})/k_{85}
\end{aligned}$$

$$\dot{x}_{123} = (x_{122}\, k_{85}\, k_{390} - x_{123}\, k_{84}\, k_{391})/k_{84}$$

$$\dot{x}_{124} = 0$$

$$\dot{x}_{125} = 0$$

$$\dot{x}_{126} = 0$$

$$\dot{x}_{127} = 0$$

$$\dot{x}_{128} = 0$$

$$\dot{x}_{129} = 0$$

$$\dot{x}_{130} = 0$$

$$\dot{x}_{131} = 0$$

$$\dot{x}_{132} = 0$$

$$\dot{x}_{133} = 0$$

### S4 MAPK Signaling

Source model: Hornberg *et al.* (2005) [4]. 103 state variables, 91 kinetic parameters. Translated from the SageMath reference sketch; $k_{84} = 1$ is a trivial compartment scaling.

The state vector is $x = (x_1, \ldots, x_{103})$; species names are listed in Table S7 and the default kinetic parameters in Table S8. The system of ordinary differential equations is given below.

Table S7: State variables of the MAPK Signaling model.

| $i$ | Species | $i$ | Species |
|---:|:---|---:|:---|
| $x_{1}$ | `EGF` | $x_{53}$ | `phosphatse2` |
| $x_{2}$ | `EGFR` | $x_{54}$ | `MEK_P_phosphatase2` |
| $x_{3}$ | `EGF_EGFR` | $x_{55}$ | `ERK` |
| $x_{4}$ | `_EGF_EGFR_2` | $x_{56}$ | `ERK_MEK_PP` |
| $x_{5}$ | `_EGF_EGFR__2` | $x_{57}$ | `ERK_P` |
| $x_{6}$ | `EGFRi` | $x_{58}$ | `ERK_P_MEKPP` |
| $x_{7}$ | `_EGF_EGFR__2_GAP_Grb2_Prot` | $x_{59}$ | `ERK_PP` |
| $x_{8}$ | `_EGF_EGFRi__2` | $x_{60}$ | `phosphatase3` |
| $x_{9}$ | `Proti` | $x_{61}$ | `ERK_PP_phosphatase3` |
| $x_{10}$ | `EGF_EGFRi` | $x_{62}$ | `ERK_P_phosphatase3` |
| $x_{11}$ | `_EGF_EGFRi_2` | $x_{63}$ | `_EGF_EGFRi__2_GAP_SHC` |
| $x_{12}$ | `Prot` | $x_{64}$ | `_EGF_EGFRi__2_GAP_SHC_0` |
| $x_{13}$ | `EGFideg` | $x_{65}$ | `_EGF_EGFRi__2_GAP_SHC__Grb2` |
| $x_{14}$ | `GAP` | $x_{66}$ | `_EGF_EGFRi__2_GAP_SHC__Grb2_Sos` |
| $x_{15}$ | `_EGF_EGFR__2_GAP` | $x_{67}$ | `_EGF_EGFRi__2_GAP_SHC__Grb2_Sos_Ras_GDP` |
| $x_{16}$ | `EGFi` | $x_{68}$ | `_EGF_EGFRi__2_GAP_SHC__Grb2_Sos_Ras_GTP` |
| $x_{17}$ | `_EGF_EGFRi__2_GAP` | $x_{69}$ | `Ras_GTPi` |
| $x_{18}$ | `_EGF_EGFRi__2_GAP_Grb2` | $x_{70}$ | `Raf_Ras_GTPi` |
| $x_{19}$ | `_EGF_EGFRi__2_GAP_Grb2_Sos` | $x_{71}$ | `Ras_GTPi_0` |
| $x_{20}$ | `_EGF_EGFRi__2_GAP_Grb2_Sos_Ras_GDP` | $x_{72}$ | `Rafi` |
| $x_{21}$ | `_EGF_EGFRi__2_GAP_Grb2_Sos_Ras_GTP` | $x_{73}$ | `Rafi__phosphatase1` |
| $x_{22}$ | `Grb2` | $x_{74}$ | `MEK_Rafi` |
| $x_{23}$ | `_EGF_EGFR__2_GAP_Grb2` | $x_{75}$ | `MEKi_P` |
| $x_{24}$ | `Sos` | $x_{76}$ | `MEK_P_Rafi` |
| $x_{25}$ | `_EGF_EGFR__2_GAP_Grb2_Sos` | $x_{77}$ | `MEKi_PP` |
| $x_{26}$ | `Ras_GDP` | $x_{78}$ | `MEKi_PP_phosphatase2` |
| $x_{27}$ | `_EGF_EGFR__2_GAP_Grb2_Sos_Ras_GDP` | $x_{79}$ | `MEKi_P_phosphatase2` |
| $x_{28}$ | `Ras_GTP` | $x_{80}$ | `ERKi_P` |
| $x_{29}$ | `_EGF_EGFR__2_GAP_Grb2_Sos_Ras_GTP` | $x_{81}$ | `ERKi_P_MEKi_PP` |
| $x_{30}$ | `Grb2_Sos` | $x_{82}$ | `ERKi_PP` |
| $x_{31}$ | `Shc` | $x_{83}$ | `ERKi_PP_phosphatase3` |
| $x_{32}$ | `_EGF_EGFR__2_GAP_SHC` | $x_{84}$ | `ERKi_P_phosphatase3` |
| $x_{33}$ | `_EGF_EGFR__2_GAP_SHC_0` | $x_{85}$ | `EGFRidag` |
| $x_{34}$ | `_EGF_EGFR__2_GAP_SHC__Grb2` | $x_{86}$ | `_EGF_EGFRi___2deg` |
| $x_{35}$ | `_EGF_EGFR__2_GAP_SHC__Grb2_Sos` | $x_{87}$ | `_EGF_EGFR__2_GAP_Grb2_Sos_Prot` |
| $x_{36}$ | `_EGF_EGFR__2_GAP_SHC__Grb2_Sos_Ras_GDP` | $x_{88}$ | `_EGF_EGFR__2_GAP_Grb2_Sos_Ras_GDP_Prot` |
| $x_{37}$ | `_EGF_EGFR__2_GAP_SHC__Grb2_Sos_Ras_GTP` | $x_{89}$ | `_EGF_EGFR__2_GAP_Grb2_Sos_Ras_GTP_Prot` |
| $x_{38}$ | `Shc__Grb2_Sos` | $x_{90}$ | `_EGF_EGFR__2_GAP_Grb2_Sos_ERK_PP` |
| $x_{39}$ | `Shc__Grb2` | $x_{91}$ | `_EGF_EGFRi__2_GAP_Grb2_Sos_ERKi_PP` |
| $x_{40}$ | `Shc_0` | $x_{92}$ | `_EGF_EGFR__2_GAP_SHC__Grb2_Sos_ERK_PP` |
| $x_{41}$ | `Raf` | $x_{93}$ | `_EGF_EGFRi__2_GAP_SHC__Grb2_Sos_ERKi_PP` |
| $x_{42}$ | `Raf_Ras_GTP` | $x_{94}$ | `_EGF_EGFR__2_GAP_Grb2_Sos_deg` |
| $x_{43}$ | `Ras_GTP_` | $x_{95}$ | `_EGF_EGFRi__2_GAP_Grb2_Sos_deg` |
| $x_{44}$ | `Phosphatase1` | $x_{96}$ | `Sos_ERK_PP` |
| $x_{45}$ | `Raf_0` | $x_{97}$ | `Sos_ERKi_PP` |
| $x_{46}$ | `Raf__phosphatase1` | $x_{98}$ | `Sosi` |
| $x_{47}$ | `MEK` | $x_{99}$ | `ERKi_MEKi_PP_0` |
| $x_{48}$ | `MEK_Raf` | $x_{100}$ | `_EGF_EGFR__2_GAP_SHC__Grb2_Prot_0` |
| $x_{49}$ | `MEK_P` | $x_{101}$ | `_EGF_EGFR__2_GAP_SHC__Grb2_Sos_Prot_0` |
| $x_{50}$ | `MEK_P_Raf` | $x_{102}$ | `_EGF_EGFR__2_GAP_SHC__Grb2_Sos_Ras_GDP_Prot_0` |
| $x_{51}$ | `MEK_PP` | $x_{103}$ | `_EGF_EGFR__2_GAP_SHC__Grb2_Sos_Ras_GTP_Prot_0` |
| $x_{52}$ | `MEK_PP_phosphatase2` | | |

Table S8: Default kinetic parameters of the MAPK Signaling model (values as implemented).

| Param | Value | Param | Value | Param | Value |
|:---|---:|:---|---:|:---|---:|
| $k_{1}$ | 30000000 | $k_{32}$ | 0.06 | $k_{63}$ | 2.38e-05 |
| $k_{2}$ | 0.00384 | $k_{33}$ | 0.55 | $k_{64}$ | 0.8 |
| $k_{3}$ | 1.66e-05 | $k_{34}$ | 1.66e-05 | $k_{65}$ | 0.0568 |
| $k_{4}$ | 0.1 | $k_{35}$ | 0.0214 | $k_{66}$ | 4.5e-07 |
| $k_{5}$ | 1 | $k_{36}$ | 1.66e-06 | $k_{67}$ | 0.5 |
| $k_{6}$ | 0.01 | $k_{37}$ | 0.0053 | $k_{68}$ | 8.91e-05 |
| $k_{7}$ | 1.73e-07 | $k_{38}$ | 1.17e-06 | $k_{69}$ | 0.033 |

| Param | Value | Param | Value | Param | Value |
|---|---:|---|---:|---|---:|
| $k_{8}$ | 0.00166 | $k_{39}$ | 1 | $k_{70}$ | 16 |
| $k_{9}$ | 0.0146 | $k_{40}$ | 3.5e-06 | $k_{71}$ | 5.7 |
| $k_{10}$ | 0.0005 | $k_{41}$ | 0.1 | $k_{72}$ | 2.35e-05 |
| $k_{11}$ | 0.005 | $k_{42}$ | 3.5e-05 | $k_{73}$ | 0.6 |
| $k_{12}$ | 1.66e-06 | $k_{43}$ | 0.2 | $k_{74}$ | 0.246 |
| $k_{13}$ | 0.2 | $k_{44}$ | 7.5e-06 | $k_{75}$ | 8.33e-06 |
| $k_{14}$ | 0.0543 | $k_{45}$ | 0.03 | $k_{76}$ | 0.5 |
| $k_{15}$ | 0.011 | $k_{46}$ | 7.5e-06 | $k_{77}$ | 0.0055 |
| $k_{16}$ | 2.17 | $k_{47}$ | 0.0015 | $k_{78}$ | 0.00067 |
| $k_{17}$ | 10000 | $k_{48}$ | 0.005 | $k_{79}$ | 0.275 |
| $k_{18}$ | 1.66e-05 | $k_{49}$ | 0 | $k_{80}$ | 1.66e-07 |
| $k_{19}$ | 1.66e-05 | $k_{50}$ | 1.5e-06 | $k_{81}$ | 2 |
| $k_{20}$ | 0.06 | $k_{51}$ | 0.3 | $k_{82}$ | 0 |
| $k_{21}$ | 2.5e-05 | $k_{52}$ | 5e-05 | $k_{83}$ | 0.0001 |
| $k_{22}$ | 1.3 | $k_{53}$ | 0.064 | $k_{84}$ | 1 |
| $k_{23}$ | 1.66e-07 | $k_{54}$ | 5e-05 | $k_{85}$ | 81004 |
| $k_{24}$ | 0.5 | $k_{55}$ | 0.0429 | $k_{86}$ | 40000 |
| $k_{25}$ | 3.5e-06 | $k_{56}$ | 0.000118 | $k_{87}$ | 40000 |
| $k_{26}$ | 0.4 | $k_{57}$ | 0.2 | $k_{88}$ | 2.1e+07 |
| $k_{27}$ | 3.66e-07 | $k_{58}$ | 1 | $k_{89}$ | 40000 |
| $k_{28}$ | 0.023 | $k_{59}$ | 1.95e-05 | $k_{90}$ | 2.21e+07 |
| $k_{29}$ | 3.5e-05 | $k_{60}$ | 0.0183 | $k_{91}$ | 1e+07 |
| $k_{30}$ | 0.1 | $k_{61}$ | 3.5 | | |
| $k_{31}$ | 6 | $k_{62}$ | 2.9 | | |

$$\dot{x}_{1} = 0$$

$$\dot{x}_{2} = -(k_{1}\,x_{1}\,x_{2} - k_{2}\,x_{3}) - (k_{10}\,x_{2} - k_{11}\,x_{6}) + k_{16}$$

$$\dot{x}_{3} = k_{1}\,x_{1}\,x_{2} - k_{2}\,x_{3} - 2\,(k_{3}\,x_{3}^{2} - k_{4}\,x_{4})$$

$$\dot{x}_{4} = k_{3}\,x_{3}^{2} - k_{4}\,x_{4} - (k_{5}\,x_{4} - k_{6}\,x_{5})$$

$$\dot{x}_{5} = k_{5}\,x_{4} - k_{6}\,x_{5} - (k_{10}\,x_{5} - k_{11}\,x_{8}) - (k_{12}\,x_{5}\,x_{14} - k_{13}\,x_{15})$$

$$\dot{x}_{6} = k_{10}\,x_{2} - k_{11}\,x_{6} - (k_{14}\,x_{6}\,x_{16} - k_{15}\,x_{10}) - k_{77}\,x_{6}$$

$$\dot{x}_{7} = k_{7}\,x_{23}\,x_{12} - k_{8}\,x_{7} - k_{9}\,x_{7}$$

$$\dot{x}_{8} = k_{10}\,x_{5} - k_{11}\,x_{8} + k_{5}\,x_{11} - k_{6}\,x_{8} - (k_{12}\,x_{8}\,x_{14} - k_{13}\,x_{17}) - k_{77}\,x_{8}$$

$$\dot{x}_{9} = k_{9}\,x_{7} - k_{17}\,x_{9} + k_{9}\,x_{87} + k_{9}\,x_{88} + k_{9}\,x_{89} + k_{9}\,x_{100} + k_{9}\,x_{101} + k_{9}\,x_{102} + k_{9}\,x_{103}$$

$$\dot{x}_{10} = k_{14}\,x_{6}\,x_{16} - k_{15}\,x_{10} - 2\,(k_{3}\,x_{10}^{2} - k_{4}\,x_{11})$$

$$\dot{x}_{11} = k_{3}\,x_{10}^{2} - k_{4}\,x_{11} - (k_{5}\,x_{11} - k_{6}\,x_{8})$$

$$\begin{aligned}
\dot{x}_{12} = {} & -(k_{7}\,x_{23}\,x_{12} - k_{8}\,x_{7}) + k_{17}\,x_{9} - (k_{7}\,x_{25}\,x_{12} - k_{8}\,x_{87}) - (k_{7}\,x_{27}\,x_{12} - k_{8}\,x_{88}) - (k_{7}\,x_{29}\,x_{12} - k_{8}\,x_{89}) \\
& - (k_{7}\,x_{34}\,x_{12} - k_{8}\,x_{100}) - (k_{7}\,x_{35}\,x_{12} - k_{8}\,x_{101}) - (k_{7}\,x_{36}\,x_{12} - k_{8}\,x_{102}) - (k_{7}\,x_{37}\,x_{12} - k_{8}\,x_{103})
\end{aligned}$$

$$\dot{x}_{13} = k_{78}\,x_{16}$$

$$\dot{x}_{14} = -(k_{12}\,x_{5}\,x_{14} - k_{13}\,x_{15}) - (k_{12}\,x_{8}\,x_{14} - k_{13}\,x_{17})$$

$$\begin{aligned}
\dot{x}_{15} = {} & k_{12}\,x_{5}\,x_{14} - k_{13}\,x_{15} - (k_{18}\,x_{22}\,x_{15} - k_{79}\,x_{23}) - (k_{29}\,x_{31}\,x_{15} - k_{30}\,x_{32}) - (k_{40}\,x_{38}\,x_{15} - k_{41}\,x_{35}) \\
& - (k_{44}\,x_{15}\,x_{30} - k_{45}\,x_{25}) - (k_{50}\,x_{15}\,x_{40} - k_{51}\,x_{33}) - (k_{50}\,x_{15}\,x_{39} - k_{51}\,x_{34}) - k_{10}\,x_{15}
\end{aligned}$$

$$\dot{x}_{16} = -(k_{14}\,x_{6}\,x_{16} - k_{15}\,x_{10}) - k_{78}\,x_{16}$$

$$\begin{aligned}
\dot{x}_{17} = {} & k_{12}\,x_{8}\,x_{14} - k_{13}\,x_{17} - (k_{18}\,x_{17}\,x_{22} - k_{79}\,x_{18}) - (k_{29}\,x_{31}\,x_{17} - k_{30}\,x_{63}) - (k_{40}\,x_{17}\,x_{38} - k_{41}\,x_{66}) \\
& - (k_{44}\,x_{17}\,x_{30} - k_{45}\,x_{19}) - (k_{50}\,x_{17}\,x_{40} - k_{51}\,x_{64}) - (k_{50}\,x_{17}\,x_{39} - k_{51}\,x_{65}) + k_{10}\,x_{15} - k_{77}\,x_{17}
\end{aligned}$$

$$\dot{x}_{18} = k_{9}\,x_{7} + k_{10}\,x_{23} + k_{18}\,x_{17}\,x_{22} - k_{79}\,x_{18} - (k_{19}\,x_{24}\,x_{18} - k_{20}\,x_{19}) - k_{77}\,x_{18}$$

$$\begin{aligned} \dot{x}_{19} = {} & k_{19}\,x_{24}\,x_{18} - k_{20}\,x_{19} - (k_{21}\,x_{26}\,x_{19} - k_{22}\,x_{20}) - (k_{23}\,x_{69}\,x_{19} - k_{24}\,x_{20}) - (k_{25}\,x_{71}\,x_{19} - k_{26}\,x_{21}) \\ & - (k_{27}\,x_{19}\,x_{26} - k_{28}\,x_{21}) + k_{44}\,x_{17}\,x_{30} - k_{45}\,x_{19} + k_{10}\,x_{25} + k_{9}\,x_{87} - (k_{80}\,x_{82}\,x_{19} - k_{81}\,x_{91}) - k_{77}\,x_{19} \end{aligned}$$

$$\dot{x}_{20} = k_{21}\,x_{26}\,x_{19} - k_{22}\,x_{20} + k_{23}\,x_{69}\,x_{19} - k_{24}\,x_{20} + k_{10}\,x_{27} + k_{9}\,x_{88} - k_{77}\,x_{20}$$

$$\dot{x}_{21} = k_{25}\,x_{71}\,x_{19} - k_{26}\,x_{21} + k_{27}\,x_{19}\,x_{26} - k_{28}\,x_{21} + k_{10}\,x_{29} + k_{9}\,x_{89} - k_{77}\,x_{21}$$

$$\begin{aligned} \dot{x}_{22} = {} & -(k_{18}\,x_{22}\,x_{15} - k_{79}\,x_{23}) - (k_{18}\,x_{22}\,x_{33} - k_{33}\,x_{34}) - (k_{46}\,x_{24}\,x_{22} - k_{47}\,x_{30}) \\ & - (k_{18}\,x_{22}\,x_{40} - k_{33}\,x_{39}) - (k_{18}\,x_{17}\,x_{22} - k_{79}\,x_{18}) - (k_{18}\,x_{22}\,x_{64} - k_{33}\,x_{65}) \end{aligned}$$

$$\dot{x}_{23} = -(k_{7}\,x_{23}\,x_{12} - k_{8}\,x_{7}) - k_{10}\,x_{23} + k_{18}\,x_{22}\,x_{15} - k_{79}\,x_{23} - (k_{19}\,x_{24}\,x_{23} - k_{20}\,x_{25})$$

$$\begin{aligned} \dot{x}_{24} = {} & -(k_{19}\,x_{24}\,x_{23} - k_{20}\,x_{25}) - (k_{34}\,x_{24}\,x_{34} - k_{35}\,x_{35}) - (k_{46}\,x_{24}\,x_{22} - k_{47}\,x_{30}) - (k_{52}\,x_{24}\,x_{39} - k_{53}\,x_{38}) \\ & - (k_{19}\,x_{24}\,x_{18} - k_{20}\,x_{19}) - (k_{34}\,x_{24}\,x_{65} - k_{35}\,x_{66}) - (k_{80}\,x_{59}\,x_{24} - k_{81}\,x_{96}) - (k_{80}\,x_{82}\,x_{24} - k_{81}\,x_{97}) \end{aligned}$$

$$\begin{aligned} \dot{x}_{25} = {} & k_{19}\,x_{24}\,x_{23} - k_{20}\,x_{25} - (k_{21}\,x_{26}\,x_{25} - k_{22}\,x_{27}) - (k_{23}\,x_{28}\,x_{25} - k_{24}\,x_{27}) - (k_{25}\,x_{25}\,x_{43} - k_{26}\,x_{29}) \\ & - (k_{27}\,x_{25}\,x_{26} - k_{28}\,x_{29}) + k_{44}\,x_{15}\,x_{30} - k_{45}\,x_{25} - k_{10}\,x_{25} - (k_{7}\,x_{25}\,x_{12} - k_{8}\,x_{87}) - (k_{80}\,x_{59}\,x_{25} - k_{81}\,x_{90}) \end{aligned}$$

$$\begin{aligned} \dot{x}_{26} = {} & -(k_{21}\,x_{26}\,x_{25} - k_{22}\,x_{27}) - (k_{27}\,x_{25}\,x_{26} - k_{28}\,x_{29}) - (k_{21}\,x_{26}\,x_{35} - k_{22}\,x_{36}) - (k_{27}\,x_{35}\,x_{26} - k_{28}\,x_{37}) \\ & - (k_{21}\,x_{26}\,x_{19} - k_{22}\,x_{20}) - (k_{27}\,x_{19}\,x_{26} - k_{28}\,x_{21}) - (k_{21}\,x_{26}\,x_{66} - k_{22}\,x_{67}) - (k_{27}\,x_{66}\,x_{26} - k_{28}\,x_{68}) \end{aligned}$$

$$\dot{x}_{27} = k_{21}\,x_{26}\,x_{25} - k_{22}\,x_{27} + k_{23}\,x_{28}\,x_{25} - k_{24}\,x_{27} - k_{10}\,x_{27} - (k_{7}\,x_{27}\,x_{12} - k_{8}\,x_{88})$$

$$\dot{x}_{28} = -(k_{23}\,x_{28}\,x_{25} - k_{24}\,x_{27}) - (k_{23}\,x_{35}\,x_{28} - k_{24}\,x_{36}) - (k_{36}\,x_{28}\,x_{41} - k_{37}\,x_{42})$$

$$\dot{x}_{29} = k_{25}\,x_{25}\,x_{43} - k_{26}\,x_{29} + k_{27}\,x_{25}\,x_{26} - k_{28}\,x_{29} - k_{10}\,x_{29} - (k_{7}\,x_{29}\,x_{12} - k_{8}\,x_{89})$$

$$\begin{aligned} \dot{x}_{30} = {} & -(k_{42}\,x_{40}\,x_{30} - k_{43}\,x_{38}) - (k_{44}\,x_{15}\,x_{30} - k_{45}\,x_{25}) + k_{46}\,x_{24}\,x_{22} - k_{47}\,x_{30} \\ & - (k_{54}\,x_{30}\,x_{33} - k_{55}\,x_{35}) - (k_{44}\,x_{17}\,x_{30} - k_{45}\,x_{19}) - (k_{54}\,x_{30}\,x_{64} - k_{55}\,x_{66}) \end{aligned}$$

$$\dot{x}_{31} = -(k_{29}\,x_{31}\,x_{15} - k_{30}\,x_{32}) + k_{48}\,x_{40} - k_{49}\,x_{31} - (k_{29}\,x_{31}\,x_{17} - k_{30}\,x_{63})$$

$$\dot{x}_{32} = k_{29}\,x_{31}\,x_{15} - k_{30}\,x_{32} - (k_{31}\,x_{32} - k_{32}\,x_{33}) - k_{10}\,x_{32}$$

$$\dot{x}_{33} = k_{31}\,x_{32} - k_{32}\,x_{33} - (k_{18}\,x_{22}\,x_{33} - k_{33}\,x_{34}) + k_{50}\,x_{15}\,x_{40} - k_{51}\,x_{33} - (k_{54}\,x_{30}\,x_{33} - k_{55}\,x_{35}) - k_{10}\,x_{33}$$

$$\dot{x}_{34} = k_{18}\,x_{22}\,x_{33} - k_{33}\,x_{34} - (k_{34}\,x_{24}\,x_{34} - k_{35}\,x_{35}) + k_{50}\,x_{15}\,x_{39} - k_{51}\,x_{34} - k_{10}\,x_{34} - (k_{7}\,x_{34}\,x_{12} - k_{8}\,x_{100})$$

$$\begin{aligned} \dot{x}_{35} = {} & k_{34}\,x_{24}\,x_{34} - k_{35}\,x_{35} - (k_{21}\,x_{26}\,x_{35} - k_{22}\,x_{36}) - (k_{23}\,x_{35}\,x_{28} - k_{24}\,x_{36}) - (k_{25}\,x_{35}\,x_{43} - k_{26}\,x_{37}) - (k_{27}\,x_{35}\,x_{26} - k_{28}\,x_{37}) \\ & + k_{40}\,x_{38}\,x_{15} - k_{41}\,x_{35} + k_{54}\,x_{30}\,x_{33} - k_{55}\,x_{35} - k_{10}\,x_{35} - (k_{7}\,x_{35}\,x_{12} - k_{8}\,x_{101}) - (k_{80}\,x_{59}\,x_{35} - k_{81}\,x_{92}) \end{aligned}$$

$$\dot{x}_{36} = k_{21}\,x_{26}\,x_{35} - k_{22}\,x_{36} + k_{23}\,x_{35}\,x_{28} - k_{24}\,x_{36} - k_{10}\,x_{36} - (k_{7}\,x_{36}\,x_{12} - k_{8}\,x_{102})$$

$$\dot{x}_{37} = k_{25}\,x_{35}\,x_{43} - k_{26}\,x_{37} + k_{27}\,x_{35}\,x_{26} - k_{28}\,x_{37} - k_{10}\,x_{37} - (k_{7}\,x_{37}\,x_{12} - k_{8}\,x_{103})$$

$$\dot{x}_{38} = -(k_{40}\,x_{38}\,x_{15} - k_{41}\,x_{35}) + k_{42}\,x_{40}\,x_{30} - k_{43}\,x_{38} + k_{52}\,x_{24}\,x_{39} - k_{53}\,x_{38} - (k_{40}\,x_{17}\,x_{38} - k_{41}\,x_{66})$$

$$\dot{x}_{39} = k_{18}\,x_{22}\,x_{40} - k_{33}\,x_{39} - (k_{50}\,x_{15}\,x_{39} - k_{51}\,x_{34}) - (k_{52}\,x_{24}\,x_{39} - k_{53}\,x_{38}) - (k_{50}\,x_{17}\,x_{39} - k_{51}\,x_{65})$$

$$\dot{x}_{40} = -(k_{42}\,x_{40}\,x_{30} - k_{43}\,x_{38}) - (k_{48}\,x_{40} - k_{49}\,x_{31}) - (k_{50}\,x_{15}\,x_{40} - k_{51}\,x_{33}) - (k_{18}\,x_{22}\,x_{40} - k_{33}\,x_{39}) - (k_{50}\,x_{17}\,x_{40} - k_{51}\,x_{64})$$

$$\dot{x}_{41} = -(k_{36}\,x_{28}\,x_{41} - k_{37}\,x_{42}) + k_{58}\,x_{46} - (k_{36}\,x_{69}\,x_{41} - k_{37}\,x_{70}) + k_{58}\,x_{73}$$

$$\dot{x}_{42} = k_{36}\,x_{28}\,x_{41} - k_{37}\,x_{42} + k_{38}\,x_{43}\,x_{45} - k_{39}\,x_{42}$$

$$\dot{x}_{43} = -(k_{25}\,x_{25}\,x_{43} - k_{26}\,x_{29}) - (k_{38}\,x_{43}\,x_{45} - k_{39}\,x_{42}) - (k_{25}\,x_{35}\,x_{43} - k_{26}\,x_{37})$$

$$\dot{x}_{44} = -(k_{56}\,x_{44}\,x_{45} - k_{57}\,x_{46}) + k_{58}\,x_{46} - (k_{56}\,x_{44}\,x_{72} - k_{57}\,x_{73}) + k_{58}\,x_{73}$$

$$\dot{x}_{45} = -(k_{38}\,x_{43}\,x_{45} - k_{39}\,x_{42}) - (k_{56}\,x_{44}\,x_{45} - k_{57}\,x_{46}) - (k_{59}\,x_{47}\,x_{45} - k_{69}\,x_{48}) + k_{61}\,x_{48} - (k_{59}\,x_{49}\,x_{45} - k_{69}\,x_{50}) + k_{62}\,x_{50}$$

$$\dot{x}_{46} = k_{56}\,x_{44}\,x_{45} - k_{57}\,x_{46} - k_{58}\,x_{46}$$

$$\dot{x}_{47} = -(k_{59}\,x_{47}\,x_{45} - k_{69}\,x_{48}) + k_{65}\,x_{54} - (k_{59}\,x_{47}\,x_{72} - k_{69}\,x_{74}) + k_{65}\,x_{79}$$

$$\dot{x}_{48} = k_{59}\,x_{47}\,x_{45} - k_{69}\,x_{48} - k_{61}\,x_{48}$$

$$\dot{x}_{49} = k_{61}\,x_{48} - (k_{59}\,x_{49}\,x_{45} - k_{69}\,x_{50}) + k_{65}\,x_{52} - (k_{66}\,x_{53}\,x_{49} - k_{67}\,x_{54})$$

$$\dot{x}_{50} = k_{59}\,x_{49}\,x_{45} - k_{69}\,x_{50} - k_{62}\,x_{50}$$

$$\dot{x}_{51} = k_{62}\,x_{50} - (k_{63}\,x_{51}\,x_{53} - k_{64}\,x_{52}) - (k_{68}\,x_{55}\,x_{51} - k_{60}\,x_{56}) + k_{70}\,x_{56} - (k_{68}\,x_{51}\,x_{57} - k_{60}\,x_{58}) + k_{71}\,x_{58}$$

$$\dot{x}_{52} = k_{63}\,x_{51}\,x_{53} - k_{64}\,x_{52} - k_{65}\,x_{52}$$

$$\begin{aligned}
\dot{x}_{53} = {} & -(k_{63}\,x_{51}\,x_{53} - k_{64}\,x_{52}) + k_{65}\,x_{52} - (k_{66}\,x_{53}\,x_{49} - k_{67}\,x_{54}) + k_{65}\,x_{54} \\
& - (k_{63}\,x_{77}\,x_{53} - k_{64}\,x_{78}) + k_{65}\,x_{78} - (k_{66}\,x_{53}\,x_{75} - k_{67}\,x_{79}) + k_{65}\,x_{79}
\end{aligned}$$

$$\dot{x}_{54} = k_{66}\,x_{53}\,x_{49} - k_{67}\,x_{54} - k_{65}\,x_{54}$$

$$\dot{x}_{55} = -(k_{68}\,x_{55}\,x_{51} - k_{60}\,x_{56}) + k_{74}\,x_{62} - (k_{68}\,x_{55}\,x_{77} - k_{60}\,x_{99}) + k_{74}\,x_{84}$$

$$\dot{x}_{56} = k_{68}\,x_{55}\,x_{51} - k_{60}\,x_{56} - k_{70}\,x_{56}$$

$$\dot{x}_{57} = k_{70}\,x_{56} - (k_{68}\,x_{51}\,x_{57} - k_{60}\,x_{58}) + k_{74}\,x_{61} - (k_{75}\,x_{60}\,x_{57} - k_{76}\,x_{62})$$

$$\dot{x}_{58} = k_{68}\,x_{51}\,x_{57} - k_{60}\,x_{58} - k_{71}\,x_{58}$$

$$\begin{aligned}
\dot{x}_{59} = {} & k_{71}\,x_{58} - (k_{72}\,x_{59}\,x_{60} - k_{73}\,x_{61}) - (k_{80}\,x_{59}\,x_{25} - k_{81}\,x_{90}) - (k_{80}\,x_{59}\,x_{35} - k_{81}\,x_{92}) \\
& - (k_{80}\,x_{59}\,x_{24} - k_{81}\,x_{96}) - (k_{82}\,x_{59}\,x_{94} - k_{83}\,x_{90}) - (k_{82}\,x_{59}\,x_{94} - k_{83}\,x_{92}) - (k_{82}\,x_{59}\,x_{98} - k_{83}\,x_{96})
\end{aligned}$$

$$\begin{aligned}
\dot{x}_{60} = {} & -(k_{72}\,x_{59}\,x_{60} - k_{73}\,x_{61}) + k_{74}\,x_{61} - (k_{75}\,x_{60}\,x_{57} - k_{76}\,x_{62}) + k_{74}\,x_{62} \\
& - (k_{72}\,x_{82}\,x_{60} - k_{73}\,x_{83}) + k_{74}\,x_{83} - (k_{75}\,x_{60}\,x_{80} - k_{76}\,x_{84}) + k_{74}\,x_{84}
\end{aligned}$$

$$\dot{x}_{61} = k_{72}\,x_{59}\,x_{60} - k_{73}\,x_{61} - k_{74}\,x_{61}$$

$$\dot{x}_{62} = k_{75}\,x_{60}\,x_{57} - k_{76}\,x_{62} - k_{74}\,x_{62}$$

$$\dot{x}_{63} = k_{29}\,x_{31}\,x_{17} - k_{30}\,x_{63} - (k_{31}\,x_{63} - k_{32}\,x_{64}) + k_{10}\,x_{32} - k_{77}\,x_{63}$$

$$\dot{x}_{64} = k_{31}\,x_{63} - k_{32}\,x_{64} - (k_{18}\,x_{22}\,x_{64} - k_{33}\,x_{65}) + k_{50}\,x_{17}\,x_{40} - k_{51}\,x_{64} - (k_{54}\,x_{30}\,x_{64} - k_{55}\,x_{66}) + k_{10}\,x_{33} - k_{77}\,x_{64}$$

$$\dot{x}_{65} = k_{18}\,x_{22}\,x_{64} - k_{33}\,x_{65} - (k_{34}\,x_{24}\,x_{65} - k_{35}\,x_{66}) + k_{50}\,x_{17}\,x_{39} - k_{51}\,x_{65} + k_{10}\,x_{34} + k_{9}\,x_{100} - k_{77}\,x_{65}$$

$$\begin{aligned}
\dot{x}_{66} = {} & k_{34}\,x_{24}\,x_{65} - k_{35}\,x_{66} - (k_{21}\,x_{26}\,x_{66} - k_{22}\,x_{67}) - (k_{23}\,x_{66}\,x_{69} - k_{24}\,x_{67}) - (k_{25}\,x_{71}\,x_{66} - k_{26}\,x_{68}) - (k_{27}\,x_{66}\,x_{26} - k_{28}\,x_{68}) \\
& + k_{40}\,x_{17}\,x_{38} - k_{41}\,x_{66} + k_{54}\,x_{30}\,x_{64} - k_{55}\,x_{66} + k_{10}\,x_{35} + k_{9}\,x_{101} - (k_{80}\,x_{82}\,x_{66} - k_{81}\,x_{93}) - k_{77}\,x_{66}
\end{aligned}$$

$$\dot{x}_{67} = k_{21}\,x_{26}\,x_{66} - k_{22}\,x_{67} + k_{23}\,x_{66}\,x_{69} - k_{24}\,x_{67} + k_{10}\,x_{36} + k_{9}\,x_{102} - k_{77}\,x_{67}$$

$$\dot{x}_{68} = k_{25}\,x_{71}\,x_{66} - k_{26}\,x_{68} + k_{27}\,x_{66}\,x_{26} - k_{28}\,x_{68} + k_{10}\,x_{37} + k_{9}\,x_{103} - k_{77}\,x_{68}$$

$$\dot{x}_{69} = -(k_{23}\,x_{69}\,x_{19} - k_{24}\,x_{20}) - (k_{23}\,x_{66}\,x_{69} - k_{24}\,x_{67}) - (k_{36}\,x_{69}\,x_{41} - k_{37}\,x_{70})$$

$$\dot{x}_{70} = k_{36}\,x_{69}\,x_{41} - k_{37}\,x_{70} + k_{38}\,x_{71}\,x_{72} - k_{39}\,x_{70}$$

$$\dot{x}_{71} = -(k_{25}\,x_{71}\,x_{19} - k_{26}\,x_{21}) - (k_{38}\,x_{71}\,x_{72} - k_{39}\,x_{70}) - (k_{25}\,x_{71}\,x_{66} - k_{26}\,x_{68})$$

$$\dot{x}_{72} = -(k_{38}\,x_{71}\,x_{72} - k_{39}\,x_{70}) - (k_{56}\,x_{44}\,x_{72} - k_{57}\,x_{73}) - (k_{59}\,x_{47}\,x_{72} - k_{69}\,x_{74}) + k_{61}\,x_{74} - (k_{59}\,x_{72}\,x_{75} - k_{69}\,x_{76}) + k_{62}\,x_{76}$$

$$\dot{x}_{73} = k_{56}\, x_{44}\, x_{72} - k_{57}\, x_{73} - k_{58}\, x_{73}$$

$$\dot{x}_{74} = k_{59}\, x_{47}\, x_{72} - k_{69}\, x_{74} - k_{61}\, x_{74}$$

$$\dot{x}_{75} = k_{61}\, x_{74} - (k_{59}\, x_{72}\, x_{75} - k_{69}\, x_{76}) + k_{65}\, x_{78} - (k_{66}\, x_{53}\, x_{75} - k_{67}\, x_{79})$$

$$\dot{x}_{76} = k_{59}\, x_{72}\, x_{75} - k_{69}\, x_{76} - k_{62}\, x_{76}$$

$$\dot{x}_{77} = k_{62}\, x_{76} - (k_{63}\, x_{77}\, x_{53} - k_{64}\, x_{78}) - (k_{68}\, x_{55}\, x_{77} - k_{60}\, x_{99}) + k_{70}\, x_{99} - (k_{68}\, x_{77}\, x_{80} - k_{60}\, x_{81}) + k_{71}\, x_{81}$$

$$\dot{x}_{78} = k_{63}\, x_{77}\, x_{53} - k_{64}\, x_{78} - k_{65}\, x_{78}$$

$$\dot{x}_{79} = k_{66}\, x_{53}\, x_{75} - k_{67}\, x_{79} - k_{65}\, x_{79}$$

$$\dot{x}_{80} = k_{70}\, x_{99} - (k_{68}\, x_{77}\, x_{80} - k_{60}\, x_{81}) + k_{74}\, x_{83} - (k_{75}\, x_{60}\, x_{80} - k_{76}\, x_{84})$$

$$\dot{x}_{81} = k_{68}\, x_{77}\, x_{80} - k_{60}\, x_{81} - k_{71}\, x_{81}$$

$$\begin{aligned}
\dot{x}_{82} = {} & k_{71}\, x_{81} - (k_{72}\, x_{82}\, x_{60} - k_{73}\, x_{83}) - (k_{80}\, x_{82}\, x_{19} - k_{81}\, x_{91}) - (k_{80}\, x_{82}\, x_{66} - k_{81}\, x_{93}) \\
& - (k_{80}\, x_{82}\, x_{24} - k_{81}\, x_{97}) - (k_{82}\, x_{82}\, x_{95} - k_{83}\, x_{91}) - (k_{82}\, x_{82}\, x_{95} - k_{83}\, x_{93}) - (k_{82}\, x_{82}\, x_{98} - k_{83}\, x_{97})
\end{aligned}$$

$$\dot{x}_{83} = k_{72}\, x_{82}\, x_{60} - k_{73}\, x_{83} - k_{74}\, x_{83}$$

$$\dot{x}_{84} = k_{75}\, x_{60}\, x_{80} - k_{76}\, x_{84} - k_{74}\, x_{84}$$

$$\dot{x}_{85} = k_{77}\, x_{6}$$

$$\dot{x}_{86} = k_{77}\, x_{8} + k_{77}\, x_{17} + k_{77}\, x_{18} + k_{77}\, x_{19} + k_{77}\, x_{20} + k_{77}\, x_{21} + k_{77}\, x_{63} + k_{77}\, x_{64} + k_{77}\, x_{65} + k_{77}\, x_{66} + k_{77}\, x_{67} + k_{77}\, x_{68}$$

$$\dot{x}_{87} = k_{7}\, x_{25}\, x_{12} - k_{8}\, x_{87} - k_{9}\, x_{87}$$

$$\dot{x}_{88} = k_{7}\, x_{27}\, x_{12} - k_{8}\, x_{88} - k_{9}\, x_{88}$$

$$\dot{x}_{89} = k_{7}\, x_{29}\, x_{12} - k_{8}\, x_{89} - k_{9}\, x_{89}$$

$$\dot{x}_{90} = k_{80}\, x_{59}\, x_{25} - k_{81}\, x_{90} + k_{82}\, x_{59}\, x_{94} - k_{83}\, x_{90}$$

$$\dot{x}_{91} = k_{80}\, x_{82}\, x_{19} - k_{81}\, x_{91} + k_{82}\, x_{82}\, x_{95} - k_{83}\, x_{91}$$

$$\dot{x}_{92} = k_{80}\, x_{59}\, x_{35} - k_{81}\, x_{92} + k_{82}\, x_{59}\, x_{94} - k_{83}\, x_{92}$$

$$\dot{x}_{93} = k_{80}\, x_{82}\, x_{66} - k_{81}\, x_{93} + k_{82}\, x_{82}\, x_{95} - k_{83}\, x_{93}$$

$$\dot{x}_{94} = -(k_{82}\, x_{59}\, x_{94} - k_{83}\, x_{90}) - (k_{82}\, x_{59}\, x_{94} - k_{83}\, x_{92})$$

$$\dot{x}_{95} = -(k_{82}\, x_{82}\, x_{95} - k_{83}\, x_{91}) - (k_{82}\, x_{82}\, x_{95} - k_{83}\, x_{93})$$

$$\dot{x}_{96} = k_{80}\, x_{59}\, x_{24} - k_{81}\, x_{96} + k_{82}\, x_{59}\, x_{98} - k_{83}\, x_{96}$$

$$\dot{x}_{97} = k_{80}\, x_{82}\, x_{24} - k_{81}\, x_{97} + k_{82}\, x_{82}\, x_{98} - k_{83}\, x_{97}$$

$$\dot{x}_{98} = -(k_{82}\, x_{59}\, x_{98} - k_{83}\, x_{96}) - (k_{82}\, x_{82}\, x_{98} - k_{83}\, x_{97})$$

$$\dot{x}_{99} = k_{68}\, x_{55}\, x_{77} - k_{60}\, x_{99} - k_{70}\, x_{99}$$

$$\dot{x}_{100} = k_{7}\, x_{34}\, x_{12} - k_{8}\, x_{100} - k_{9}\, x_{100}$$

$$\dot{x}_{101} = k_{7}\, x_{35}\, x_{12} - k_{8}\, x_{101} - k_{9}\, x_{101}$$

$$\dot{x}_{102} = k_{7}\, x_{36}\, x_{12} - k_{8}\, x_{102} - k_{9}\, x_{102}$$

$$\dot{x}_{103} = k_{7}\, x_{37}\, x_{12} - k_{8}\, x_{103} - k_{9}\, x_{103}$$
