## Supplementary material for "A Generative Model for Synthesizing Single-Cell Proteomic Datasets for Dynamic Modeling of Cell Signaling Pathways": LaTeX sources, bibliography, figures, and supplementary model dependencies: reference.bib

@IEEEtranBSTCTL{IEEEexample:BSTcontrol,
  CTLuse_article_number    = "yes",
  CTLuse_paper             = "yes",
  CTLuse_url               = "no",
  CTLuse_forced_etal       = "yes",
  CTLmax_names_forced_etal = "3",
  CTLnames_show_etal       = "1",
  CTLuse_alt_spacing       = "no",
  CTLdash_repeated_names   = "yes"
}

@article{Thornburg2022,
  author  = {Thornburg, Zane R. and Bianchi, David M. and Brier, Troy A. and Gilbert, Benjamin R. and Earnest, Tyler M. and Melo, Marcelo C. R. and Safronova, Nataliya and S{\'{a}}enz, James P. and Cook, Andr{\'{a}}s T. and Wise, Kim S. and Hutchison, Clyde A. and Smith, Hamilton O. and Glass, John I. and Luthey-Schulten, Zaida},
  title   = {Fundamental behaviors emerge from simulations of a living minimal cell},
  journal = {Cell},
  volume  = {185},
  number  = {2},
  pages   = {345--360.e28},
  year    = {2022},
  doi     = {10.1016/j.cell.2021.12.025}
}

@article{Thornburg2026,
  author  = {Thornburg, Zane R. and others},
  title   = {Bringing the genetically minimal cell to life on a computer in {4D}},
  journal = {Cell},
  volume  = {189},
  number  = {9},
  pages   = {2582--2597.e27},
  year    = {2026},
  doi     = {10.1016/j.cell.2026.02.009}
}

@article{Sun2026,
  author  = {Sun, Huangqingbo and Kahnert, Konstantin and Hansen, Jan N. and Leineweber, William and Li, Mingyang and Feng, Wanyue and Ballllosera, Frederic and Axelsson, Ulrika and Ouyang, Wei and Lundberg, Emma},
  title   = {Generative machine learning unlocks the first proteome-wide image of human cells},
  journal = {bioRxiv},
  year    = {2026},
  doi     = {10.64898/2026.03.31.715748}
}

@article{Dibaeinia2020,
  author  = {Dibaeinia, Payam and Sinha, Saurabh},
  title   = {{SERGIO}: A single-cell expression simulator guided by gene regulatory networks},
  journal = {Cell Systems},
  volume  = {11},
  number  = {3},
  pages   = {252--271.e11},
  year    = {2020},
  doi     = {10.1016/j.cels.2020.08.003}
}

@article{Cannoodt2021,
  author  = {Cannoodt, Robrecht and Saelens, Wouter and Deconinck, Louise and Saeys, Yvan},
  title   = {Spearheading future omics analyses using dyngen, a multi-modal simulator of single cells},
  journal = {Nature Communications},
  volume  = {12},
  number  = {1},
  pages   = {3942},
  year    = {2021},
  doi     = {10.1038/s41467-021-24152-2}
}

@article{Pratapa2020,
  author  = {Pratapa, Aditya and Jalihal, Amogh P. and Law, Jeffrey N. and Bharadwaj, Aditya and Murali, T. M.},
  title   = {Benchmarking algorithms for gene regulatory network inference from single-cell transcriptomic data},
  journal = {Nature Methods},
  volume  = {17},
  number  = {2},
  pages   = {147--154},
  year    = {2020},
  doi     = {10.1038/s41592-019-0690-6}
}

@article{hunter2015il6,
  author  = {Hunter, Christopher A. and Jones, Simon A.},
  title   = {{IL-6} as a keystone cytokine in health and disease},
  journal = {Nature Immunology},
  year    = {2015},
  volume  = {16},
  number  = {5},
  pages   = {448--457},
  doi     = {10.1038/ni.3153}
}

@article{cargnello2011mapk,
  author  = {Cargnello, Marie and Roux, Philippe P.},
  title   = {Activation and Function of the {MAPKs} and Their Substrates, the {MAPK}-Activated Protein Kinases},
  journal = {Microbiology and Molecular Biology Reviews},
  year    = {2011},
  volume  = {75},
  number  = {1},
  pages   = {50--83},
  doi     = {10.1128/MMBR.00031-10}
}

@article{luders2022odebase,
  author  = {L{\"u}ders, Christoph and Sturm, Thomas and Radulescu, Ovidiu},
  title   = {{ODEbase}: a repository of {ODE} systems for systems biology},
  journal = {Bioinformatics Advances},
  year    = {2022},
  volume  = {2},
  number  = {1},
  pages   = {vbac027},
  doi     = {10.1093/bioadv/vbac027}
}

@article{Ahmad2023,
  title = {A review of the current state of single-cell proteomics and future perspective},
  volume = {415},
  ISSN = {1618-2650},
  url = {http://dx.doi.org/10.1007/s00216-023-04759-8},
  DOI = {10.1007/s00216-023-04759-8},
  number = {28},
  journal = {Analytical and Bioanalytical Chemistry},
  publisher = {Springer Science and Business Media LLC},
  author = {Ahmad,  Rushdy and Budnik,  Bogdan},
  year = {2023},
  month = jun,
  pages = {6889--6899}
}

@article{Qian2024,
  title = {AI-empowered perturbation proteomics for complex biological systems},
  volume = {4},
  ISSN = {2666-979X},
  url = {http://dx.doi.org/10.1016/j.xgen.2024.100691},
  DOI = {10.1016/j.xgen.2024.100691},
  number = {11},
  journal = {Cell Genomics},
  publisher = {Elsevier BV},
  author = {Qian,  Liujia and Sun,  Rui and Aebersold,  Ruedi and B\"{u}hlmann,  Peter and Sander,  Chris and Guo,  Tiannan},
  year = {2024},
  month = nov,
  pages = {100691}
}

@article{BarJoseph2012,
  title = {Studying and modelling dynamic biological processes using time-series gene expression data},
  volume = {13},
  ISSN = {1471-0064},
  url = {http://dx.doi.org/10.1038/nrg3244},
  DOI = {10.1038/nrg3244},
  number = {8},
  journal = {Nature Reviews Genetics},
  publisher = {Springer Science and Business Media LLC},
  author = {Bar-Joseph,  Ziv and Gitter,  Anthony and Simon,  Itamar},
  year = {2012},
  month = jul,
  pages = {552--564}
}

@article{Ding2022,
  title = {Temporal modelling using single-cell transcriptomics},
  volume = {23},
  ISSN = {1471-0064},
  url = {http://dx.doi.org/10.1038/s41576-021-00444-7},
  DOI = {10.1038/s41576-021-00444-7},
  number = {6},
  journal = {Nature Reviews Genetics},
  publisher = {Springer Science and Business Media LLC},
  author = {Ding,  Jun and Sharon,  Nadav and Bar-Joseph,  Ziv},
  year = {2022},
  month = jan,
  pages = {355--368}
}

@article{Petrosius2023,
  title = {Recent advances in the field of single-cell proteomics},
  volume = {27},
  ISSN = {1936-5233},
  url = {http://dx.doi.org/10.1016/j.tranon.2022.101556},
  DOI = {10.1016/j.tranon.2022.101556},
  journal = {Translational Oncology},
  publisher = {Elsevier BV},
  author = {Petrosius,  Valdemaras and Schoof,  Erwin M.},
  year = {2023},
  month = jan,
  pages = {101556}
}

@article{Gabor2021,
  title = {Cell-to-cell and type-to-type heterogeneity of signaling networks: insights from the crowd},
  volume = {17},
  ISSN = {1744-4292},
  url = {http://dx.doi.org/10.15252/msb.202110402},
  DOI = {10.15252/msb.202110402},
  number = {10},
  journal = {Molecular Systems Biology},
  publisher = {Springer Science and Business Media LLC},
  author = {Gabor, Attila and Tognetti, Marco and Driessen, Alice and others},
  year = {2021},
  month = oct 
}

@article{Singh2006,
  title = {Modeling regulatory mechanisms in IL-6 signal transduction in hepatocytes},
  volume = {95},
  ISSN = {1097-0290},
  url = {http://dx.doi.org/10.1002/bit.21026},
  DOI = {10.1002/bit.21026},
  number = {5},
  journal = {Biotechnology and Bioengineering},
  publisher = {Wiley},
  author = {Singh,  Abhay and Jayaraman,  Arul and Hahn,  Juergen},
  year = {2006},
  month = jun,
  pages = {850--862}
}

@article{Ung2008,
  title = {Simulation of the regulation of EGFR endocytosis and EGFR-ERK signaling by endophilin-mediated RhoA-EGFR crosstalk},
  volume = {582},
  ISSN = {1873-3468},
  url = {http://dx.doi.org/10.1016/j.febslet.2008.05.026},
  DOI = {10.1016/j.febslet.2008.05.026},
  number = {15},
  journal = {FEBS Letters},
  publisher = {Wiley},
  author = {Ung,  Choong Yong and Li,  Hu and Ma,  Xiao Hua and Jia,  Jia and Li,  Bao Wen and Low,  Boon Chuan and Chen,  Yu Zong},
  year = {2008},
  month = may,
  pages = {2283--2290}
}

@article{Smith2013,
  title = {Computational modelling of the regulation of Insulin signalling by oxidative stress},
  volume = {7},
  ISSN = {1752-0509},
  url = {http://dx.doi.org/10.1186/1752-0509-7-41},
  DOI = {10.1186/1752-0509-7-41},
  number = {1},
  journal = {BMC Systems Biology},
  publisher = {Springer Science and Business Media LLC},
  author = {Smith,  Graham R and Shanley,  Daryl P},
  year = {2013},
  pages = {41}
}

@article{Hornberg2005,
  title = {Control of MAPK signalling: from complexity to what really matters},
  volume = {24},
  ISSN = {1476-5594},
  url = {http://dx.doi.org/10.1038/sj.onc.1208817},
  DOI = {10.1038/sj.onc.1208817},
  number = {36},
  journal = {Oncogene},
  publisher = {Springer Science and Business Media LLC},
  author = {Hornberg,  Jorrit J and Binder,  Bernd and Bruggeman,  Frank J and Schoeberl,  Birgit and Heinrich,  Reinhart and Westerhoff,  Hans V},
  year = {2005},
  month = jun,
  pages = {5533--5542}
}

@misc{Berger2014,
  title = {Kolmogorov--Smirnov Test: Overview},
  ISBN = {9781118445112},
  url = {http://dx.doi.org/10.1002/9781118445112.stat06558},
  DOI = {10.1002/9781118445112.stat06558},
  journal = {Wiley StatsRef: Statistics Reference Online},
  publisher = {Wiley},
  author = {Berger,  Vance W. and Zhou,  YanYan},
  year = {2014},
  month = sep
}

@article{Santambrogio2017,
  title = {{Euclidean,  metric,  and Wasserstein} gradient flows: an overview},
  volume = {7},
  ISSN = {1664-3615},
  url = {http://dx.doi.org/10.1007/s13373-017-0101-1},
  DOI = {10.1007/s13373-017-0101-1},
  number = {1},
  journal = {Bulletin of Mathematical Sciences},
  publisher = {World Scientific Pub Co Pte Ltd},
  author = {Santambrogio,  Filippo},
  year = {2017},
  month = mar,
  pages = {87--154}
}

@article{Groeneveld1984,
  title = {Measuring Skewness and Kurtosis},
  volume = {33},
  ISSN = {0039-0526},
  url = {http://dx.doi.org/10.2307/2987742},
  DOI = {10.2307/2987742},
  number = {4},
  journal = {The Statistician},
  publisher = {JSTOR},
  author = {Groeneveld,  Richard A. and Meeden,  Glen},
  year = {1984},
  month = dec,
  pages = {391}
}

@article{Rahmatbakhsh2021,
  title = {Bioinformatic Analysis of Temporal and Spatial Proteome Alternations During Infections},
  volume = {12},
  ISSN = {1664-8021},
  url = {http://dx.doi.org/10.3389/fgene.2021.667936},
  DOI = {10.3389/fgene.2021.667936},
  journal = {Frontiers in Genetics},
  publisher = {Frontiers Media SA},
  author = {Rahmatbakhsh,  Matineh and Gagarinova,  Alla and Babu,  Mohan},
  year = {2021},
  month = jul 
}

@article{Kholodenko2006,
  title = {Cell-signalling dynamics in time and space},
  volume = {7},
  ISSN = {1471-0080},
  url = {http://dx.doi.org/10.1038/nrm1838},
  DOI = {10.1038/nrm1838},
  number = {3},
  journal = {Nature Reviews Molecular Cell Biology},
  publisher = {Springer Science and Business Media LLC},
  author = {Kholodenko,  Boris N.},
  year = {2006},
  month = feb,
  pages = {165--176}
}

@article{Procopio2023,
  title = {Combined mechanistic modeling and machine-learning approaches in systems biology -- A systematic literature review},
  volume = {240},
  ISSN = {0169-2607},
  url = {http://dx.doi.org/10.1016/j.cmpb.2023.107681},
  DOI = {10.1016/j.cmpb.2023.107681},
  journal = {Computer Methods and Programs in Biomedicine},
  publisher = {Elsevier BV},
  author = {Procopio,  Anna and Cesarelli,  Giuseppe and Donisi,  Leandro and Merola,  Alessio and Amato,  Francesco and Cosentino,  Carlo},
  year = {2023},
  month = oct,
  pages = {107681}
}
