## Supplementary material for "A Generative Model for Synthesizing Single-Cell Proteomic Datasets for Dynamic Modeling of Cell Signaling Pathways": LaTeX sources, bibliography, figures, and supplementary model dependencies: supplement.tex

\documentclass[10pt]{article}
\usepackage[letterpaper,margin=1in]{geometry}
\usepackage{amsmath,amsfonts}
\usepackage{array}
\usepackage{graphicx}
\usepackage{multirow}
\usepackage{booktabs}
\usepackage{url}
\usepackage[hidelinks]{hyperref}
\usepackage{xcolor}
\usepackage{pdfpages}


\renewcommand{\thetable}{S\arabic{table}}
\renewcommand{\thefigure}{S\arabic{figure}}

\title{Supplementary Material\\[4pt]
\large A Generative Model for Synthesizing Single-Cell Proteomic
Datasets for Dynamic Modeling of Cell Signaling Pathways}
\author{}
\date{}

\begin{document}
\maketitle

\noindent
This document collects all supplementary material accompanying the main
manuscript. It is organized in two parts. \textbf{Part~I} provides the complete,
uncondensed result tables: in the main text, the per-shuffle results have been
summarized as min--max ranges across the three data shuffles (\textit{a},
\textit{b}, \textit{c}) and, for the predictive models, restricted to the SMAPE
metric; the full per-shuffle values, target markers, and RMSE are reported here.
Table~S1 lists the model rate-equation summary; Table~S2 corresponds to
Table~II of the main text; Table~S3 to Table~III; Table~S4 to Table~IV;
Table~S5 to Table~V; and Table~S6 to Table~VI. \textbf{Part~II} provides the
complete ordinary differential equation (ODE) systems and default parameter
values for the four signaling models, together with their state-variable
listings.

\vspace{1em}

\part*{Part I\quad Supplementary Tables}
\addcontentsline{toc}{part}{Part I: Supplementary Tables}


\begin{table}[!ht]
\centering
\footnotesize
\caption{Model rate equations. The four ODE models were drawn from
ODEbase (L{\"u}ders, Sturm, and Radulescu, 2022; doi:10.1093/bioadv/vbac027) and their complete symbolic rate equations are implemented as
commented Python modules in the software repository
(\url{https://github.com/cristiano-campos/scProteomics-GenerativeModel_app}).
The models, with their number of states and parameters, are summarized below;
their fully expanded ODE systems and default parameter values are given in
Part~II of this document.}
\label{tab:supp_rate_equations}
\begin{tabular}{clccl}
\hline
\textbf{No.} & \textbf{Model} & \textbf{States} & \textbf{Parameters} & \textbf{Reference} \\
\hline
1 & IL-6 Signaling     & 68  & 124 & Singh \textit{et al.} (2006) \\
2 & EGFR Signaling     & 194 & 351 & Ung \textit{et al.} (2008) \\
3 & Smith Insulin/FoxO & 133 & 412 & Smith \& Shanley (2013) \\
4 & MAPK Signaling     & 103 & 91  & Hornberg \textit{et al.} (2005) \\
\hline
\end{tabular}

\vspace{4pt}

\end{table}


\begin{table}[!ht]
\centering
\footnotesize
\caption{Full global statistical comparison between the artificial datasets and
DREAM at time $t=0$, reported per data shuffle (\textit{a}, \textit{b},
\textit{c}). Condensed as ranges in Table~II of the main text.}
\label{tab:supp_global_statistics}
\begin{tabular}{lccccccccccc}
\hline
Dataset & Shuffle & Mean & STD & CV & Min & Max & Skew & Kurt & KS & Was\\
\hline
& a & 2.7 & 1.5 & 0.5 & -0.6 & 14.0 & 1.7 & 6.7 & 0.1 & 0.2 \\
$IL6_{ERK}$  & b & 2.7 & 1.6 & 0.6 & -0.6 & 14.0 & 1.9 & 5.6 & 0.1 & 0.2 \\
& c & 2.5 & 1.3 & 0.5 & -0.6 & 14.0 & 2.0 & 9.3 & 0.1 & 0.3 \\ \hline
 & a & 2.9 & 1.7 & 0.6 & -0.6 & 14.0 & 1.6 & 3.9 & 0.1 & 0.3 \\
$IL6$ & b & 2.6 & 1.5 & 0.6 & -0.6 & 14.0 & 2.0 & 6.6 & 0.1 & 0.2 \\
& c & 2.5 & 1.2 & 0.5 & -0.6 & 14.0 & 1.9 & 11.5 & 0.1 & 0.3 \\ \hline
 & a & 2.6 & 1.4 & 0.5 & -0.6 & 14.0 & 2.8 & 12.8 & 0.1 & 0.4 \\
$MAPK$ & b & 2.6 & 1.2 & 0.5 & -0.6 & 14.0 & 2.6 & 15.9 & 0.1 & 0.4 \\
& c & 2.7 & 1.4 & 0.5 & -0.6 & 14.0 & 2.4 & 9.5 & 0.1 & 0.3 \\ \hline
 & a & 2.9 & 1.8 & 0.6 & -0.6 & 14.0 & 2.5 & 7.5 & 0.2 & 0.4 \\
$EGFR$ & b & 2.6 & 1.5 & 0.6 & -0.6 & 14.0 & 3.7 & 16.7 & 0.2 & 0.5 \\
& c & 2.4 & 0.9 & 0.4 & -0.6 & 14.0 & 3.9 & 40.1 & 0.2 & 0.6 \\ \hline
 & a & 2.6 & 1.1 & 0.4 & -0.6 & 14.0 & 3.6 & 32.8 & 0.1 & 0.4 \\
$Insulin$ & b & 2.6 & 1.1 & 0.4 & -0.6 & 14.0 & 3.5 & 31.9 & 0.1 & 0.4 \\
& c & 2.7 & 1.3 & 0.5 & -0.6 & 14.0 & 3.2 & 18.5 & 0.1 & 0.4 \\
\hline
DREAM & & 2.6 & 1.6 & 0.6 & -1.1 & 14.3 & 1.6 & 6.2 & -- & -- \\
\hline
\end{tabular}
\end{table}


\begin{table}[!ht]
\centering
\footnotesize
\renewcommand{\arraystretch}{1.15}
\caption{Full Ridge regression prediction performance (RMSE and SMAPE),
showing the target markers across the three data shuffles (\textit{a},
\textit{b}, \textit{c}) for each signaling-pathway dataset. Condensed to SMAPE
ranges in Table~III of the main text.}
\label{tab:supp_ridge}
\begin{tabular}{lcccc}
\hline
\textbf{Dataset} & \textbf{Shuffle} & \textbf{Target} & \textbf{RMSE} & \textbf{SMAPE (\%)} \\
\hline
& a         & species\_163 & 0.79 & 21 \\
$EGFR$ & b  & species\_13 & 0.80 & 21       \\
& c & species\_36 & 0.81 & 16 \\
\hline
& a         & SHP2 & 0.80 & 22 \\
$IL6$ & b  & (IL6-gp80-gp130-JAK)2 & 0.80 & 27   \\
& c & ERK  & 0.82  & 21 \\
\hline
& a         & extracellular ROS & 0.99 & 24\\
$Insulin$ & b  & IRS1\_TyrP\_PI3K & 0.99 & 24      \\
& c & cytoplasm SOD2 & 0.98 & 23  \\
\hline
& a         & ERKi\_PP & 0.83 & 15  \\
$MAPK$ & b  & \_EGF\_EGFR\_2\_GAP\_Grb2\_Prot & 0.82 & 21    \\
& c & \_EGF\_EGFRi\_2\_GAP\_Grb2\_Sos & 0.82 & 21   \\
\hline
& a         & ERK & 0.67 & 22\\
$DREAM$ & b  & S6K & 0.57 & 25     \\
& c & STAT3 & 0.88 & 38      \\
\hline
\end{tabular}
\end{table}


\begin{table}[!ht]
\centering
\footnotesize
\setlength{\tabcolsep}{5pt}
\renewcommand{\arraystretch}{1.15}
\caption{Full prediction performance (RMSE and SMAPE, \%) of Random Forest
Model~1 (time-agnostic) across the three evaluation sets (Test, Extra Cell, and
Extra Treatment) for the three data shuffles (\textit{a}, \textit{b},
\textit{c}). Condensed to SMAPE ranges in Table~IV of the main text.}
\label{tab:supp_rf1}
\begin{tabular}{llcccccc}
\hline
\textbf{Dataset} & \textbf{Shuffle}
& \multicolumn{2}{c}{\textbf{Test}}
& \multicolumn{2}{c}{\textbf{Extra Cell}}
& \multicolumn{2}{c}{\textbf{Extra Treatment}} \\
\cline{3-8}
&
& \textbf{RMSE} & \textbf{SMAPE}
& \textbf{RMSE} & \textbf{SMAPE}
& \textbf{RMSE} & \textbf{SMAPE} \\
\hline
\multirow{3}{*}{$EGFR$}
& a & 0.73 & 17.20 & 0.80 & 20.66 & 0.80 & 21.07 \\
& b & 0.74 & 17.13 & 0.80 & 20.58 & 0.80 & 21.15 \\
& c & 0.72 & 12.24 & 0.81 & 16.20 & 0.82 & 17.72 \\
\hline
\multirow{3}{*}{$IL6$}
& a & 0.74 & 18.31 & 0.80 & 22.01 & 0.79 & 21.41 \\
& b & 0.74 & 22.12 & 0.81 & 27.48 & 0.80 & 26.61 \\
& c & 0.72 & 14.43 & 0.85 & 19.42 & 0.80 & 17.67 \\
\hline
\multirow{3}{*}{$Insulin$}
& a & 0.88 & 19.43 & 0.99 & 24.20 & 0.99 & 24.38 \\
& b & 0.89 & 19.47 & 0.97 & 24.36 & 0.98 & 24.07 \\
& c & 0.89 & 19.39 & 1.00 & 23.13 & 0.99 & 23.32 \\
\hline
\multirow{3}{*}{$MAPK$}
& a & 0.73 & 11.47 & 0.80 & 13.96 & 0.83 & 13.79 \\
& b & 0.76 & 16.99 & 0.83 & 21.09 & 0.82 & 20.37 \\
& c & 0.75 & 16.94 & 0.82 & 20.68 & 0.82 & 21.10 \\
\hline
\multirow{3}{*}{$DREAM$}
& a & 0.56 & 19.18 & 0.70 & 23.82 & 0.99 & 30.55 \\
& b & 0.54 & 28.10 & 0.60 & 26.98 & 0.62 & 29.16 \\
& c & 0.72 & 32.18 & 1.10 & 46.68 & 1.20 & 52.24 \\
\hline
\end{tabular}
\end{table}


\begin{table}[!ht]
\centering
\footnotesize
\caption{Full feature importance values associated with the encoded treatment
and cell line metadata variables across the DREAM and synthetic datasets, per
data shuffle (\textit{a}, \textit{b}, \textit{c}). Condensed to ranges in
Table~V of the main text.}
\label{tab:supp_feature_importance}
\begin{tabular}{llccccc}
\hline
\textbf{Shuffle} & \textbf{Metric} & \textbf{$EGFR$} & \textbf{$IL6$} & \textbf{$Insulin$} & \textbf{$MAPK$} & \textbf{$DREAM$} \\
\hline
a & Treatment & 0.011 & 0.035 & 0.012 & 0.038 & 0.032 \\
a & Cell Line & 0.022 & 0.054 & 0.022 & 0.027 & 0.040 \\
\hline
b & Treatment & 0.011 & 0.010 & 0.012 & 0.010 & 0.004 \\
b & Cell Line & 0.022 & 0.020 & 0.022 & 0.022 & 0.015 \\
\hline
c & Treatment & 0.013 & 0.009 & 0.012 & 0.009 & 0.016 \\
c & Cell Line & 0.035 & 0.020 & 0.022 & 0.022 & 0.191 \\
\hline
\end{tabular}
\end{table}


\begin{table}[!ht]
\centering
\footnotesize
\renewcommand{\arraystretch}{1.15}
\caption{Full prediction performance (RMSE and SMAPE, \%) of Random Forest
Model~2 across the six forecast time points (7, 9, 13, 17, 40, 60) for the
three data shuffles (\textit{a}, \textit{b}, \textit{c}) per signaling-pathway
dataset. Condensed to SMAPE ranges in Table~VI of the main text.}
\label{tab:supp_time_results}
\resizebox{\textwidth}{!}{
\begin{tabular}{llcccccccccccc}
\hline
\multirow{2}{*}{\textbf{Dataset}} &
\multirow{2}{*}{\textbf{Shuffle}} &
\multicolumn{2}{c}{\textbf{7}} &
\multicolumn{2}{c}{\textbf{9}} &
\multicolumn{2}{c}{\textbf{13}} &
\multicolumn{2}{c}{\textbf{17}} &
\multicolumn{2}{c}{\textbf{40}} &
\multicolumn{2}{c}{\textbf{60}} \\
\cline{3-14}
& &
\textbf{RMSE} & \textbf{SMAPE} &
\textbf{RMSE} & \textbf{SMAPE} &
\textbf{RMSE} & \textbf{SMAPE} &
\textbf{RMSE} & \textbf{SMAPE} &
\textbf{RMSE} & \textbf{SMAPE} &
\textbf{RMSE} & \textbf{SMAPE} \\
\hline
& a & 0.07 & 2.92 & 0.07 & 2.88 & 0.07 & 2.86 & 0.07 & 2.67 & 0.06 & 2.54 & 0.06 & 2.33 \\
$EGFR$ & b & 0.08 & 3.03 & 0.08 & 3.22 & 0.08 & 3.09 & 0.07 & 2.98 & 0.08 & 3.19 & 0.07 & 2.85 \\
 & c & 0.14 & 3.50 & 0.13 & 3.42 & 0.13 & 3.35 & 0.13 & 3.38 & 0.13 & 3.16 & 0.12 & 3.15 \\
\hline
& a & 0.09 & 2.84 & 0.09 & 2.80 & 0.09 & 2.97 & 0.09 & 2.93 & 0.10 & 3.30 & 0.10 & 3.29 \\
$IL6$ & b & 0.08 & 3.85 & 0.07 & 3.59 & 0.07 & 3.63 & 0.07 & 3.66 & 0.06 & 2.92 & 0.05 & 2.62 \\
 & c & 0.07 & 3.60 & 0.08 & 4.31 & 0.09 & 5.02 & 0.11 & 5.79 & 0.11 & 6.02 & 0.10 & 5.49 \\
\hline
& a & 0.11 & 3.80 & 0.11 & 3.86 & 0.11 & 3.81 & 0.11 & 3.86 & 0.11 & 3.80 & 0.11 & 4.02 \\
$Insulin$ & b & 0.13 & 4.63 & 0.12 & 4.47 & 0.13 & 4.70 & 0.13 & 4.51 & 0.13 & 4.64 & 0.12 & 4.33 \\
 & c & 0.12 & 4.26 & 0.12 & 4.17 & 0.13 & 4.38 & 0.14 & 4.91 & 0.11 & 3.85 & 0.07 & 2.13 \\
\hline
& a & 0.16 & 3.89 & 0.17 & 3.93 & 0.17 & 3.94 & 0.17 & 3.90 & 0.17 & 3.89 & 0.16 & 3.77 \\
$MAPK$ & b & 0.08 & 3.02 & 0.08 & 2.91 & 0.09 & 3.08 & 0.09 & 3.35 & 0.11 & 4.20 & 0.12 & 5.08 \\
 & c & 0.07 & 2.55 & 0.08 & 2.90 & 0.10 & 3.79 & 0.11 & 4.38 & 0.13 & 5.67 & 0.14 & 5.86 \\
\hline
& a & 0.16 & 3.89 & 0.38 & 5.86 & 0.69 & 17.80 & 0.60 & 15.68 & 0.65 & 15.42 & 0.68 & 17.03 \\
$DREAM$ & b & 0.12 & 4.26 & 0.17 & 5.42 & 0.38 & 11.70 & 0.44 & 16.23 & 0.27 & 8.52 & 0.34 & 11.72 \\
 & c & 0.27 & 10.45 & 0.45 & 13.22 & 0.66 & 20.02 & 0.73 & 19.53 & 0.50 & 17.03 & 0.62 & 21.52 \\
\hline
\end{tabular}}
\end{table}

\clearpage


\part*{Part II\quad Complete ODE Systems and Parameter Values for the Four Signaling Models}
\addcontentsline{toc}{part}{Part II: Complete ODE Systems and Parameter Values}

\noindent
This part fully specifies the four ordinary differential equation (ODE)
signaling models used in the main text (Table~I). For each model we report its
source reference, its state variables, the complete set of default kinetic
parameters, and the full system of ODEs. To guarantee exact correspondence with
the simulations, all state names, parameter values, and right-hand-side
equations were extracted programmatically from the reference implementation that
accompanies the paper (the \texttt{src/model*.py} modules of the repository),
rather than transcribed by hand. In every model the state vector is written
$x = (x_1, \ldots, x_n)$, kinetic parameters are written $k_j$, and the
equations use mass-action and Hill-type kinetics exactly as implemented.
Compartment-volume parameters appear explicitly in the equations as implemented
(e.g., a trailing division by an extracellular-volume parameter).

\bigskip
\noindent\textit{Note on table numbering:} within the model specifications
below, the per-model state-variable and parameter tables retain their original
labels (Table~S1, Table~S2, \ldots) as generated for the standalone model
document; the page numbering also follows that standalone document. These are internal to Part~II and are distinct from the result tables
S1--S6 of Part~I.


\includepdf[pages=-,pagecommand={\thispagestyle{empty}},scale=0.92]{Supplementary_Models.pdf}

\end{document}
