## Supplementary figures and images for "A Generative Model for Synthesizing Single-Cell Proteomic Datasets for Dynamic Modeling of Cell Signaling Pathways"

### Distribuition.png

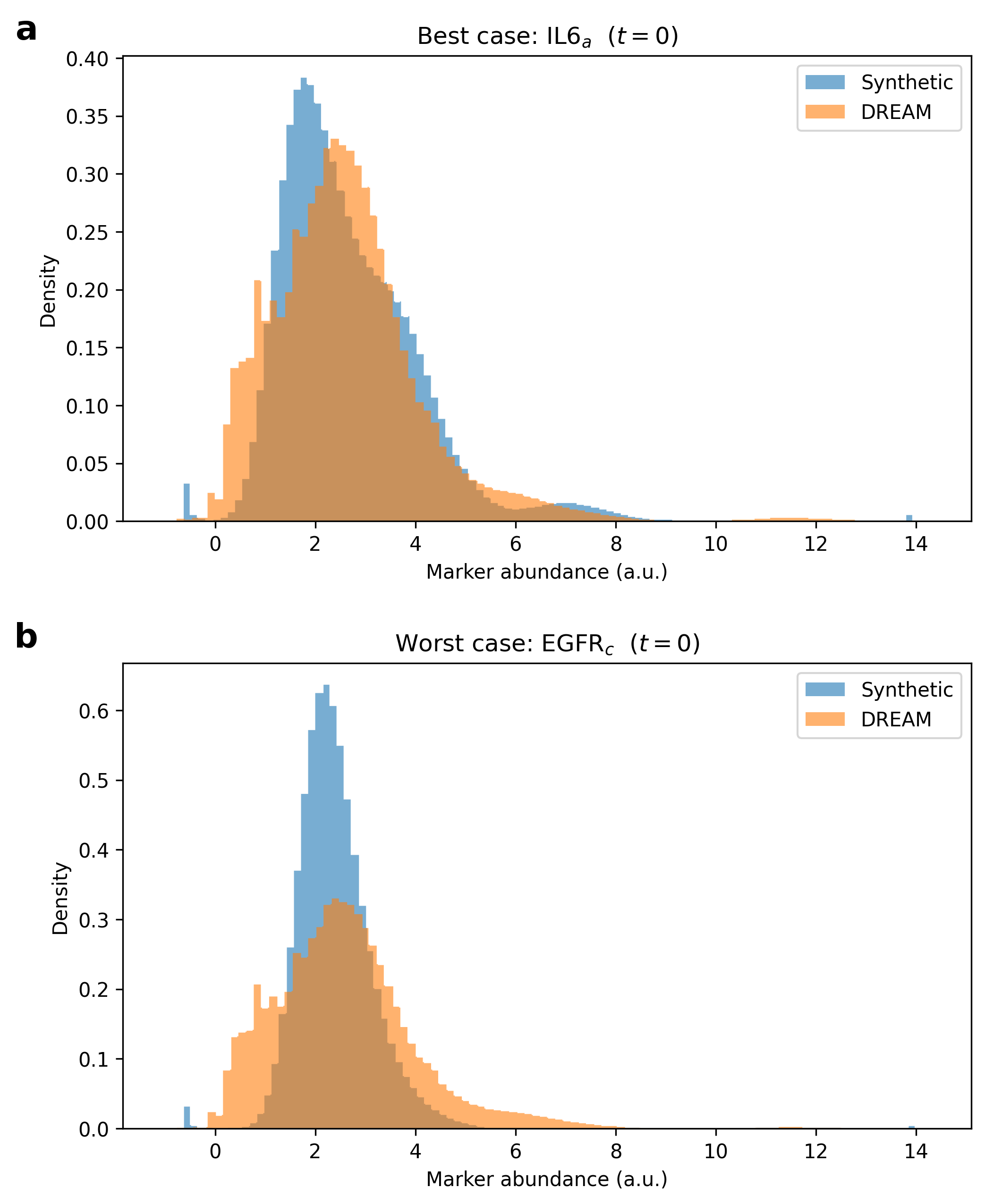

### Overview.png

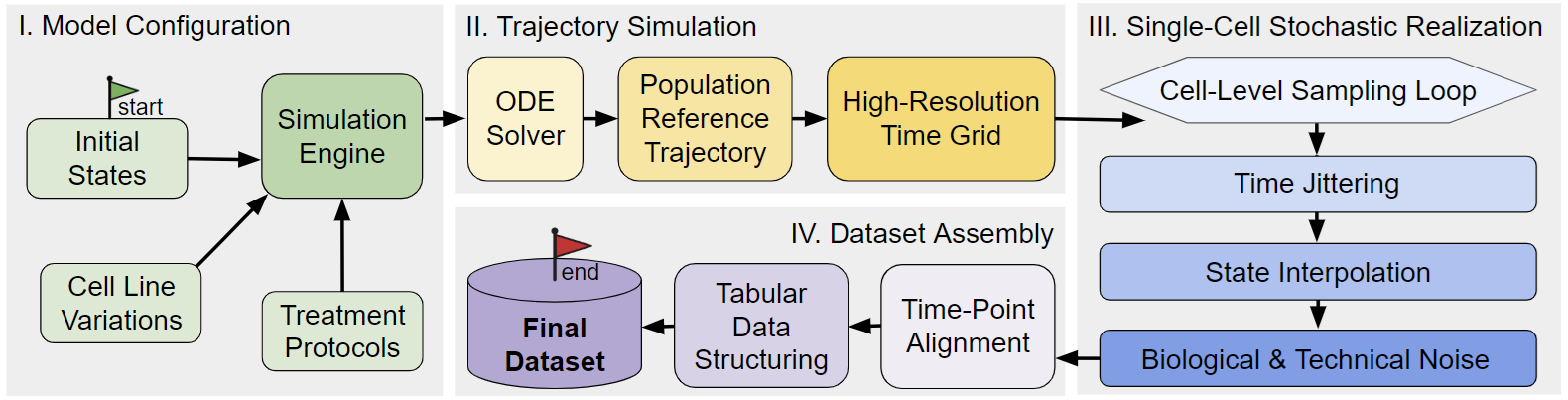
